# Physicochemical correlates of ionic inhibition for *Acidithiobacillus ferrooxidans* grown on ferrous iron

**DOI:** 10.64898/2026.12.10.772762

**Authors:** Daniel A. Dailey, Wei Wang, Scott Banta

**Author notes:** These authors contributed equally to this work (Daniel A. Dailey, Wei Wang).

## Abstract

Acidophilic extremophiles inhabit natural environments with high concentrations of some dissolved metals. The breadth and physiological basis of this ionic tolerance are not completely understood. Consequently, biotechnologies that use these microorganisms cannot yet be designed for environments that contain high concentrations of other dissolved metals. We examined the apparent tolerance of *Acidithiobacillus ferrooxidans* ATCC 23270 to 51 inorganic salts when Fe^2+^ was used as an energy substrate under aerobic conditions at pH 1.8. Of these tests, half-maximal inhibitory concentrations were estimated within the tested range for 38 salt and pH conditions. Among cations, lower inhibitory concentrations were associated with a higher covalent index and a more positive reduction potential and, after omission of Ag^+^, with a lower first hydrolysis constant and a less soluble metal sulfide, consistent with binding of soft cations to sulfur-donor ligands and of charge-dense cations to oxygen-donor ligands. These findings raise the possibility that adaptations enabling Fe^2+^-based respiration under acidic conditions could also protect against uncommon or foreign ions while creating vulnerabilities to others. Resolving how and why extracellular chemistry, metal transport, and respiratory proteins influence these vulnerabilities could help predict tolerance and potentially expand the use of acidophiles for processing industrial streams.

**Importance:** The extraction of metals (from the crust of the Earth) has been and will continue to be a pillar of society. Some are interested in using microorganisms that oxidize inorganic substrates such as Fe^2+^ at low pH to dissolve (critical) minerals beyond copper and gold from metal-bearing resources. In these applications, it is useful and often necessary for the microorganism(s) to tolerate the (ideally high) concentrations of metal(s) they are intended to facilitate the dissolution of. This study reinforced that some metals and other ions can inhibit the apparent Fe^2+^ metabolism of the type strain *A. ferrooxidans* ATCC 23270. Notably, this broad and standardized assessment addressed a knowledge gap, revealing that ionic inhibition was selective and, among cations, was associated with ion properties that reflect affinity for sulfur- and oxygen-donor ligands. Through this work, the theoretical design space for biotechnologies involving *A. ferrooxidans* and metals became more resolved.

## Main text

The chemolithoautotroph *Acidithiobacillus ferrooxidans* can gain energy by the oxidation of ferrous iron (Fe^2+^) under high concentrations of soluble (heavy) metals and acid within mineral-rich habitats consisting of, or derived from, pyritic rocks.^1^ We observed that it tolerated saturating concentrations of some cations^2^ that generally occur at trace concentrations in sulfide deposits.^3,4^ We hypothesized that this reflected an ability to tolerate ions which are foreign to its natural environments.^5^ This hypothesis bears on biotechnologies that would use acidophiles to dissolve and/or recover metals from resources beyond sulfide minerals.^6^ Here, we studied ion tolerance and its correlation with some physicochemical properties of ions for *A. ferrooxidans* ATCC 23270.

To measure the impact of ions on the rate of metabolic activity of *A. ferrooxidans*, we analyzed a subset of time-course profiles of apparent Fe^2+^ oxidation^7^ from an existing dataset (Text S1).^8^ The selected experiments added 51 inorganic salts at several concentrations (Tables S1–S3; Figure S1)^8^ to AFM1 cultures (72 mM Fe^2+^, pH 1.8)^9^ in microplates as described elsewhere (*n* = 2–4).^10^ Apparent Fe^2+^ oxidation was inferred from the generation of ferric iron indicated by the absorbance at 380 nm (*A*_380_).^10,11^ Condition-matched abiotic controls enabled isolation of biooxidation. Because some salts appeared to have measurable *A*_380_ themselves (Figure S2), abiotic-absorbance correction also removed their own absorbance. Consequently, higher initial *A*_380_ meant certain values exceeded the range in which the plate reader responded linearly and were therefore excluded (Text S2; Tables S4–S5). The maximum rate of biooxidation (*r*_max_) was calculated as the highest least-squares slope across three consecutive measurements for each microplate replicate.^12^ This model-free rate accommodated the non-monotonic biooxidation profiles observed in some tests (Figure S3).

To compare equivalent reductions in the metabolic activity across these salts,^13,14^ each *r*_max_ was expressed as a percentage of the untreated control within the same microplate (Figures S4–S11).^15^ The normalized responses of salts were described by a four-parameter log-logistic model^16,17^ fitted by bounded nonlinear least squares to estimate the concentrations producing a specified percentage reduction from the untreated absolute response (IC_*X*_ ; Text S3; Tables S6–S8). We expressed each IC_*X*_ as the molar concentration of the added cation or anion under comparison (Figure 1; Text S4; Figures S12–S13) and analyzed these estimates on a log_10_ scale because they spanned several orders of magnitude.^18^ IC_*X*_ values and confidence intervals were not determinable for every eligible cation or anion. For contextualization, we overlaid the presented IC_50_ atop numerical half-maximal inhibitory concentrations derived from the inhibition of growth or energy-substrate oxidation for other microorganisms.^19–25^

**Figure 1.**
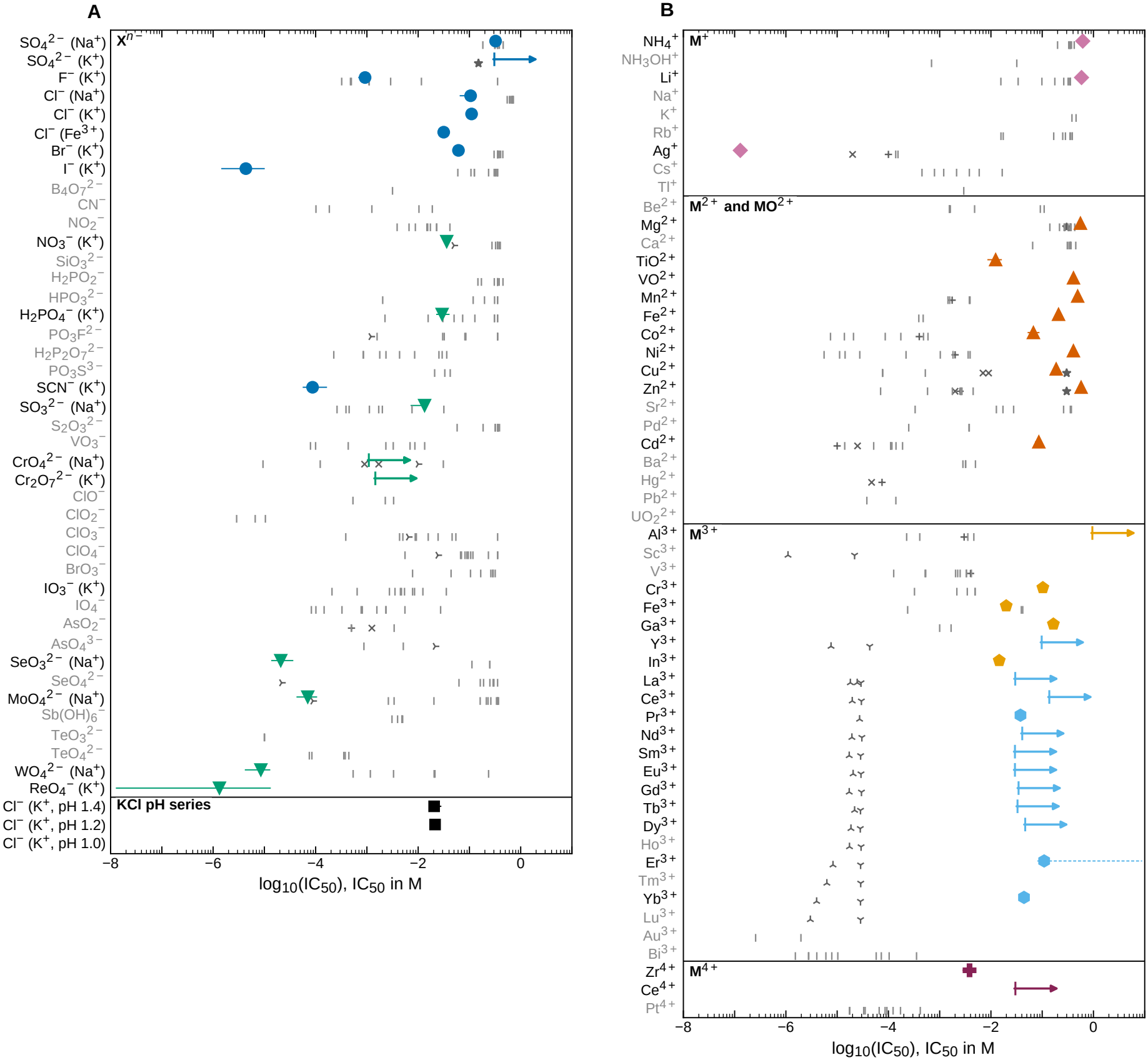
Absolute IC_50_ of inorganic ions for apparent Fe^2+^ biooxidation by *Acidithiobacillus ferrooxidans* ATCC 23270, with published half-maximal concentrations for other microorganisms. (A) Anions, labeled with the counterion of the added salt (and the initial pH for the KCl series; nominal pH 1.8 otherwise). (B) Cations, added as sulfate salts. Section labels give the ion class: X^*n−*^, the KCl pH series, M^+^, M^2+^ and MO^2+^, M^3+^ and M^4+^. Each row with a black label is one salt and pH condition of this study, and concentrations refer to the added anion or cation. Large symbols show the concentration that reduced the maximum rate of apparent Fe^2+^ biooxidation by 50% relative to the untreated control on the same microplate, and horizontal bars show 95% percentile intervals from 1,000 whole-microplate bootstrap resamples; the dashed bar (Er^3+^) marks an upper limit not reached in more than 2.5% of resamples. Symbol color and shape give the comparison group of Figure S1: blue circles, sulfate, halides and thiocyanate; green downward triangles, other oxyanions; black squares, KCl at initial pH 1.4, 1.2 and 1.0; pink diamonds, M^+^; vermilion upward triangles, M^2+^ and MO^2+^; orange pentagons, other M^3+^; light blue hexagons, rare earth M^3+^; and dark red plus signs, M^4+^. Arrows mark the 14 conditions in which a 50% reduction was not reached and start at the highest tested concentration. IO_3_^−^ and Cl^−^ at pH 1.0 have no estimate because their untreated controls were not active (Text S1). Each condition was tested on 2–4 independent microplates per concentration series (Tables S1–S3). Small gray marks, one shape per study, show published half-maximal concentrations for other microorganisms: growth IC_50_ of *Pseudomonas fluorescens* FW300-N2E2 and *Rhodanobacter* sp. FW104-10B01 (vertical ticks, one per strain and medium condition, up to 11 per ion);^19^ growth EC_50_ of *Saccharomyces cerevisiae* (crosses^22^ and plus signs, 12 h^21^); 50% inhibition of S^0^ oxidation by *Acidithiobacillus thiooxidans* (asterisks);^23^ growth-rate EC_50_ of *Skeletonema costatum* (downward three-pointed marks);^24^ growth EC_50_ of *Escherichia coli* (upward three-pointed marks);^25^ and growth IC_50_ of *Desulfovibrio alaskensis* G20, read from a published figure (rightward three-pointed marks).^20^ Ions labeled in grey were tested in those studies but not here, and published values reported only as above or below a tested range are not shown. The published values differ from those of this study in endpoint, medium and exposure time. IC_20_ and IC_80_ are shown in Figures S12–S13 and fitted parameters in Tables S6–S8.

Among the sodium salts with in-range estimates, sulfate was the least inhibitory counterion; the potassium sulfate lower bound also exceeded every in-range estimate for the other potassium salts.^26^ We therefore used sulfate as the common counterion within the cation comparisons. The inhibitory ordering of anions (i.e., sulfate < chloride < bromide < nitrate < thiocyanate)^7,27^ was qualitatively consistent with the Hofmeister series.^23,28^ However, departures from the strict sequence were observed (e.g., thiocyanate < iodide,^27^ nitrate < fluoride^23^). Relative to some neutrophiles,^19^ it seems *A. ferrooxidans* could be disproportionately inhibited by weakly hydrated chaotropic anions. Inhibition by iodide was notably higher than in these neutrophiles.^19^

It is possible the generation of iodine^29–31^ exacerbated the inhibition of Fe^2+^ biooxidation here.^32^ Maybe the movement of volatile iodine between the microplate wells^33^ could explain the inactive baseline controls observed in the potassium-iodide and -iodate experiments. Several oxyanions were more inhibitory than their corresponding sodium- or potassium-sulfate controls, consistent with reports that molybdate and tungstate can inhibit Fe^2+^ metabolism.^34,35^ These oxyanions seemed inhibitory at concentrations below what was reported for some neutrophilic bacteria,^19^ but similar to what was reported for a sulfate-reducing bacterium.^20^ The potassium chloride IC_50_ was lower at nominal initial pH 1.2–1.4 than at 1.8,^36^ and the absorbance profiles did not exhibit apparent Fe^3+^ reduction under the lower pH conditions^37,38^ (Figure S14).

Silver addition strongly inhibited biooxidation.^39,40^ This silver log_10_(IC_50_) seemed lower than values reported for some neutrophilic bacteria and yeast.^19,21,22^ Divalent cations were much less inhibitory than silver, which could result from active export.^1^ These estimates were similar to those reported for *A. thiooxidans*,^23^ and higher than those reported for some neutrophilic bacteria and yeast.^19,21,22^ We previously reported high tolerance to some trivalent rare earth elements (REE)^2^ relative to some neutrophiles.^24,25^ Here, some REEs inhibited biooxidation to a certain extent; near 10^*−*3^ M, rates of biooxidation generally remained close to untreated-control rates (Figure S15), rather than showing the stimulation observed in our earlier studies with brown S^0^^41^ as the energy substrate.^2,5,42^ We observed high tolerances to gallium and indium, especially compared to some neutrophilic bacteria.^19^ We were surprised to observe this tolerance from a microorganism which relies on iron-centered respiratory and homeostatic processes and encodes *tonB*-dependent systems involved in Fe acquisition.^1,43,44^ After silver, zirconium (Zr) was the most inhibitory cation. We did not speculate on a mechanism for tetravalent-metal toxicity because sulfate-dependent complexes and hydroxo-/oxo-bridged oligomers can confound free Zr^4+^^45^ and the abiotic oxidation of Fe^2+^ by the ceric cation must be considered.^46^

To test whether ion properties that predict metal toxicity in other microorganisms^18,47,48^ also explain the differences among the ions tested here, we compared log_10_(IC_*X*_) values with some physicochemical descriptors. Twelve cation descriptors and two anion descriptors were considered (Tables S9–S11).^18,47,49–51^

Each descriptor was tested in a single-descriptor regression against an intercept-only model, and each pair of the descriptors in a two-descriptor regression against both single-descriptor models in the sets with larger sample sizes (Text S5).

Across all cations and within the class II cations,^47^ a higher adapted covalent index and a more positive *E*^*◦*^ were associated with a lower IC_50_, as was a higher covalent index for cations and anions combined, but neither association remained across cations after omission of silver (Tables S12–S15; Figure S16). Without silver, cations with a lower p*K*_1_ or a higher sulfide p*K*_sp_ instead had a lower IC_50_, as did class I cations^47^ with a higher sulfide p*K*_sp_ (Figure S17). Softer cations on the Pearson–Mawby scale had a lower IC_50_ without silver (Figure S18), although these associations were not always significant for the IC_20_ or IC_80_ (Tables S12–S15; Figure S19). With these selected descriptor values, no other association with IC_50_ survived Holm adjustment in a set of at least eight ions, and no two-descriptor model was significant (Tables S16–S24).

To summarize, we examined *A. ferrooxidans’* view of the periodic table during apparent Fe^2+^ biooxidation under aerobic conditions. Associations with the tested physicochemical descriptors depended on silver, which, along with mercury, has long been among the most inhibitory cations for Fe^2+^ oxidation by this species.^39^ These associations are consistent with binding of soft cations to sulfur-donor ligands, such as exposed iron–sulfur clusters,^47,52^ and of charge-dense cations to oxygen-donor ligands.^18,53^ However, hydrolysis, sulfate complexation, or precipitation in the medium could produce similar trends.^54^ These results do not resolve the ability of *A. ferrooxidans* to tolerate foreign ions, (intra)cellular binding targets, or growth or viability under the tested conditions. Further, these results cannot be assumed for growth on alternative energy substrates or under different oxygen conditions, or for other microorganisms.

These findings motivate three hypotheses. First, adaptations supporting acidophile respiration and metal tolerance could also impose a fitness cost by providing binding sites for other ions. The occupation of copper-binding sites^55^ in envelope proteins^56^ by silver could be an example. Such sites in the envelope-spanning Fe^2+^-oxidation chain^57^ are accessible without crossing the cytoplasmic membrane, and binding of silver to thiol and iron–sulfur targets^52^ there could explain the inhibition at lower concentrations than reported for neutrophilic microorganisms. Metal binding to rusticyanin^58^ or AcoP^59^ could alter electron flow through proteins encoded by the *rus* operon and affect cellular redox balance. This could in turn affect RegA regulation of Fe- and S-oxidation genes.^60^ Such effects could explain why cationic inhibition can depend on the energy substrate,^7^ as we have observed with cobalt,^61^ gallium, and indium (unpublished). Second, acid production or possibly the underlying physiology could offer protection during metal mobilization. At low pH, protons compete with metal cations for carboxylate and phosphate sites, sulfate complexation lowers free-cation activity, and the inside-positive membrane potential of acidophiles opposes cation entry.^54^ This could contribute to high divalent- and trivalent-cation tolerance. It seems possible that the (low) solubility of sulfide species could offer protection against the inhibitory effects of chalcophile cations, particularly in natural sulfide-rock environments.^62–64^ Stronger potassium-chloride inhibition at lower pH here and greater copper tolerance at lower pH elsewhere^36^ suggest that acidity can increase or decrease inhibition depending on the ion. *A. ferrooxidans*’ sensitivity to anions and organic acids has been related to its membrane potential favoring anion accumulation and intracellular pH gradient.^65^ This could partially, but maybe not entirely,^34,35^ explain the observed oxyanion sensitivity. Third, the high gallium tolerance raises the possibility that separation of extracellular Fe^2+^ oxidation from assimilatory iron uptake^57^ limits exposure of vulnerable intracellular targets to ferric-iron mimics by exclusion.^66^ Maybe these hypotheses, together, could suggest that the observed selective metal tolerance may incidentally emerge from adaptations for energy acquisition from Fe^2+^ at low pH.

## Data Availability

The experimental dataset was previously deposited on Zenodo,^8^ and the experimental methods were previously described.^10^ The full analysis and visualization code repository are available on Zenodo.^67^

## Use of Artificial Intelligence Tools

Claude (Anthropic; Opus 5.5 Medium–Extra, Fable 5.2 Medium–Extra) and ChatGPT (OpenAI; GPT-6.2 Astra Ultra) were used to write and test the analysis and visualization code that was deposited in the underlying repository, to format the figures using Matplotlib and tables and LaTeX files, and to revise the main and supplemental text to adhere to the word count. These authors directed this work, checked code outputs, and take full responsibility for the content of this article.

## Acknowledgements

The authors acknowledge support from the Columbia University Qiu Zhong Wei Research Projects program and the Air Force Office of Scientific Research under Award No. FA9550-25-1-0221. D.A.D. was partially supported by the National Science Foundation Graduate Research Fellowship Program (Grant No. #DGE-2437839), the Tau Beta Pi Fellowship, and the Bourbon County Educational Fund. Any opinions, findings, and conclusions or recommendations expressed in this material are those of the author(s) and do not necessarily reflect the views or policies of the National Science Foundation or the U.S. Government.

## Author Contributions

**D.A.D**. and **W.W**. contributed equally to this work. The order of names was decided by mutual agreement between these two authors. **D.A.D**.: conceptualization (equal), methodology (equal), software (lead for figure and table code; supporting for analysis code), validation (supporting), formal analysis (supporting), data curation, visualization (lead), resources (equal), writing – original draft (lead), writing – review & editing (equal), and funding acquisition. **W.W**.: conceptualization (equal), methodology (equal), software (lead for analysis code; supporting for figure and table code), validation (lead), formal analysis (lead), visualization (supporting), resources (equal), writing – original draft (supporting), and writing – review & editing (equal). **S.B**.: writing – review & editing (equal), supervision, project administration, and funding acquisition.

## Competing Interests

The authors declare no competing interests.

## Notes

https://doi.org/10.5281/zenodo.25030560

### Competing Interest Statement

The authors have declared no competing interest.

