## supplemental_information_v01 for "Physicochemical correlates of ionic inhibition for *Acidithiobacillus ferrooxidans* grown on ferrous iron"

[*]Email: sb2373@columbia.edu
[#]These authors contributed equally to this work.


Number of pages: 69
Number of texts: 5
Number of equations: 17
Number of tables: 24
Number of figures: 15

### CONTENTS


**Text S1**. Microplate measurements and maximum rate of apparent $Fe^{2+}$ biooxidation.

**Text S2**. Photometric range and excluded microplate columns.

**Text S3**. Dose-response fits and absolute inhibitory concentrations.

**Text S4**. Conversion to added-ion molarity.

**Text S5**. Associations between ion properties and inhibitory concentrations.

**Equations S1–S3**. Abiotic correction of well absorbance and calculation of the microplate replicate.

**Equations S4–S5**. Maximum rate of apparent $Fe^{2+}$ biooxidation and normalization to the untreated control.

**Equations S6–S8**. Dose-response fits and absolute inhibitory concentrations.

**Equations S9–S9**. Conversion to added-ion molarity.

**Equations S10–S12**. Covalent index, ionic potential, and absolute hardness.

**Equations S13–S17**. Endpoint uncertainty, descriptor ranges, and likelihood for estimates and lower bounds.

**Table S1**. Microplates and dosing series for anion comparisons.

**Table S2**. Microplates and dosing series for the potassium chloride pH series.

**Table S3**. Microplates and dosing series for cation comparisons.

**Table S4**. Microplate columns excluded by the photometric-range screen.

**Table S5**. Inhibitory concentrations refitted from maximum-rate windows below the reader's compressed range.

**Table S6**. Dose-response fits and absolute inhibitory concentrations for anion comparisons.

**Table S7**. Dose-response fits and absolute inhibitory concentrations for the potassium chloride pH series.

**Table S8**. Dose-response fits and absolute inhibitory concentrations for cation comparisons.

**Table S9**. Selected cation descriptors and their retained ranges.

**Table S10**. Selected anion descriptors, retained ranges, and crystal-derived volumes.

**Table S11**. Additional cation descriptors used in the expanded screen.

**Table S12**. Associations between cation properties and inhibitory concentrations with and without silver.

**Table S13**. Associations between ion properties and inhibitory concentrations for anions alone and for cations and anions combined.

**Table S14**. Associations between twelve cation descriptors and inhibitory concentrations.

**Table S15**. Descriptor associations within published cation orbital classes.

**Table S16**. Associations between cation properties and inhibitory concentrations within each formal charge class.

**Table S17**. Matched comparisons of cation hardness scales at $IC_{50}$.

**Table S18**. Associations under alternative source conventions fitted to the same cations.

**Table S19**. Correlations between cation properties and in-range $IC_{50}$ estimates.

**Table S20**. Correlations between twelve cation descriptors and in-range $IC_{50}$ estimates.

**Table S21**. Alternative descriptor models for 31 monatomic cations.

**Table S22**. Alternative descriptor models for cations with reported empirical softness.

**Table S23**. Alternative descriptor models for cations with experimentally determined hydrolysis constants.

**Table S24**. Association between anion volume and inhibitory concentrations.

**Figure S1**. Tested concentrations of inorganic salts in AFM1 and the potassium chloride pH series.

**Figure S2**. First-reading abiotic absorbance at 380 nm versus added compound concentration.

**Figure S3**. Post-peak decline in abiotic-corrected absorbance at 380 nm during apparent $Fe^{2+}$ biooxidation.

**Figure S4**. Normalized maximum rates and fitted concentration–response curves: sulfate, halides and thiocyanate.

**Figure S5**. Normalized maximum rates and fitted concentration–response curves: the potassium chloride pH series.

**Figure S6**. Normalized maximum rates and fitted concentration–response curves: other oxyanions.

**Figure S7**. Normalized maximum rates and fitted concentration–response curves: $M^{+}$.

**Figure S8**. Normalized maximum rates and fitted concentration–response curves: $M^{2+}$ and $MO^{2+}$.

**Figure S9**. Normalized maximum rates and fitted concentration–response curves: other $M^{3+}$.

**Figure S10**. Normalized maximum rates and fitted concentration–response curves: rare earth $M^{3+}$.

**Figure S11**. Normalized maximum rates and fitted concentration–response curves: $M^{4+}$.

**Figure S12**. Absolute $IC_{20}$ of the anions and cations.

**Figure S13**. Absolute $IC_{80}$ of the anions and cations.

**Figure S14**. Abiotic-corrected absorbance at 380 nm for potassium chloride at different initial pH values.

**Figure S15**. Time courses of apparent $Fe^{2+}$ oxidation for the 12 rare earth $M^{3+}$.

**Figure S16**. Descriptor associations that are significant for all 31 monatomic cations.

**Figure S17**. Descriptor associations that are significant for cations without silver.

**Figure S18**. Associations with Pearson–Mawby softness, ionic potential and the combined-ion covalent index.

**Figure S19**. Descriptor associations that are significant within formal-charge classes.

### Supplementary text

#### Text S1. Microplate measurements and maximum rate of apparent $Fe^{2+}$ biooxidation.

Each physical microplate contained an untreated control and up to nine added-salt concentrations in columns 2–11. Three wells were inoculated (rows E–G) and three were left uninoculated (rows B–D) in each column. Plate layout, acquisition of absorbance at 380 nm ($A_{380}$), and the calculation of elapsed time from the first acquisition of each plate were described previously.[1] The well measurements and instrument timestamps were obtained from the data deposit.[2] Fourteen acquisitions formed seven pairs with identical interior-well readings. Both acquisitions in each pair were excluded. Most plates had 17 acquisitions over approximately 7 d. The potassium iodate plates had seven acquisitions over 2.5 d.

The three inoculated wells of each microplate ($N = 3$) were inoculated from three separately grown cultures, and every replicate microplate used an independent set of three cultures.[2] Independent microplates were therefore considered biological replicates, and each series of added-salt concentrations was tested on $n =$2–4 independent microplates (Tables S1–S3).

Within each column at each retained acquisition, we averaged the three matched uninoculated wells (Equation S1), subtracted this average from each inoculated well (Equation S2), and averaged the three corrected inoculated wells (Equation S3). The resulting $\Delta A_{380,\mathrm{net}}$ was one replicate value for that physical plate, concentration, and acquisition. The $\Delta$ denotes subtraction of the concurrent abiotic measurement. Each plate therefore contributed one trajectory per tested concentration. For trajectories spanning multiple microplates, the plotted mean and sample standard deviation summarize the plate replicate values at the corresponding acquisition round.

For each plate and concentration with at least four retained acquisitions, we calculated the maximum rate of apparent $Fe^{2+}$ biooxidation from the steepest least-squares slope over three consecutive acquisitions (Equation S4).[3] This calculation accommodates a decrease in the signal after its maximum. Figure S3 includes traces that reached at least 0.5 AU and ended more than 10% below their own peak. Each maximum rate was then expressed as a percentage of the untreated control rate on the same microplate (Equation S5). The median untreated-control rate was 2.4 AU $d^{-1}$. Insufficient untreated-control activity precluded normalization for two of six potassium iodide plates (0.01 and 0.08 AU $d^{-1}$), all three potassium iodate plates ($-0.008$ to 0.009 AU $d^{-1}$), and all three potassium chloride plates at pH 1.0 (0.009 to 0.043 AU $d^{-1}$). Every other untreated control reached at least 1.3 AU $d^{-1}$. The four remaining potassium iodide plates contributed to the fits. Tables S1–S3 give the plate inventories.

#### Text S2. Photometric range and excluded microplate columns.

Additives that absorb near 380 nm, scatter light, or change the iron chemistry of AFM1 can raise the abiotic $A_{380}$ independently of biological activity. Such additive absorbance is removed from $r_{\mathrm{max}}$ by subtracting the matched uninoculated wells at each acquisition (Text S1), provided that absorbances remain additive, that is, within the photometric range of the reader.[4,5] A microplate column was therefore excluded only when its $r_{\mathrm{max}}$ could not be measured within that range, by either of two criteria. First, any of its six wells read at the reader’s upper limit of 4.0 AU at or before the last acquisition of its $r_{\mathrm{max}}$ window. Second, its first-reading abiotic $A_{380}$ already exceeded the absorbance at which the reader’s response departs from linear by 5%, so that the subsequent biological increase could not be resolved. This absorbance was obtained by fitting the unabsorbed stray-light model, $A_{\mathrm{meas}} = -\log_{10}[(10^{-A} + s)/(1 + s)]$ with $A = A_0 + \varepsilon[Fe^{3+}]$,[4] to the median first-reading abiotic $A_{380}$ of the ferric chloride and ferric sulfate series (41 concentrations, each series against its own untreated control). The fit gave $\varepsilon = 47$ AU $M^{-1}$ and a stray-light fraction $s = 0.045\%$ (root-mean-square residual 0.042 AU); the response departed from linear by 2% at 2.37 AU and by 5% at 2.81 AU, and approached a plateau of 3.35 AU, well below the nominal limit (Figure S2). Of 3,249 microplate columns, 33 were excluded (11 by the first criterion, 22 by the second) in 11 of the 54 series; no untreated control and no series was excluded entirely (Table S4). The dose-response fits, their whole-microplate bootstrap intervals, and the $IC_x$ estimates in Figure 1 and Tables S6–S8 omit the excluded columns. Because the response of the plate reader flattens well below its nominal limit, inoculated wells that accumulate $Fe^{3+}$ can also reach the compressed range during their $r_{\mathrm{max}}$ window. As a sensitivity analysis, we recomputed $r_{\mathrm{max}}$ after treating readings above 3.05 AU, where the modeled slope of the response falls to one half, as missing (cutoff), and again after converting the remaining readings to absorbance without stray light (corrected), and refitted the dose-response curves with the same excluded columns, normalization, and endpoint classification (point estimates only; Table S5). The cutoff moved the $r_{\mathrm{max}}$ window in 1,114 of 2,776 treated columns and 105 of 313 untreated controls. Across the 37 $IC_{50}$ estimates that were in range under both definitions, the median ratio of the cutoff to the reported estimate was 0.97 (5th–95th percentiles 0.69–1.16); 7 changed by more than 1.25-fold and 2 of all $IC_{50}$ endpoints changed status. $IC_{20}$ was the most sensitive endpoint (15 of 39 beyond 1.25-fold) and $IC_{80}$ the least (3 of 36). The stray-light correction itself changed the endpoints little relative to the cutoff alone (median ratio 1.00 at $IC_{50}$). The reported endpoints use every reading, as described in Text S1.

#### Text S3. Dose-response fits and absolute inhibitory concentrations.

For each salt and initial pH, the normalized maximum rates at nonzero concentrations were pooled across dosing series. Each observation was the response of one independent physical plate at one concentration. The untreated response was 100% by construction. A four-parameter log-logistic curve (Equation S6) was fitted to the nonzero doses by bounded nonlinear least squares using the trust-region reflective algorithm in SciPy.[6–8] Fits were started at three Hill coefficients (0.5, 1, and 2) and six midpoint locations: five equally spaced on the $\log_{10}$ concentration axis and a sixth based on the mean dose responses. For this sixth start, we interpolated the first downward crossing of the middle of the observed response range, when present, or used the tested concentration with the closest response. We retained the converged fit with the lowest residual sum of squares.

Absolute $IC_{20}$, $IC_{50}$, and $IC_{80}$ were evaluated relative to the untreated response (Equation S7).[9] The fitted midpoint describes the concentration halfway between the fitted plateaus. An absolute endpoint was reported when the curve crossed the specified response within the tested range. If every tested dose mean was above that response and the fitted crossing was above the tested range or absent, the highest tested concentration was reported as a lower bound. Other extrapolated or indeterminate crossings were excluded from endpoint comparisons. The coefficient of determination (Equation S8) describes each fit on the observed rate scale. Tables S6–S8 report the results.

Within each dosing series, physical microplates were sampled with replacement 1,000 times, retaining all concentrations and their shared untreated control from each selected plate. A physical plate contributing to multiple salts received the same multiplicity for those salts within a draw. We refitted the curve and calculated all three absolute endpoints from that curve in each draw.[10,11] A curve that failed to reach an endpoint was assigned an infinite value for that endpoint. The reported confidence limits are the 2.5th and 97.5th empirical percentiles. These limits reflect between-plate variation conditional on the observed dosing series. They can be discrete for a series with few plates.

#### Text S4. Conversion to added-ion molarity.

Concentrations used for each comparison were expressed on the basis of the added salt or converted to the molarity of the focal ion using the number of those ions per formula unit (Equation S9). This conversion was applied to each estimate, confidence limit, and tested bound. These are added concentrations in AFM1, either nominal or calculated from measured stocks as identified in Tables S1–S3.

#### Text S5. Associations between ion properties and inhibitory concentrations.

The primary descriptors were Pearson–Mawby softness, adapted covalent index (Equation S10), ionic potential (Equation S11), and Pearson absolute hardness (Equation S12).[12–14] Tables S9 and S10 identify the selected inputs, their ranges, and their sources. For the 31 monatomic cations, we used elemental Pauling electronegativities and six-coordinate effective ionic radii for the specified oxidation and spin states.[15,16] Cation hardness used successive ground-state ionization energies.[17] The anion hardness proxy used the ionization energy and electron affinity of the neutral parent. The primary softness analysis included the 14 cations for which the empirical softness had been calculated from Pearson–Mawby coordinate bond energies.[12] Additional softness fits used published tabulations and thermochemical reconstructions, retaining the coverage and comparable ranges for each source convention. For an independent polarizability-based hardness scale,[18] we used printed values for 23 cations and values digitized from a figure of that study for the remaining eight. This scale was examined as an additional descriptor (Table S17), and the reciprocals of both hardness scales as alternative model forms (Table S21).

For each descriptor, the response was the $\log_{10}$ of the absolute added-ion endpoint in M (Equation S13). The width of each finite two-sided whole-microplate bootstrap interval supplied its working standard error (Equation S14). Horizontal bars in Figures S16–S19 span the retained comparable descriptor values, including within-source alternatives. These ranges carry no assigned confidence level. For fitting, we used a uniform distribution over each range and held singly reported values and formal charge fixed. Twelve-point Gauss–Legendre quadrature per varying input gave the expected response (Equation S15) and its contribution to total response variance (Equation S16). Each predictor was scaled using the selected descriptor values for the training ions.

The Gaussian likelihood (Equation S17) included the available endpoint width, descriptor range, and residual between-ion variance. The descriptor regressions used marginal endpoint widths with a separate likelihood contribution for each observation. Shared-plate covariance between salts was not estimated in these regressions. A tested lower bound entered at the highest tested ion concentration.[19] Three in-range estimates had an unbounded upper confidence limit: aluminum $IC_{20}$, erbium $IC_{50}$, and sulfite $IC_{80}$. For these three estimates we used a one-sided likelihood contribution at the finite lower confidence limit. Sensitivity fits repeated the analysis after omitting these estimates or including their fitted locations with the common residual variance.

A likelihood-ratio test compared each slope model with its intercept-only counterpart. Its $\chi^2_1$ reference distribution is asymptotic, with limited information in small charge classes. Holm adjustment was applied within each endpoint and across endpoints for the specified test families (Tables S12, S16, and S13).[20] For the anion hardness proxy and combined-ion descriptor analyses, the potassium salt represented an anion tested with both sodium and potassium. For the anion-volume regressions, we matched each eligible potassium or sodium salt at pH 1.8 to the effective volume of the nominal anion calculated from crystalline salts (Table S10).[21] Each counterion series was fitted separately. The source's tabulated volume error supplied the symmetric range about the selected value. As a small-sample sensitivity analysis, we compared the absolute likelihood score for zero slope with its distribution over every assignment of the anion-volume records within each counterion series (9! for potassium and 6! for sodium). An ion retained its endpoints, confidence limits, and bounds at all three inhibition levels in each permutation. This comparison assumes that the volume labels are exchangeable under the null hypothesis. Holm adjustment was applied separately to the six likelihood-ratio tests and the six permutation tests (Table S24). Associations were interpreted only in sets of at least eight ions, the minimum also required for the two-descriptor models described below. Outside the anion-volume comparison, sets of four to seven ions were fitted and their slopes are reported, but they were not tested; they were left out of the Holm adjustments and have no adjusted $P$ value. Sets of fewer than four ions were not fitted.

To assess the influence of silver on the pooled covalent-index association and of aluminum on the $M^{3+}$ hardness associations, we refitted each pair of slopes to the same resampled plates and descriptor draws, with and without the ion (Tables S12 and S17). Each draw was classified from its own fitted crossings and its own dose means, using the microplate columns retained for the fits and only the concentrations present in that draw. Non-quantifiable crossings were omitted from that draw. Both slopes in a pair used the full ion set's descriptor scale. The in-range $IC_{50}$ sensitivity analysis compared linear and rank correlations (Pearson and Spearman coefficients)[22] using paired plate draws and sampled descriptor values (Table S19). Two-sided ion-label permutation tests were unadjusted for this secondary set of comparisons.[23]

Alternative model forms were compared on matched sets of 31 monatomic cations, 14 cations with primary empirical softness, or 23 cations with experimentally determined first hydrolysis constants at 25 $^\circ$C and zero ionic strength (Tables S9, S21, S22, and S23). We repeated the comparisons after omitting silver wherever it was present. The candidates included intercept-only, linear, log-transformed, reciprocal-hardness, quadratic, and restricted cubic spline models.[12,18,24,25] The splines used knots at the 10th, 50th, and 90th percentiles of the training values with linear tails. Lower small-sample corrected Akaike information criterion (AICc) values indicate better fit within the same endpoint and ion set. For leave-one-ion-out scoring, all transformations and coefficients were estimated on the training ions. We scored the held-out observation with its own endpoint width and descriptor range. Higher summed held-out log densities or log survival probabilities indicate better predictive performance.

The expanded screen comprised twelve descriptors used in earlier studies of metal toxicity:[12,13] the adapted covalent index, $z^2/r$, ionic potential, Pearson hardness, published Pearson–Mawby softness, the first hydrolysis constant ($\mathrm{p}K_1$), the metal sulfide solubility product ($\mathrm{p}K_{\mathrm{sp}}$), the standard reduction potential of the aqueous ion to the metal ($E^\circ$), the ionization-energy difference ($\Delta\mathrm{IP}$), the atomic number divided by $\Delta\mathrm{IP}$ and its logarithm, and the logarithm of atomic radius divided by atomic weight (Table S11). The twelve-descriptor screen (Tables S11, S14, S15 and S18) used the same likelihood, standardized each descriptor within the included cations, and first fitted one descriptor at a time. Holm adjustment was applied across the twelve descriptors within each endpoint and cation set (Table S14). Alternative source conventions were compared on the same cations (Table S18), and the associations were also examined within previously assigned orbital classes (Table S15).[13] For in-range $\mathrm{IC}_{50}$ estimates, Pearson and Spearman correlations with the twelve descriptors incorporated endpoint and descriptor uncertainty as described above and were Holm-adjusted across descriptors (Table S20). Without silver, $\mathrm{p}K_1$, $z^2/r$ and ionic potential were correlated with in-range $\log_{10}(\mathrm{IC}_{50})$ by both Pearson and Spearman coefficients, and $\Delta\mathrm{IP}$ (without silver) and the radius-to-weight ratio (with or without silver) by the Spearman coefficient only.

Two-descriptor (multivariable) models were then fitted for every pair of the twelve descriptors at each endpoint, for all cations and with silver omitted, as additive models of the two standardized descriptors with the same likelihood, using the cations that had both values and requiring at least eight. Each term was tested by a likelihood-ratio test against the single-descriptor model without it, fitted to the same cations and descriptor values, the larger of the two $P$ values was Holm-adjusted across the pairs within each endpoint and ion set, and a pair was called significant when this adjusted value was below 0.05. None of the 66 pairs was significant at any endpoint in either ion set (smallest adjusted $P = 0.43$; 19–31 cations per model).

### Supplementary equations

For correction of absorbance at each acquisition, the mean absorbance of the three matched abiotic wells ($\overline{A}^{\mathrm{ab}}_{380,c,p}(t_k)$; AU) was calculated as:

$$\overline{A}^{\mathrm{ab}}_{380,c,p}(t_k) = \frac{1}{3}\sum_{j=1}^{3} A^{\mathrm{ab}}_{380,j,c,p}(t_k). \quad \text{(Equation S1)}$$

Here $A^{\mathrm{ab}}_{380,j,c,p}(t_k)$ is the absorbance at 380 nm (AU) in abiotic well $j$ at added-salt concentration $c$ (M) on physical microplate $p$ at acquisition $k$, and $t_k$ is the elapsed acquisition time (d) calculated as described in Text S1. The abiotic-corrected absorbance in inoculated well $i$ ($\Delta A_{380,\mathrm{net},i,c,p}(t_k)$; AU) was calculated as:

$$\Delta A_{380,\mathrm{net},i,c,p}(t_k) = A^{\mathrm{inoc}}_{380,i,c,p}(t_k) - \overline{A}^{\mathrm{ab}}_{380,c,p}(t_k). \quad \text{(Equation S2)}$$

Here $A^{\mathrm{inoc}}_{380,i,c,p}(t_k)$ is the measured absorbance (AU) in inoculated well $i$ at the same concentration, acquisition time, and plate as the three abiotic wells. The symbol $\Delta$ denotes the difference between the two concurrently measured absorbances. The measurements enter this calculation directly, so the corrected absorbance at the initial acquisition can be nonzero. The plate replicate value ($\Delta A_{380,\mathrm{net},c,p}(t_k)$; AU) was calculated as:

$$\Delta A_{380,\mathrm{net},c,p}(t_k) = \frac{1}{3}\sum_{i=1}^{3} \Delta A_{380,\mathrm{net},i,c,p}(t_k). \quad \text{(Equation S3)}$$

Each plotted replicate represents the mean of the three corrected inoculated wells. For the rate calculation, all six well readings in the column had to be available at each acquisition included in a slope.

For comparison of apparent $Fe^{2+}$ biooxidation across concentrations, the maximum rate on each physical plate ($r_{\mathrm{max},c,p}$; AU $\mathrm{d}^{-1}$) was calculated as:

$$r_{\mathrm{max},c,p} = \max_{k \in \mathcal{W}_{c,p}} \frac{\sum\limits_{j=k}^{k+2} (t_j - \bar{t}_k)\left[\Delta A_{380,\mathrm{net},c,p}(t_j) - \overline{\Delta A}_{k,c,p}\right]}{\sum\limits_{j=k}^{k+2} (t_j - \bar{t}_k)^2}. \quad \text{(Equation S4)}$$

Here $\mathcal{W}_{c,p}$ is the set of starting acquisition indices for complete three-acquisition windows, $\bar{t}_k$ is the mean elapsed time (d) in window $k$, and $\overline{\Delta A}_{k,c,p}$ is the mean plate replicate absorbance (AU) across that window. At least four retained acquisitions were required for the trajectory. The normalized maximum rate ($r_{\mathrm{max,norm},c,p}$; % of the untreated control) was calculated as:

$$r_{\mathrm{max,norm},c,p} = 100\,\frac{r_{\mathrm{max},c,p}}{r_{\mathrm{max},0,p}}. \quad \text{(Equation S5)}$$

Here $r_{\mathrm{max},0,p}$ is the maximum rate (AU $\mathrm{d}^{-1}$) in the untreated control on the same physical plate. Text S1 identifies the controls with insufficient activity for this normalization.

For the concentration–response analysis, the predicted normalized maximum rate at added-salt concentration $C$ ($\widehat{y}(C)$; % of the untreated control) was calculated as:

$$\widehat{y}(C) = b + \frac{t - b}{1 + (C/C_{\mathrm{mid}})^h}. \quad \text{(Equation S6)}$$

Here $t$ and $b$ are the fitted low- and high-concentration plateaus, respectively (% of the untreated control), $C_{\mathrm{mid}}$ is the fitted midpoint concentration (M), and $h$ is the Hill coefficient (unitless). We allowed $t$ to vary freely and constrained $b$ to between zero and the largest observed response, $h$ to 0.1–10, and $\log_{10}(C_{\mathrm{mid}})$ to within 1.5 units beyond either end of the tested concentration range. The absolute concentration of added salt producing $x$% inhibition ($\mathrm{IC}_x$; M) was calculated as:

$$\mathrm{IC}_x = C_{\mathrm{mid}} \left[\frac{t - (100 - x)}{(100 - x) - b}\right]^{1/h}. \quad \text{(Equation S7)}$$

Here $x$ is the percent reduction sought (20, 50, or 80). A finite inhibitory crossing requires $t > 100 - x > b$. Text S3 gives the criteria for reporting a fitted value or tested bound. The coefficient of determination for the observed plate responses ($R^2$; unitless) was calculated as:

$$R^2 = 1 - \frac{\sum_{m=1}^{n}[y_m - \widehat{y}(C_m)]^2}{\sum_{m=1}^{n}(y_m - \overline{y})^2}. \tag{Equation S8}$$

Here $n$ is the number of nonzero-dose plate observations used in that fit, $y_m$ is the observed normalized maximum rate (%) at the added-salt concentration $C_m$ (M), and $\overline{y}$ is the mean observed response (%) across those observations.

For comparisons among salts and charge classes, the inhibitory concentration on the added-ion basis ($\mathrm{IC}_{x,\mathrm{ion}}$; M) was calculated as:

$$\mathrm{IC}_{x,\mathrm{ion}} = \nu_{\mathrm{ion}}\, \mathrm{IC}_{x,\mathrm{salt}}. \tag{Equation S9}$$

Here $\mathrm{IC}_{x,\mathrm{salt}}$ is the inhibitory concentration on the added-salt basis (M), and $\nu_{\mathrm{ion}}$ is the number of nominal focal ions per formula unit of added salt (unitless). The same multiplier converts both confidence limits or a tested bound to the ion basis.

For the descriptor comparisons, the adapted covalent index for ion $i$ ($K_{\mathrm{cov},i}$; Å) was calculated as:

$$K_{\mathrm{cov},i} = \chi_i^2 r_i. \tag{Equation S10}$$

Here $\chi_i$ is the elemental Pauling electronegativity (unitless), and $r_i$ is the designated effective ionic radius (Å). The radius convention and sources are given in Tables S9 and S10. The signed ionic potential for ion $i$ ($P_i$; $\text{Å}^{-1}$) was calculated as:

$$P_i = \frac{z_i}{r_i}, \tag{Equation S11}$$

where $z_i$ is the signed formal charge number (unitless). The combined-ion comparisons also used the magnitude of this potential, and the alternative-model comparison used $z_i^2/r_i$ ($\text{Å}^{-1}$). The Pearson absolute hardness ($\eta_i$; eV) was calculated as:

$$\eta_i = \frac{I_i - A_i}{2}, \tag{Equation S12}$$

where $I_i$ and $A_i$ are respectively the ionization energy and electron affinity (eV) of the reference species. For a cation of charge $+q$, these are the $(q + 1)$th and $q$th ionization energies of its neutral element. For the anion hardness proxy, both inputs refer to the neutral parent. The polarizability-based hardness uses an independent published scale.[18]

For regression of the inhibitory concentrations against ion properties, the response for an in-range observation at endpoint $x$ ($y_i$; $\log_{10}$ of the concentration in M) was calculated as:

$$y_i = \log_{10}(\mathrm{IC}_{x,\mathrm{ion},i}). \tag{Equation S13}$$

Here $\mathrm{IC}_{x,\mathrm{ion},i}$ is the added-ion inhibitory concentration (M) for observation $i$. Its working standard error ($s_i$; $\log_{10}$ units) was calculated from a finite two-sided 95% interval as:

$$s_i = \frac{\log_{10}(u_i/l_i)}{2\,\Phi^{-1}(0.975)}, \tag{Equation S14}$$

where $l_i$ and $u_i$ are the lower and upper 95% confidence limits (M) and $\Phi$ is the standard normal cumulative distribution function. This approximation uses the full interval width on the log scale. The expected log response for observation $i$ ($m_i$; $\log_{10}$ units) was calculated as:

$$m_i = \mathrm{E}_{X_i}\big[f(X_i)\big], \tag{Equation S15}$$

where $X_i$ denotes the descriptor value or vector of values sampled over its retained range and $f$ is the fitted response function on the log scale. For a known single descriptor value, its expectation reduces to the prediction at that value. The total working response variance ($v_i$; squared $\log_{10}$ units) was calculated as:

$$v_i = \tau^2 + \mathrm{Var}_{X_i}\big[f(X_i)\big] + s_i^2, \tag{Equation S16}$$

where $\tau^2$ is the residual between-ion variance and the second term is the variance of the prediction over the descriptor range. The range contributes zero variance for a fixed descriptor. The model log likelihood ($\ell$; unitless) was calculated as:

$$\ell = \sum_{i \in E} \left[ \ln \phi\left( \frac{y_i - m_i}{\sqrt{v_i}} \right) - \frac{1}{2} \ln v_i \right] + \sum_{i \in B} \ln \Phi\left( \frac{m_i - L_i}{\sqrt{v_i}} \right). \tag{Equation S17}$$

Here $\phi$ is the standard normal density, $E$ contains the estimates with finite two-sided intervals, and $B$ contains the one-sided observations. The limit $L_i$ is the highest tested concentration or, for the two open intervals specified in Text S5, the finite lower confidence limit, expressed as the $\log_{10}$ of the concentration in M. One-sided observations contribute a survival probability with $s_i = 0$.

### Supplementary tables

**Table S1. Microplates and dosing series for anion comparisons.** The first column gives the salt tested at initial pH 1.8. Basis identifies whether concentrations were nominal (calculated from reagent mass and final volume) or calculated from the ICP-OES-measured parent stock and the dilution factors, as recorded in the dataset.[2] Concentrations were nominal for 6 salts and calculated from ICP-OES-measured stocks for the remaining 45 salts. Run and Used give the numbers of independently inoculated microplates tested and retained for dose-response analysis. Series counts distinct sets of dosing concentrations. $n$ gives the number of independently inoculated microplates per dosing series retained for analysis, expressed as a range when series differed. Doses counts distinct nonzero added-salt concentrations. Reads gives the number of retained absorbance acquisitions per microplate, expressed as a range when the counts differed. Notes identify exceptions and shared conditions.

| Salt | Basis | Run | Used | Series | $n$ | Doses | Reads | Notes |
|---|---|---:|---:|---:|---:|---:|---:|---|
| $Na_2SO_4$ | Measured | 9 | 9 | 3 | 3 | 21 | 16–17 | – |
| $K_2SO_4$ | Measured | 9 | 9 | 3 | 3 | 27 | 17–18 | – |
| KF | Nominal | 6 | 6 | 2 | 3 | 18 | 14–17 | – |
| NaCl | Measured | 6 | 6 | 2 | 3 | 18 | 17 | – |
| $FeCl_3$ | Measured | 9 | 9 | 3 | 3 | 18 | 17 | – |
| KBr | Measured | 12 | 12 | 4 | 3 | 29 | 17–18 | – |
| KI | Measured | 6 | 4 | 2 | 2 | 18 | 17 | Untreated-control activity too low for normalization on 2 plates. |
| $KNO_3$ | Measured | 9 | 9 | 3 | 3 | 21 | 17 | – |
| $KH_2PO_4$ | Measured | 9 | 9 | 3 | 3 | 21 | 16–17 | – |
| KSCN | Nominal | 3 | 3 | 1 | 3 | 9 | 17 | – |
| $Na_2SO_3$ | Measured | 3 | 3 | 1 | 3 | 8 | 17 | – |
| $Na_2CrO_4$ | Nominal | 3 | 3 | 1 | 3 | 9 | 17 | – |
| $K_2Cr_2O_7$ | Nominal | 3 | 3 | 1 | 3 | 9 | 16–17 | – |
| $KIO_3$ | Measured | 3 | 0 | 1 | 0 | 8 | 7 | Untreated-control activity too low for normalization. |
| $Na_2SeO_3$ | Nominal | 3 | 3 | 1 | 3 | 9 | 17 | – |
| $Na_2MoO_4$ | Measured | 3 | 3 | 1 | 3 | 9 | 17 | – |
| $Na_2WO_4$ | Measured | 3 | 3 | 1 | 3 | 9 | 16–17 | – |
| $KReO_4$ | Measured | 3 | 3 | 1 | 3 | 9 | 17 | – |
| KCl | Measured | 9 | 9 | 3 | 3 | 27 | 17–18 | – |

**Table S2. Microplates and dosing series for the potassium chloride pH series.** The first column gives the initial pH of the potassium chloride series. Basis identifies whether concentrations were nominal (calculated from reagent mass and final volume) or calculated from the ICP-OES-measured parent stock and the dilution factors, as recorded in the dataset.[2] Run and Used give the numbers of independently inoculated microplates tested and retained for dose-response analysis. Series counts distinct sets of dosing concentrations. $n$ gives the number of independently inoculated microplates per dosing series retained for analysis, expressed as a range when series differed. Doses counts distinct nonzero added-salt concentrations. Reads gives the number of retained absorbance acquisitions per microplate, expressed as a range when the counts differed. Notes identify exceptions and shared conditions.

| Initial pH | Basis | Run | Used | Series | $n$ | Doses | Reads | Notes |
|---|---|---:|---:|---:|---:|---:|---:|---|
| 1.8 | Measured | 9 | 9 | 3 | 3 | 27 | 17–18 | Screen at pH 1.8. |
| 1.4 | Measured | 3 | 3 | 1 | 3 | 9 | 17 | – |
| 1.2 | Measured | 3 | 3 | 1 | 3 | 9 | 17 | – |
| 1.0 | Measured | 3 | 0 | 1 | 0 | 9 | 17 | Untreated-control activity too low for normalization. |

**Table S3. Microplates and dosing series for cation comparisons.** The first column gives the salt tested at initial pH 1.8. Basis identifies whether concentrations were nominal (calculated from reagent mass and final volume) or calculated from the ICP-OES-measured parent stock and the dilution factors, as recorded in the dataset.[2] Run and Used give the numbers of independently inoculated microplates tested and retained for dose-response analysis. Series counts distinct sets of dosing concentrations. $n$ gives the number of independently inoculated microplates per dosing series retained for analysis, expressed as a range when series differed. Doses counts distinct nonzero added-salt concentrations. Reads gives the number of retained absorbance acquisitions per microplate, expressed as a range when the counts differed. Notes identify exceptions and shared conditions.

| Salt | Basis | Run | Used | Series | $n$ | Doses | Reads | Notes |
|---|---|---|---|---|---|---|---|---|
| $Na_2SO_4$ | Measured | 9 | 9 | 3 | 3 | 21 | 16–17 | – |
| $K_2SO_4$ | Measured | 9 | 9 | 3 | 3 | 27 | 17–18 | – |
| $(NH_4)_2SO_4$ | Nominal | 9 | 9 | 3 | 3 | 21 | 17 | – |
| $Li_2SO_4$ | Measured | 9 | 9 | 3 | 3 | 20 | 17 | – |
| $Ag_2SO_4$ | Measured | 9 | 9 | 3 | 3 | 20 | 17 | – |
| $MgSO_4$ | Measured | 9 | 9 | 3 | 3 | 21 | 17 | – |
| $TiOSO_4$ | Measured | 6 | 6 | 2 | 3 | 18 | 15–17 | – |
| $VOSO_4$ | Measured | 9 | 9 | 3 | 3 | 21 | 17 | – |
| $MnSO_4$ | Measured | 9 | 9 | 3 | 3 | 21 | 17 | – |
| $FeSO_4$ | Measured | 9 | 9 | 3 | 2–4 | 20 | 17 | – |
| $CoSO_4$ | Measured | 12 | 12 | 4 | 3 | 20 | 17 | – |
| $NiSO_4$ | Measured | 9 | 9 | 3 | 3 | 21 | 17 | – |
| $CuSO_4$ | Measured | 9 | 9 | 3 | 3 | 20 | 17 | – |
| $ZnSO_4$ | Measured | 9 | 9 | 3 | 3 | 21 | 17 | – |
| $CdSO_4$ | Measured | 6 | 6 | 2 | 3 | 18 | 17 | – |
| $Al_2(SO_4)_3$ | Measured | 9 | 9 | 3 | 3 | 21 | 17 | – |
| $Cr_2(SO_4)_3$ | Measured | 6 | 6 | 2 | 3 | 18 | 17 | – |
| $Fe_2(SO_4)_3$ | Measured | 9 | 9 | 3 | 3 | 18 | 17 | – |
| $Ga_2(SO_4)_3$ | Measured | 12 | 12 | 4 | 3 | 30 | 17–18 | – |
| $Y_2(SO_4)_3$ | Measured | 6 | 6 | 2 | 3 | 18 | 17 | – |
| $In_2(SO_4)_3$ | Measured | 9 | 9 | 3 | 3 | 20 | 17 | – |
| $La_2(SO_4)_3$ | Measured | 6 | 6 | 2 | 3 | 18 | 17 | – |
| $Ce_2(SO_4)_3$ | Measured | 6 | 6 | 2 | 3 | 18 | 17 | – |
| $Pr_2(SO_4)_3$ | Measured | 9 | 9 | 3 | 3 | 20 | 16–17 | – |
| $Nd_2(SO_4)_3$ | Measured | 6 | 6 | 2 | 3 | 18 | 15–17 | – |
| $Sm_2(SO_4)_3$ | Measured | 6 | 6 | 2 | 3 | 18 | 17 | – |
| $Eu_2(SO_4)_3$ | Measured | 6 | 6 | 2 | 3 | 18 | 17 | – |
| $Gd_2(SO_4)_3$ | Measured | 6 | 6 | 2 | 3 | 18 | 17 | – |
| $Tb_2(SO_4)_3$ | Measured | 6 | 6 | 2 | 3 | 18 | 16–17 | – |
| $Dy_2(SO_4)_3$ | Measured | 6 | 6 | 2 | 3 | 18 | 17 | – |
| $Er_2(SO_4)_3$ | Measured | 6 | 6 | 2 | 3 | 18 | 16–17 | – |
| $Yb_2(SO_4)_3$ | Measured | 9 | 9 | 3 | 3 | 21 | 17 | – |
| $Zr(SO_4)_2$ | Measured | 6 | 6 | 2 | 3 | 18 | 16–17 | – |
| $Ce(SO_4)_2$ | Measured | 9 | 9 | 3 | 3 | 19 | 16–17 | – |

**Table S4. Microplate columns excluded by the photometric-range screen.** Each row is a series with at least one excluded microplate column (Text S2). Excluded gives the excluded columns out of all columns of the series, including untreated controls; Criterion gives how many were excluded because a well read at the reader's limit at or before the end of the $r_{\text{max}}$ window (upper limit) or because the first-reading abiotic $A_{380}$ exceeded 2.81 AU (nonlinear range). Lowest affected gives the lowest added-salt concentration with an excluded column, and Affected the number of nonzero concentrations with at least one excluded column; other columns at those concentrations were retained. Tables S6–S8 give the endpoints fitted without the excluded columns.

| **Salt** | **Excluded** | **Criterion** | **Lowest affected** | **Affected** |
| :--- | ---: | :--- | ---: | ---: |
| | (columns) | (columns) | (M) | (doses) |
| $FeCl_3$ | 9 of 72 | 9 nonlinear range | 0.094 | 3 of 21 |
| KI | 1 of 60 | 1 nonlinear range | 0.030 | 1 of 18 |
| $Na_2SO_3$ | 3 of 30 | 3 nonlinear range | 1.0 | 1 of 9 |
| $KIO_3$ | 3 of 30 | 3 upper limit | 0.033 | 1 of 9 |
| $Ag_2SO_4$ | 1 of 69 | 1 upper limit | $3.2 \times 10^{-8}$ | 1 of 20 |
| $TiOSO_4$ | 2 of 60 | 2 upper limit | $1.1 \times 10^{-7}$ | 2 of 18 |
| $CoSO_4$ | 1 of 72 | 1 upper limit | $1.0 \times 10^{-5}$ | 1 of 20 |
| $CuSO_4$ | 1 of 69 | 1 upper limit | 0.15 | 1 of 20 |
| $Fe_2(SO_4)_3$ | 8 of 69 | 2 upper limit, 6 nonlinear range | $9.9 \times 10^{-5}$ | 4 of 20 |
| $Yb_2(SO_4)_3$ | 1 of 72 | 1 upper limit | 0.040 | 1 of 21 |
| $Ce(SO_4)_2$ | 3 of 69 | 3 nonlinear range | 0.050 | 1 of 20 |

**Table S5. Inhibitory concentrations refitted from maximum-rate windows below the reader's compressed range.** Endpoints refitted after recomputing $r_{\max}$ without readings above 3.05 AU, the absorbance at which the modeled slope of the reader's response falls to one half (cutoff), and with the remaining readings also converted to absorbance without stray light (corrected; Text S2). Each row compares one definition with another for the endpoint $IC_x$ ($x = 20$, 50 or 80%). In range (both) counts the series with an in-range estimate under both definitions; Median ratio gives the median ratio of the two estimates with its 5th and 95th percentiles, and Lower/higher counts ratios below and above 1. Beyond 1.25-fold counts ratios below 0.8 or above 1.25. Outside interval counts refitted estimates outside the reported 95% whole-microplate bootstrap interval (Tables S6–S8), and Status changed counts endpoints of all series whose classification (in range, tested lower bound, or not determinable) changed. The photometric exclusions (Table S4), normalization to the untreated control of the same microplate, and four-parameter fits are those of the reported analysis; the bootstrap was not repeated.

| Comparison | $x$ | In range (both) | Median ratio (5th–95th) | Lower/ higher | Beyond 1.25-fold | Outside interval | Status changed |
|---|---|---|---|---|---|---|---|
| Cutoff vs reported | $IC_{20}$ | 39 | 0.98 (0.35–1.28) | 21/15 | 15 | 17 | 6 |
| | $IC_{50}$ | 37 | 0.97 (0.69–1.16) | 22/12 | 7 | 14 | 2 |
| | $IC_{80}$ | 36 | 0.99 (0.80–1.11) | 19/14 | 3 | 10 | 1 |
| Corrected vs reported | $IC_{20}$ | 39 | 0.98 (0.35–1.60) | 21/18 | 19 | 19 | 6 |
| | $IC_{50}$ | 37 | 0.99 (0.71–1.25) | 20/17 | 10 | 15 | 2 |
| | $IC_{80}$ | 36 | 0.99 (0.79–1.25) | 19/17 | 3 | 11 | 0 |
| Corrected vs cutoff | $IC_{20}$ | 39 | 1.01 (0.88–1.33) | 15/24 | 4 | – | – |
| | $IC_{50}$ | 37 | 1.00 (0.96–1.16) | 15/22 | 1 | – | – |
| | $IC_{80}$ | 36 | 1.00 (0.97–1.17) | 19/17 | 0 | – | – |

**Table S6. Dose-response fits and absolute inhibitory concentrations for anion comparisons.** The first column identifies the salt tested at initial pH 1.8. $n$ counts plate-level responses at nonzero concentrations. Top and Bottom are the fitted low- and high-dose plateaus of the maximum rate relative to the untreated control. The Hill coefficient $h$ gives the steepness of the dose response and $R^2$ is its coefficient of determination. Each $IC_x$ is the molarity of added anion calculated from the salt formula at an $x\%$ reduction from the untreated rate. Brackets give the 95% whole-microplate bootstrap confidence limits. The symbol $>$ marks a tested lower bound, $\infty$ an unbounded upper confidence limit, and n.q. an unavailable endpoint. Dashes mark unavailable fitted parameters.

| Salt | $n$ | Top (%) | Bottom (%) | $h$ | $R^2$ | $IC_{20}$ (M) | $IC_{50}$ (M) | $IC_{80}$ (M) |
|---|---|---|---|---|---|---|---|---|
| $Na_2SO_4$ | 63 | 103 | $4.74 \times 10^{-38}$ | 4.44 | 0.897 | $2.41 \times 10^{-1}$<br>$[2.25 \times 10^{-1}, 2.55 \times 10^{-1}]$ | $3.24 \times 10^{-1}$<br>$[3.15 \times 10^{-1}, 3.31 \times 10^{-1}]$ | $4.41 \times 10^{-1}$<br>$[4.32 \times 10^{-1}, 4.50 \times 10^{-1}]$ |
| $K_2SO_4$ | 81 | 102 | 88.2 | 10.0 | 0.143 | $> 3.06 \times 10^{-1}$ | $> 3.06 \times 10^{-1}$ | $> 3.06 \times 10^{-1}$ |
| KF | 54 | 96.3 | $2.21 \times 10^{-13}$ | 5.54 | 0.937 | $7.00 \times 10^{-4}$<br>$[4.85 \times 10^{-4}, 9.85 \times 10^{-4}]$ | $9.20 \times 10^{-4}$<br>$[6.79 \times 10^{-4}, 1.13 \times 10^{-3}]$ | $1.19 \times 10^{-3}$<br>$[8.96 \times 10^{-4}, 1.33 \times 10^{-3}]$ |
| NaCl | 54 | 109 | $1.92 \times 10^{-16}$ | 2.82 | 0.887 | $6.94 \times 10^{-2}$<br>$[4.01 \times 10^{-2}, 1.13 \times 10^{-1}]$ | $1.05 \times 10^{-1}$<br>$[6.45 \times 10^{-2}, 1.34 \times 10^{-1}]$ | $1.69 \times 10^{-1}$<br>$[8.31 \times 10^{-2}, 1.96 \times 10^{-1}]$ |
| $FeCl_3$ | 54 | 104 | $1.69 \times 10^{-25}$ | 2.32 | 0.977 | $1.80 \times 10^{-2}$<br>$[1.52 \times 10^{-2}, 2.18 \times 10^{-2}]$ | $3.15 \times 10^{-2}$<br>$[2.83 \times 10^{-2}, 3.50 \times 10^{-2}]$ | $5.66 \times 10^{-2}$<br>$[5.00 \times 10^{-2}, 6.48 \times 10^{-2}]$ |
| KBr | 87 | 109 | $4.40 \times 10^{-33}$ | 4.17 | 0.887 | $4.61 \times 10^{-2}$<br>$[4.15 \times 10^{-2}, 5.15 \times 10^{-2}]$ | $6.11 \times 10^{-2}$<br>$[5.76 \times 10^{-2}, 6.48 \times 10^{-2}]$ | $8.40 \times 10^{-2}$<br>$[7.98 \times 10^{-2}, 8.73 \times 10^{-2}]$ |
| KI | 36 | 94.6 | $5.50 \times 10^{-20}$ | 0.819 | 0.835 | $6.26 \times 10^{-7}$<br>$[1.06 \times 10^{-7}, 2.43 \times 10^{-6}]$ | $4.35 \times 10^{-6}$<br>$[1.44 \times 10^{-6}, 1.02 \times 10^{-5}]$ | $2.49 \times 10^{-5}$<br>$[1.24 \times 10^{-5}, 4.29 \times 10^{-5}]$ |
| $KNO_3$ | 63 | 102 | $1.32 \times 10^{-21}$ | 3.29 | 0.978 | $2.40 \times 10^{-2}$<br>$[2.17 \times 10^{-2}, 2.61 \times 10^{-2}]$ | $3.60 \times 10^{-2}$<br>$[3.44 \times 10^{-2}, 3.72 \times 10^{-2}]$ | $5.47 \times 10^{-2}$<br>$[4.99 \times 10^{-2}, 5.87 \times 10^{-2}]$ |
| $KH_2PO_4$ | 63 | 102 | $4.57 \times 10^{-15}$ | 1.02 | 0.915 | $7.88 \times 10^{-3}$<br>$[4.44 \times 10^{-3}, 1.65 \times 10^{-2}]$ | $2.93 \times 10^{-2}$<br>$[2.24 \times 10^{-2}, 4.09 \times 10^{-2}]$ | $1.13 \times 10^{-1}$<br>$[8.43 \times 10^{-2}, 1.46 \times 10^{-1}]$ |
| KSCN | 27 | 93.7 | 0.114 | 2.62 | 0.958 | $4.67 \times 10^{-5}$<br>$[4.65 \times 10^{-5}, 8.71 \times 10^{-5}]$ | $8.71 \times 10^{-5}$<br>$[5.59 \times 10^{-5}, 1.67 \times 10^{-4}]$ | $1.51 \times 10^{-4}$<br>$[6.46 \times 10^{-5}, 2.56 \times 10^{-4}]$ |
| $Na_2SO_3$ | 24 | 89.7 | 14.7 | 1.71 | 0.904 | $4.07 \times 10^{-3}$<br>$[6.18 \times 10^{-4}, 8.89 \times 10^{-3}]$ | $1.33 \times 10^{-2}$<br>$[7.12 \times 10^{-3}, 1.34 \times 10^{-2}]$ | $5.62 \times 10^{-2}$<br>$[1.87 \times 10^{-2}, \infty]$ |
| $Na_2CrO_4$ | 27 | 77.0 | 123 | 0.150 | 0.339 | $> 1.09 \times 10^{-3}$ | $> 1.09 \times 10^{-3}$ | $> 1.09 \times 10^{-3}$ |
| $K_2Cr_2O_7$ | 27 | 97.0 | 116 | 10.0 | 0.245 | $> 1.46 \times 10^{-3}$ | $> 1.46 \times 10^{-3}$ | $> 1.46 \times 10^{-3}$ |
| $KIO_3$ | 0 | – | – | – | – | n.q. | n.q. | n.q. |
| $Na_2SeO_3$ | 27 | 95.6 | 0.749 | 2.73 | 0.916 | $1.18 \times 10^{-5}$<br>$[9.67 \times 10^{-6}, 3.03 \times 10^{-5}]$ | $2.08 \times 10^{-5}$<br>$[1.36 \times 10^{-5}, 3.66 \times 10^{-5}]$ | $3.54 \times 10^{-5}$<br>$[1.70 \times 10^{-5}, 5.40 \times 10^{-5}]$ |
| $Na_2MoO_4$ | 27 | 89.7 | $4.92 \times 10^{-21}$ | 4.26 | 0.960 | $4.51 \times 10^{-5}$<br>$[2.71 \times 10^{-5}, 9.11 \times 10^{-5}]$ | $7.01 \times 10^{-5}$<br>$[4.22 \times 10^{-5}, 1.07 \times 10^{-4}]$ | $9.92 \times 10^{-5}$<br>$[4.90 \times 10^{-5}, 1.24 \times 10^{-4}]$ |
| $Na_2WO_4$ | 27 | 93.2 | 0.239 | 4.38 | 0.921 | $5.85 \times 10^{-6}$<br>$[3.40 \times 10^{-6}, 1.07 \times 10^{-5}]$ | $8.53 \times 10^{-6}$<br>$[4.15 \times 10^{-6}, 1.30 \times 10^{-5}]$ | $1.19 \times 10^{-5}$<br>$[4.98 \times 10^{-6}, 1.58 \times 10^{-5}]$ |
| $KReO_4$ | 27 | 90.0 | $1.07 \times 10^{-18}$ | 0.426 | 0.808 | $1.71 \times 10^{-8}$<br>$[4.06 \times 10^{-10}, 1.19 \times 10^{-6}]$ | $1.33 \times 10^{-6}$<br>$[1.27 \times 10^{-8}, 1.33 \times 10^{-5}]$ | $4.24 \times 10^{-5}$<br>$[1.96 \times 10^{-7}, 1.35 \times 10^{-4}]$ |
| KCl | 81 | 106 | $1.30 \times 10^{-14}$ | 2.98 | 0.892 | $7.28 \times 10^{-2}$<br>$[6.11 \times 10^{-2}, 9.28 \times 10^{-2}]$ | $1.10 \times 10^{-1}$<br>$[8.84 \times 10^{-2}, 1.24 \times 10^{-1}]$ | $1.73 \times 10^{-1}$<br>$[1.15 \times 10^{-1}, 1.82 \times 10^{-1}]$ |

**Table S7. Dose-response fits and absolute inhibitory concentrations for the potassium chloride pH series.** The first column identifies the pH of the potassium chloride series. $n$ counts plate-level responses at nonzero concentrations. Top and Bottom are the fitted low- and high-dose plateaus of the maximum rate relative to the untreated control. The Hill coefficient $h$ gives the steepness of the dose response and $R^2$ is its coefficient of determination. Each $IC_x$ is the molarity of added chloride calculated from the salt formula at an $x\%$ reduction from the untreated rate. Brackets give the 95% whole-microplate bootstrap confidence limits. The symbol $>$ marks a tested lower bound, $\infty$ an unbounded upper confidence limit, and n.q. an unavailable endpoint. Dashes mark unavailable fitted parameters.

| Initial pH | $n$ | Top<br>(%) | Bottom<br>(%) | $h$ | $R^2$ | $IC_{20}$<br>(M) | $IC_{50}$<br>(M) | $IC_{80}$<br>(M) |
|---|---|---|---|---|---|---|---|---|
| 1.8 | 81 | 106 | $1.30 \times 10^{-14}$ | 2.98 | 0.892 | $7.28 \times 10^{-2}$<br>$[6.11 \times 10^{-2}, 9.28 \times 10^{-2}]$ | $1.10 \times 10^{-1}$<br>$[8.84 \times 10^{-2}, 1.24 \times 10^{-1}]$ | $1.73 \times 10^{-1}$<br>$[1.15 \times 10^{-1}, 1.82 \times 10^{-1}]$ |
| 1.4 | 27 | 101 | 0.112 | 2.98 | 0.994 | $1.30 \times 10^{-2}$<br>$[1.13 \times 10^{-2}, 1.79 \times 10^{-2}]$ | $2.05 \times 10^{-2}$<br>$[1.79 \times 10^{-2}, 2.83 \times 10^{-2}]$ | $3.26 \times 10^{-2}$<br>$[2.75 \times 10^{-2}, 4.36 \times 10^{-2}]$ |
| 1.2 | 27 | 99.4 | 0.187 | 3.03 | 0.989 | $1.34 \times 10^{-2}$<br>$[9.08 \times 10^{-3}, 1.67 \times 10^{-2}]$ | $2.14 \times 10^{-2}$<br>$[1.81 \times 10^{-2}, 2.38 \times 10^{-2}]$ | $3.38 \times 10^{-2}$<br>$[3.03 \times 10^{-2}, 3.44 \times 10^{-2}]$ |
| 1.0 | 0 | – | – | – | – | n.q. | n.q. | n.q. |

**Table S8. Dose-response fits and absolute inhibitory concentrations for cation comparisons.** The first column identifies the salt tested at initial pH 1.8. $n$ counts plate-level responses at nonzero concentrations. Top and Bottom are the fitted low- and high-dose plateaus of the maximum rate relative to the untreated control. The Hill coefficient $h$ gives the steepness of the dose response and $R^2$ is its coefficient of determination. Each $IC_x$ is the molarity of added cation calculated from the salt formula at an $x\%$ reduction from the untreated rate. Brackets give the 95% whole-microplate bootstrap confidence limits. The symbol $>$ marks a tested lower bound, $\infty$ an unbounded upper confidence limit, and n.q. an unavailable endpoint. Dashes mark unavailable fitted parameters.

| **Salt** | $n$ | **Top** (%) | **Bottom** (%) | $h$ | $R^2$ | $IC_{20}$ (M) | $IC_{50}$ (M) | $IC_{80}$ (M) |
|---|---|---|---|---|---|---|---|---|
| $Na_2SO_4$ | 63 | 103 | $4.74 \times 10^{-38}$ | 4.44 | 0.897 | $4.81 \times 10^{-1}$<br>$[4.50 \times 10^{-1}, 5.09 \times 10^{-1}]$ | $6.47 \times 10^{-1}$<br>$[6.30 \times 10^{-1}, 6.62 \times 10^{-1}]$ | $8.81 \times 10^{-1}$<br>$[8.64 \times 10^{-1}, 9.01 \times 10^{-1}]$ |
| $K_2SO_4$ | 81 | 102 | 88.2 | 10.0 | 0.143 | $> 6.12 \times 10^{-1}$ | $> 6.12 \times 10^{-1}$ | $> 6.12 \times 10^{-1}$ |
| $(NH_4)_2SO_4$ | 63 | 97.0 | $1.27 \times 10^{-31}$ | 4.29 | 0.884 | $4.37 \times 10^{-1}$<br>$[3.86 \times 10^{-1}, 4.87 \times 10^{-1}]$ | $6.18 \times 10^{-1}$<br>$[5.90 \times 10^{-1}, 6.43 \times 10^{-1}]$ | $8.59 \times 10^{-1}$<br>$[8.26 \times 10^{-1}, 8.86 \times 10^{-1}]$ |
| $Li_2SO_4$ | 60 | 116 | $4.86 \times 10^{-21}$ | 10.0 | 0.755 | $5.25 \times 10^{-1}$<br>$[4.02 \times 10^{-1}, 5.51 \times 10^{-1}]$ | $5.85 \times 10^{-1}$<br>$[5.48 \times 10^{-1}, 6.18 \times 10^{-1}]$ | $6.66 \times 10^{-1}$<br>$[6.54 \times 10^{-1}, 8.45 \times 10^{-1}]$ |
| $Ag_2SO_4$ | 59 | 103 | 0.620 | 4.46 | 0.991 | $9.59 \times 10^{-8}$<br>$[7.34 \times 10^{-8}, 1.14 \times 10^{-7}]$ | $1.29 \times 10^{-7}$<br>$[1.16 \times 10^{-7}, 1.34 \times 10^{-7}]$ | $1.76 \times 10^{-7}$<br>$[1.56 \times 10^{-7}, 1.94 \times 10^{-7}]$ |
| $MgSO_4$ | 63 | 95.5 | $5.03 \times 10^{-22}$ | 6.52 | 0.774 | $4.39 \times 10^{-1}$<br>$[3.58 \times 10^{-1}, 4.56 \times 10^{-1}]$ | $5.57 \times 10^{-1}$<br>$[4.94 \times 10^{-1}, 5.66 \times 10^{-1}]$ | $6.93 \times 10^{-1}$<br>$[5.69 \times 10^{-1}, 8.03 \times 10^{-1}]$ |
| $TiOSO_4$ | 52 | 102 | $1.49 \times 10^{-18}$ | 0.986 | 0.939 | $3.22 \times 10^{-3}$<br>$[1.28 \times 10^{-3}, 5.85 \times 10^{-3}]$ | $1.24 \times 10^{-2}$<br>$[8.53 \times 10^{-3}, 1.63 \times 10^{-2}]$ | $4.96 \times 10^{-2}$<br>$[3.94 \times 10^{-2}, 6.08 \times 10^{-2}]$ |
| $VOSO_4$ | 63 | 105 | $3.66 \times 10^{-20}$ | 2.59 | 0.893 | $2.51 \times 10^{-1}$<br>$[2.14 \times 10^{-1}, 2.86 \times 10^{-1}]$ | $4.08 \times 10^{-1}$<br>$[3.60 \times 10^{-1}, 4.49 \times 10^{-1}]$ | $6.86 \times 10^{-1}$<br>$[6.41 \times 10^{-1}, 7.23 \times 10^{-1}]$ |
| $MnSO_4$ | 63 | 101 | $3.54 \times 10^{-30}$ | 3.32 | 0.876 | $3.27 \times 10^{-1}$<br>$[3.05 \times 10^{-1}, 3.54 \times 10^{-1}]$ | $4.92 \times 10^{-1}$<br>$[4.75 \times 10^{-1}, 5.08 \times 10^{-1}]$ | $7.45 \times 10^{-1}$<br>$[7.10 \times 10^{-1}, 7.67 \times 10^{-1}]$ |
| $FeSO_4$ | 60 | 100 | $3.63 \times 10^{-19}$ | 2.36 | 0.931 | $1.16 \times 10^{-1}$<br>$[9.55 \times 10^{-2}, 1.46 \times 10^{-1}]$ | $2.08 \times 10^{-1}$<br>$[1.88 \times 10^{-1}, 2.34 \times 10^{-1}]$ | $3.74 \times 10^{-1}$ (ext.)<br>$[3.22 \times 10^{-1}, \infty]$ |
| $CoSO_4$ | 59 | 106 | $9.05 \times 10^{-16}$ | 1.73 | 0.940 | $3.27 \times 10^{-2}$<br>$[2.42 \times 10^{-2}, 4.62 \times 10^{-2}]$ | $6.73 \times 10^{-2}$<br>$[5.19 \times 10^{-2}, 8.84 \times 10^{-2}]$ | $1.47 \times 10^{-1}$<br>$[9.30 \times 10^{-2}, 1.99 \times 10^{-1}]$ |
| $NiSO_4$ | 63 | 99.0 | $1.10 \times 10^{-22}$ | 2.40 | 0.838 | $2.25 \times 10^{-1}$<br>$[1.86 \times 10^{-1}, 2.68 \times 10^{-1}]$ | $4.06 \times 10^{-1}$<br>$[3.71 \times 10^{-1}, 4.33 \times 10^{-1}]$ | $7.27 \times 10^{-1}$<br>$[6.77 \times 10^{-1}, 7.72 \times 10^{-1}]$ |
| $CuSO_4$ | 59 | 99.4 | $1.76 \times 10^{-14}$ | 5.42 | 0.942 | $1.45 \times 10^{-1}$<br>$[1.30 \times 10^{-1}, 1.69 \times 10^{-1}]$ | $1.87 \times 10^{-1}$<br>$[1.78 \times 10^{-1}, 1.99 \times 10^{-1}]$ | $2.42 \times 10^{-1}$<br>$[2.27 \times 10^{-1}, 2.53 \times 10^{-1}]$ |
| $ZnSO_4$ | 63 | 104 | $2.26 \times 10^{-31}$ | 3.94 | 0.875 | $4.14 \times 10^{-1}$<br>$[3.55 \times 10^{-1}, 4.92 \times 10^{-1}]$ | $5.74 \times 10^{-1}$<br>$[5.31 \times 10^{-1}, 6.12 \times 10^{-1}]$ | $8.11 \times 10^{-1}$<br>$[7.70 \times 10^{-1}, 8.35 \times 10^{-1}]$ |
| $CdSO_4$ | 54 | 96.3 | $9.64 \times 10^{-30}$ | 1.88 | 0.954 | $3.84 \times 10^{-2}$<br>$[2.36 \times 10^{-2}, 5.37 \times 10^{-2}]$ | $8.59 \times 10^{-2}$<br>$[7.22 \times 10^{-2}, 9.62 \times 10^{-2}]$ | $1.82 \times 10^{-1}$<br>$[1.67 \times 10^{-1}, 1.93 \times 10^{-1}]$ |
| $Al_2(SO_4)_3$ | 63 | 103 | 70.3 | 1.94 | 0.431 | $4.10 \times 10^{-1}$<br>$[2.22 \times 10^{-1}, \infty]$ | $> 9.52 \times 10^{-1}$ | $> 9.52 \times 10^{-1}$ |
| $Cr_2(SO_4)_3$ | 54 | 104 | 0.192 | 10.0 | 0.703 | $9.07 \times 10^{-2}$<br>$[4.45 \times 10^{-2}, 9.31 \times 10^{-2}]$ | $1.03 \times 10^{-1}$<br>$[9.81 \times 10^{-2}, 1.12 \times 10^{-1}]$ | $1.18 \times 10^{-1}$<br>$[1.16 \times 10^{-1}, 2.02 \times 10^{-1}]$ |
| $Fe_2(SO_4)_3$ | 52 | 104 | $1.07 \times 10^{-19}$ | 1.55 | 0.962 | $8.67 \times 10^{-3}$<br>$[7.84 \times 10^{-3}, 9.53 \times 10^{-3}]$ | $1.99 \times 10^{-2}$<br>$[1.88 \times 10^{-2}, 2.09 \times 10^{-2}]$ | $4.77 \times 10^{-2}$<br>$[4.50 \times 10^{-2}, 5.06 \times 10^{-2}]$ |

*Continued on next page*

*Table S8 continued*

| **Salt** | ***n*** | **Top** (%) | **Bottom** (%) | ***h*** | $R^2$ | $IC_{20}$ (M) | $IC_{50}$ (M) | $IC_{80}$ (M) |
|---|---|---|---|---|---|---|---|---|
| $Ga_2(SO_4)_3$ | 90 | 107 | $3.90 \times 10^{-22}$ | 1.22 | 0.922 | $6.10 \times 10^{-2}$<br>$[5.19 \times 10^{-2}, 7.24 \times 10^{-2}]$ | $1.65 \times 10^{-1}$<br>$[1.50 \times 10^{-1}, 1.81 \times 10^{-1}]$ | $4.95 \times 10^{-1}$<br>$[4.38 \times 10^{-1}, 5.71 \times 10^{-1}]$ |
| $Y_2(SO_4)_3$ | 54 | 105 | 66.0 | 10.0 | 0.727 | $5.78 \times 10^{-2}$<br>$[5.17 \times 10^{-2}, 6.26 \times 10^{-2}]$ | $> 9.78 \times 10^{-2}$ | $> 9.78 \times 10^{-2}$ |
| $In_2(SO_4)_3$ | 60 | 102 | $8.42 \times 10^{-18}$ | 1.81 | 0.973 | $7.00 \times 10^{-3}$<br>$[4.45 \times 10^{-3}, 1.18 \times 10^{-2}]$ | $1.45 \times 10^{-2}$<br>$[1.14 \times 10^{-2}, 1.78 \times 10^{-2}]$ | $3.09 \times 10^{-2}$<br>$[2.70 \times 10^{-2}, 3.33 \times 10^{-2}]$ |
| $La_2(SO_4)_3$ | 54 | 107 | 89.8 | 8.29 | 0.0497 | $> 2.98 \times 10^{-2}$ | $> 2.98 \times 10^{-2}$ | $> 2.98 \times 10^{-2}$ |
| $Ce_2(SO_4)_3$ | 54 | 104 | 84.8 | 10.0 | 0.309 | $> 1.38 \times 10^{-1}$ | $> 1.38 \times 10^{-1}$ | $> 1.38 \times 10^{-1}$ |
| $Pr_2(SO_4)_3$ | 60 | 103 | $8.64 \times 10^{-16}$ | 2.51 | 0.911 | $2.25 \times 10^{-2}$<br>$[1.90 \times 10^{-2}, 2.48 \times 10^{-2}]$ | $3.77 \times 10^{-2}$<br>$[3.50 \times 10^{-2}, 4.04 \times 10^{-2}]$ | $6.49 \times 10^{-2}$<br>$[6.03 \times 10^{-2}, 6.90 \times 10^{-2}]$ |
| $Nd_2(SO_4)_3$ | 54 | 102 | 89.0 | 9.93 | 0.0992 | $> 4.08 \times 10^{-2}$ | $> 4.08 \times 10^{-2}$ | $> 4.08 \times 10^{-2}$ |
| $Sm_2(SO_4)_3$ | 54 | 96.4 | 106 | 0.554 | 0.143 | $> 2.94 \times 10^{-2}$ | $> 2.94 \times 10^{-2}$ | $> 2.94 \times 10^{-2}$ |
| $Eu_2(SO_4)_3$ | 54 | 105 | 43.2 | 8.13 | 0.0573 | $3.42 \times 10^{-2}$ (ext.)<br>$[3.07 \times 10^{-2}, \infty]$ | $> 2.94 \times 10^{-2}$ | $> 2.94 \times 10^{-2}$ |
| $Gd_2(SO_4)_3$ | 54 | 92.7 | 106 | 0.100 | 0.0698 | $> 3.46 \times 10^{-2}$ | $> 3.46 \times 10^{-2}$ | $> 3.46 \times 10^{-2}$ |
| $Tb_2(SO_4)_3$ | 54 | 101 | 110 | 0.807 | 0.0523 | $> 3.30 \times 10^{-2}$ | $> 3.30 \times 10^{-2}$ | $> 3.30 \times 10^{-2}$ |
| $Dy_2(SO_4)_3$ | 54 | 106 | 91.0 | 10.0 | 0.217 | $> 4.66 \times 10^{-2}$ | $> 4.66 \times 10^{-2}$ | $> 4.66 \times 10^{-2}$ |
| $Er_2(SO_4)_3$ | 54 | 101 | 45.9 | 3.51 | 0.851 | $4.61 \times 10^{-2}$<br>$[3.41 \times 10^{-2}, 5.68 \times 10^{-2}]$ | $1.09 \times 10^{-1}$<br>$[8.05 \times 10^{-2}, \infty]$ | $> 1.20 \times 10^{-1}$ |
| $Yb_2(SO_4)_3$ | 62 | 104 | $3.45 \times 10^{-22}$ | 1.27 | 0.966 | $1.61 \times 10^{-2}$<br>$[1.09 \times 10^{-2}, 2.17 \times 10^{-2}]$ | $4.41 \times 10^{-2}$<br>$[3.48 \times 10^{-2}, 5.22 \times 10^{-2}]$ | $1.29 \times 10^{-1}$<br>$[1.13 \times 10^{-1}, 1.41 \times 10^{-1}]$ |
| $Zr(SO_4)_2$ | 54 | 99.0 | 0.294 | 2.60 | 0.936 | $2.22 \times 10^{-3}$<br>$[1.05 \times 10^{-3}, 3.00 \times 10^{-3}]$ | $3.83 \times 10^{-3}$<br>$[2.79 \times 10^{-3}, 4.10 \times 10^{-3}]$ | $6.56 \times 10^{-3}$<br>$[5.27 \times 10^{-3}, 8.70 \times 10^{-3}]$ |
| $Ce(SO_4)_2$ | 57 | 105 | 87.1 | 2.01 | 0.229 | $> 3.00 \times 10^{-2}$ | $> 3.00 \times 10^{-2}$ | $> 3.00 \times 10^{-2}$ |

**Table S9. Selected cation descriptors and their retained ranges.** Elemental Pauling electronegativity ($\chi$), six-coordinate ionic radius ($r$), and formal charge ($z$) are the inputs for the adapted covalent index ($\chi^2 r$), signed ionic potential ($z/r$), and electrostatic term ($z^2/r$). Pearson hardness ($\eta_{\mathrm{P}}$) uses consecutive ground-state ionization energies. Where the primary report of an ionization energy could not be located, the evaluated compilation is cited. $\eta_{\mathrm{A}}$ is the polarizability-based hardness, and G marks the eight values digitized from a published figure. The gadolinium range spans two calculated values from one study. Pearson–Mawby softness ($\sigma_p$) was taken from the primary tabulation for 14 cations. Where the selected value is a dash, the range beneath it comes from other sources and was used only in sensitivity fits. First mononuclear hydrolysis constants ($\mathrm{p}K_1$) refer to 25 $^\circ$C and zero ionic strength. The copper range spans two activity corrections from one study. The gallium range includes a calculated value. Model comparisons on matched cations used only experimentally determined constants. Brackets give retained ranges, including comparable coordination and spin for $r$. Values without a range were held fixed. For reciprocal hardness, the limits of each range were inverted and reordered. Dashes denote unavailable values. Header citations give the sources of all values and ranges in each column.

| **Cation** | $\boldsymbol{\chi}$[15,26]<br>(Pauling) | $\boldsymbol{r}$[16,27]<br>(Å) | $\boldsymbol{\chi^2 r}$<br>(Å) | $\boldsymbol{z/r}$<br>($Å^{-1}$) | $\boldsymbol{z^2/r}$<br>($Å^{-1}$) | $\boldsymbol{\eta_P}$[17,28–67]<br>(eV) | $\boldsymbol{\eta_A}$[18]<br>(eV) | $\boldsymbol{\sigma_p}$[12,13,68–70] | **p**$\boldsymbol{K_1}$[71–94] |
|---|---|---|---|---|---|---|---|---|---|
| $Li^{+}$ | 0.98<br>[0.98, 1] | 0.76<br>[0.68, 0.76] | 0.7299<br>[0.65307, 0.76] | 1.3158<br>[1.3158, 1.4706] | 1.3158<br>[1.3158, 1.4706] | 35.124 | 84.57 | 0.247 | 14.01<br>[14.01, 14.08] |
| $Na^{+}$ | 0.93<br>[0.9, 0.93] | 1.02<br>[0.97, 1.02] | 0.8822<br>[0.7857, 0.8822] | 0.98039<br>[0.98039, 1.0309] | 0.98039<br>[0.98039, 1.0309] | 21.074 | 24.63 | 0.211 | – |
| $K^{+}$ | 0.82<br>[0.8, 0.82] | 1.38<br>[1.33, 1.38] | 0.92791<br>[0.8512, 0.92791] | 0.72464<br>[0.72464, 0.75188] | 0.72464<br>[0.72464, 0.75188] | 13.642 | 10.45 | 0.232 | – |
| $Ag^{+}$ | 1.93<br>[1.9, 1.93] | 1.15<br>[1.15, 1.26] | 4.2836<br>[4.1515, 4.6934] | 0.86957<br>[0.79365, 0.86957] | 0.86957<br>[0.79365, 0.86957] | 6.9541 | 4.15 | 0.074 | – |
| $Mg^{2+}$ | 1.31<br>[1.2, 1.31] | 0.72<br>[0.66, 0.72] | 1.2356<br>[0.9504, 1.2356] | 2.7778<br>[2.7778, 3.0303] | 5.5556<br>[5.5556, 6.0606] | 32.554 | 37.77 | 0.167 | 11.68 |
| $Mn^{2+}$ | 1.55<br>[1.5, 1.55] | 0.83 | 1.9941<br>[1.8675, 1.9941] | 2.4096 | 4.8193 | 9.014 | 8.38 | 0.125 | 10.59 |
| $Fe^{2+}$ | 1.83<br>[1.8, 1.83] | 0.78 | 2.6121<br>[2.5272, 2.6121] | 2.5641 | 5.1282 | 7.2259 | 8.88 | – | 9.2<br>[7.93, 9.2] |
| $Co^{2+}$ | 1.88<br>[1.8, 1.88] | 0.745 | 2.6331<br>[2.4138, 2.6331] | 2.6846 | 5.3691 | 8.2078 | 7.7 | 0.13 | – |
| $Ni^{2+}$ | 1.91<br>[1.8, 1.91] | 0.69 | 2.5172<br>[2.2356, 2.5172] | 2.8986 | 5.7971 | 8.5091 | 7.67 | 0.126 | 9.86 |
| $Cu^{2+}$ | 1.9 | 0.73<br>[0.72, 0.73] | 2.6353<br>[2.5992, 2.6353] | 2.7397<br>[2.7397, 2.7778] | 5.4795<br>[5.4795, 5.5556] | 8.2743 | 7.19 | 0.104 | 7.93<br>[7.93, 7.99] |
| $Zn^{2+}$ | 1.65<br>[1.6, 1.65] | 0.74 | 2.0147<br>[1.8944, 2.0147] | 2.7027 | 5.4054 | 10.879 | 7.72 | 0.115 | 8.96 |
| $Cd^{2+}$ | 1.69<br>[1.69, 1.7] | 0.95<br>[0.95, 0.97] | 2.7133<br>[2.7133, 2.8033] | 2.1053<br>[2.0619, 2.1053] | 4.2105<br>[4.1237, 4.2105] | 10.28 | 6.83 | 0.081 | – |
| $Al^{3+}$ | 1.61<br>[1.5, 1.61] | 0.535<br>[0.51, 0.535] | 1.3868<br>[1.1475, 1.3868] | 5.6075<br>[5.6075, 5.8824] | 16.822<br>[16.822, 17.647] | 45.772 | 60.01 | – | 4.95<br>[4.95, 5.05] |
| $Cr^{3+}$ | 1.66<br>[1.6, 1.66] | 0.615<br>[0.615, 0.63] | 1.6947<br>[1.5744, 1.736] | 4.878<br>[4.7619, 4.878] | 14.634<br>[14.286, 14.634] | 9.1005 | 15.23 | 0.107 | 3.66<br>[3.66, 3.95] |
| $Fe^{3+}$ | 1.83<br>[1.8, 1.83] | 0.645 | 2.16<br>[2.0898, 2.16] | 4.6512 | 13.953 | 12.129 | 14.52 | 0.103<br>[0.097, 0.103] | 2.19<br>[2.172, 2.194] |
| $Ga^{3+}$ | 1.81<br>[1.6, 1.81] | 0.62 | 2.0312<br>[1.5872, 2.0312] | 4.8387 | 14.516 | 16.258 | 12.86 | –<br>[0.099, 0.267] | 2.56<br>[2.56, 3.46] |
| $Y^{3+}$ | 1.22<br>[1.2, 1.22] | 0.9<br>[0.9, 0.92] | 1.3396<br>[1.296, 1.3693] | 3.3333<br>[3.2609, 3.3333] | 10<br>[9.7826, 10] | 20.041 | 9.3 | – | 7.8 |
| | | | | | | [4.62, 6.32] | | | [3.09, 3.43] |
| $In^{3+}$ | 1.78<br>[1.7, 1.78] | 0.8<br>[0.8, 0.81] | 2.5347<br>[2.312, 2.5664] | 3.75<br>[3.7037, 3.75] | 11.25<br>[11.111, 11.25] | 13.703 | 9.75 | –<br>[0.1, 0.213] | – |
| $La^{3+}$ | 1.1 | 1.032<br>[1.032, 1.14] | 1.2487<br>[1.2487, 1.3794] | 2.907<br>[2.6316, 2.907] | 8.7209<br>[7.8947, 8.7209] | 15.386<br>[15.386, 15.595] | 11.14 | 0.171 | 8.81 |
| $Ce^{3+}$ | 1.12 | 1.01<br>[1.01, 1.07] | 1.2669<br>[1.2669, 1.3422] | 2.9703<br>[2.8037, 2.9703] | 8.9109<br>[8.4112, 8.9109] | 8.3543<br>[7.99, 8.3543] | 11.08[G] | – | 8.34 |
| $Pr^{3+}$ | 1.13 | 0.99<br>[0.99, 1.06] | 1.2641<br>[1.2641, 1.3535] | 3.0303<br>[2.8302, 3.0303] | 9.0909<br>[8.4906, 9.0909] | 8.6787<br>[8.6787, 8.75] | 11.26[G] | – | 8.32 |
| $Nd^{3+}$ | 1.14 | 0.983<br>[0.983, 1.04] | 1.2775<br>[1.2775, 1.3516] | 3.0519<br>[2.8846, 3.0519] | 9.1556<br>[8.6538, 9.1556] | 9.255<br>[9.255, 9.36] | 11.04[G] | – | 8.18 |
| $Sm^{3+}$ | 1.17 | 0.958<br>[0.958, 1] | 1.3114<br>[1.3114, 1.3689] | 3.1315<br>[3, 3.1315] | 9.3946<br>[9, 9.3946] | 9.045<br>[9.02, 9.1] | 11.31[G] | – | 7.84 |
| $Eu^{3+}$ | 1.2 | 0.947<br>[0.947, 0.98] | 1.3637<br>[1.3637, 1.4112] | 3.1679<br>[3.0612, 3.1679] | 9.5037<br>[9.1837, 9.5037] | 9.05<br>[9.05, 9.27] | 11.09 | – | 7.76 |
| $Gd^{3+}$ | 1.2 | 0.938<br>[0.938, 0.97] | 1.3507<br>[1.3507, 1.3968] | 3.1983<br>[3.0928, 3.1983] | 9.5949<br>[9.2784, 9.5949] | 11.95<br>[11.945, 12.09] | 10.55<br>[10.55, 11.12] | – | 7.83 |
| $Tb^{3+}$ | 1.1 | 0.923<br>[0.923, 0.93] | 1.1168<br>[1.1168, 1.1253] | 3.2503<br>[3.2258, 3.2503] | 9.7508<br>[9.6774, 9.7508] | 8.755<br>[8.755, 8.865] | 11.37[G] | – | 7.64 |
| $Dy^{3+}$ | 1.22 | 0.912<br>[0.912, 0.92] | 1.3574<br>[1.3574, 1.3693] | 3.2895<br>[3.2609, 3.2895] | 9.8684<br>[9.7826, 9.8684] | 9.17<br>[9.17, 9.275] | 10.99[G] | – | 7.59<br>[7.5, 7.59] |
| $Er^{3+}$ | 1.24 | 0.89 | 1.3685 | 3.3708 | 10.112 | 9.86<br>[9.86, 10.07] | 10.93[G] | – | 7.52 |
| $Yb^{3+}$ | 1.1 | 0.868<br>[0.86, 0.868] | 1.0503<br>[1.0406, 1.0503] | 3.4562<br>[3.4562, 3.4884] | 10.369<br>[10.369, 10.465] | 9.2785<br>[9.2785, 9.48] | 10.82[G] | – | 7.24 |
| $Zr^{4+}$ | 1.33<br>[1.33, 1.4] | 0.72<br>[0.72, 0.79] | 1.2736<br>[1.2736, 1.5484] | 5.5556<br>[5.0633, 5.5556] | 22.222<br>[20.253, 22.222] | 22.965 | 10.93 | – | – |
| $Ce^{4+}$ | 1.12 | 0.87 | 1.0913 | 4.5977 | 18.391 | 14.322<br>[17.47, 17.53] | 10.89 | – | –<br>[0.25, 0.26] |

**Table S10. Selected anion descriptors, retained ranges, and crystal-derived volumes.** Each row gives the elemental Pauling electronegativity ($\chi$) and six-coordinate ionic radius ($r$) where applicable. The adapted covalent index ($\chi^2 r$), signed ionic potential ($z/r$), and electrostatic term ($z^2/r$) are calculated from $\chi$, $r$, and formal charge $z$. Combined-ion fits used $|z/r|$ with its limits ordered by magnitude. The Pearson hardness proxy ($\eta_P$) uses the ionization energy and electron affinity of the neutral parent. The starred iodate value was calculated from a computed ionization potential of 12.1 eV and a measured electron affinity of 4.70 eV for the neutral iodate radical and was not used in fits. Where the primary report of an ionization energy or electron affinity could not be located, the evaluated compilation is cited. $\eta_A$ is polarizability-based hardness. Brackets beneath a selected value give the retained range. Single values were held fixed. Effective anion volume ($V$) is the crystal formula-unit volume after subtracting assigned cation volumes. Its source-reported uncertainty, when available, follows ± beneath $V$. In the last two columns (potassium and sodium salt series), I denotes an in-range endpoint and B a tested lower bound. Volume fits required both $V$ and one of these endpoints (Table S24). A dash identifies an unavailable value or series. Header citations give the sources of all values and ranges in each column.

| Anion | $\chi$[26,95]<br>(Pauling) | $r$[16,96]<br>(Å) | $\chi^2 r$<br>(Å) | $z/r$<br>($Å^{-1}$) | $z^2/r$<br>($Å^{-1}$) | $\eta_P$[17,97–116]<br>(eV) | $\eta_A$[18]<br>(eV) | $V$[21]<br>($nm^3$) | $K^+$ | $Na^+$ |
|---|---|---|---|---|---|---|---|---|---|---|
| $F^-$ | 3.98<br>[3.98, 4] | 1.33 | 21.068<br>[21.068, 21.28] | -0.75188 | 0.75188 | 7.0108 | 3.3 | 0.025<br>±0.010 | I | – |
| $Cl^-$ | 3.16<br>[3, 3.16] | 1.81<br>[1.81, 1.82] | 18.074<br>[16.29, 18.174] | -0.55249<br>[-0.55249, -0.54945] | 0.55249<br>[0.54945, 0.55249] | 4.6775<br>[4.6775, 4.6786] | 3.2 | 0.047<br>±0.013 | I | I |
| $Br^-$ | 2.96<br>[2.8, 2.96] | 1.96<br>[1.96, 1.97] | 17.173<br>[15.366, 17.26] | -0.5102<br>[-0.5102, -0.50761] | 0.5102<br>[0.50761, 0.5102] | 4.2251<br>[4.2235, 4.2251] | 2.93 | 0.056<br>±0.014 | I | – |
| $I^-$ | 2.66<br>[2.5, 2.66] | 2.2<br>[2.2, 2.212] | 15.566<br>[13.75, 15.651] | -0.45455<br>[-0.45455, -0.45208] | 0.45455<br>[0.45208, 0.45455] | 3.6961<br>[3.6855, 3.6961] | 2.68 | 0.072<br>±0.016 | I | – |
| $NO_3^-$ | – | – | – | – | – | 4.3205<br>[4.3165, 4.3205] | – | 0.064<br>±0.011 | I | – |
| $SCN^-$ | – | – | – | – | – | 3.576 | – | 0.071<br>±0.003 | I | – |
| $IO_3^{-*}$ | – | – | – | – | – | ~3.7 | – | 0.075<br>±0.006 | – | – |
| $ReO_4^-$ | – | – | – | – | – | – | – | 0.086<br>±0.013 | I | – |
| $H_2PO_4^-$ | – | – | – | – | – | – | – | – | I | – |
| $Cr_2O_7^{2-}$ | – | – | – | – | – | – | – | 0.167<br>±0.004 | B | – |
| $CrO_4^{2-}$ | – | – | – | – | – | – | – | 0.097<br>±0.009 | – | B |
| $MoO_4^{2-}$ | – | – | – | – | – | – | – | 0.088<br>±0.001 | – | I |
| $WO_4^{2-}$ | – | – | – | – | – | – | – | 0.088<br>±0.003 | – | I |
| $SO_3^{2-}$ | – | – | – | – | – | – | – | 0.071 | – | I |
| $SO_4^{2-}$ | – | – | – | – | – | – | – | 0.091<br>±0.013 | B | I |
| $SeO_3^{2-}$ | – | – | – | – | – | – | – | – | – | I |

336

**Table S11. Additional cation descriptors used in the expanded screen.** Each row gives the values used in the expanded descriptor screen (Tables S14, S15 and S18) for the 31 cations with an inhibitory-concentration endpoint, in addition to the adapted covalent index ($\chi^2 r$), $z^2/r$, ionic potential ($z/r$) and Pearson hardness in Table S9. $\sigma_p$ is the Pearson–Mawby softness parameter from published tabulations. $\mathrm{p}K_1$ is the signed first mononuclear hydrolysis constant ($\mathrm{p}K_1 = -\log_{10} K_1$ for $\mathrm{M}^{z+} + \mathrm{H_2O} \rightleftharpoons \mathrm{MOH}^{(z-1)+} + \mathrm{H}^+$). $\mathrm{p}K_{\mathrm{sp}}$ is the negative logarithm of the solubility product of the metal sulfide. $E^\circ$ is the standard reduction potential of the aqueous ion to the metal. $\Delta$IP is the difference between the ionization energies that form the ion and its next-lower oxidation state, AN is the atomic number, and AR/AW is the atomic radius divided by the atomic weight. Header citations give the sources of the values in each column; a column without a citation was calculated from the listed inputs. A dash identifies an unavailable value.

| Cation | $\sigma_p$[12,13,68] | $\mathrm{p}K_1$[71,73–75,77–80,82,85,88,91,117–127] | $\mathrm{p}K_{\mathrm{sp}}$[128,129] | $E^\circ$[123,130–132] | $\Delta$IP[12,13,64] | AN/$\Delta$IP | $\log_{10}$(AR/AW)[133,134] |
|---|---|---|---|---|---|---|---|
| | | | | (V) | (eV) | ($\mathrm{eV}^{-1}$) | |
| $Li^+$ | 0.247 | 14.01 | -11.8 | -3.040 | 5.39 | 0.56 | -0.680 |
| $Na^+$ | 0.211 | 14.18 | -14.0 | -2.714 | 5.14 | 2.14 | -1.106 |
| $K^+$ | 0.232 | 14.46 | -20.4 | -2.936 | 4.34 | 4.38 | -1.250 |
| $Ag^+$ | 0.074 | 12.00 | 53.6 | 0.800 | 7.57 | 6.21 | -1.829 |
| $Mg^{2+}$ | 0.167 | 11.68 | -0.3 | -2.360 | 7.39 | 1.62 | -1.210 |
| $Mn^{2+}$ | 0.125 | 10.59 | 17.8 | -1.182 | 8.21 | 3.05 | -1.594 |
| $Fe^{2+}$ | 0.129 | 9.20 | 21.0 | -0.440 | 8.29 | 3.14 | -1.601 |
| $Co^{2+}$ | 0.130 | 9.65 | 24.6 | -0.282 | 9.19 | 2.94 | -1.640 |
| $Ni^{2+}$ | 0.126 | 9.86 | 24.3 | -0.236 | 10.52 | 2.66 | -1.638 |
| $Cu^{2+}$ | 0.104 | 7.93 | 40.3 | 0.339 | 12.57 | 2.31 | -1.673 |
| $Zn^{2+}$ | 0.115 | 8.96 | 28.9 | -0.762 | 8.57 | 3.50 | -1.685 |
| $Cd^{2+}$ | 0.081 | 9.80 | 33.3 | -0.402 | 7.91 | 6.07 | -1.860 |
| $Al^{3+}$ | 0.136 | 4.95 | -24.0 | -1.677 | 9.62 | 1.35 | -1.334 |
| $Cr^{3+}$ | 0.107 | 3.66 | 39.7 | -0.740 | 14.46 | 1.66 | -1.570 |
| $Fe^{3+}$ | 0.103 | 2.19 | 88.3 | -0.040 | 14.46 | 1.80 | -1.601 |
| $Ga^{3+}$ | 0.267 | 2.56 | 77.0 | -0.549 | 10.19 | 3.04 | -1.729 |
| $Y^{3+}$ | 0.147 | 7.80 | 22.7 | -2.370 | 8.30 | 4.70 | -1.694 |
| $In^{3+}$ | 0.213 | 4.00 | 96.3 | -0.338 | 9.16 | 5.35 | -1.870 |
| $La^{3+}$ | 0.171 | 8.81 | 25.8 | -2.380 | 7.74 | 7.36 | -1.853 |
| $Ce^{3+}$ | – | 8.34 | 23.3 | -2.340 | 9.24 | 6.28 | -1.879 |
| $Pr^{3+}$ | – | 8.32 | 12.5 | -2.350 | 10.99 | 5.37 | -1.882 |
| $Nd^{3+}$ | – | 8.18 | 14.2 | -2.320 | 11.31 | 5.31 | -1.892 |
| $Sm^{3+}$ | – | 7.84 | 19.5 | -2.300 | 12.47 | 4.97 | -1.910 |
| $Eu^{3+}$ | – | 7.76 | – | -1.990 | 13.60 | 4.63 | -1.915 |
| $Gd^{3+}$ | – | 7.83 | 17.5 | -2.280 | 8.46 | 7.56 | -1.941 |
| $Tb^{3+}$ | – | 7.64 | 21.4 | -2.280 | 10.31 | 6.31 | -1.958 |
| $Dy^{3+}$ | – | 7.59 | 21.9 | -2.300 | 11.13 | 5.93 | -1.968 |
| $Er^{3+}$ | – | 7.52 | 23.9 | -2.330 | 10.78 | 6.31 | -1.980 |
| $Yb^{3+}$ | – | 7.24 | 22.8 | -2.190 | 12.87 | 5.44 | -1.995 |
| $Zr^{4+}$ | 0.121 | -0.32 | 37.3 | -1.369 | 11.35 | 3.52 | -1.770 |
| $Ce^{4+}$ | – | -0.76 | – | -1.330 | 16.71 | 3.47 | -1.879 |

**Table S12. Associations between cation properties and inhibitory concentrations with and without silver.** Rows are grouped by cation set: all eligible cations (All) or with silver omitted. The endpoint $x$ is the percent reduction in the maximum rate of apparent $Fe^{2+}$ biooxidation by *A. ferrooxidans* relative to untreated cultures. The descriptors are adapted covalent index ($\chi^2 r$), Pearson absolute hardness, ionic potential ($z/r$), and Pearson–Mawby softness, where $\chi$ is elemental electronegativity, $r$ is ionic radius, and $z$ is formal charge (Tables S9 and S10). Of the $n$ cations with a descriptor and an endpoint, Bounds counts those represented by a tested lower bound. The slope is the change in $\log_{10}(IC_x)$ ($IC_x$ in M) per standard deviation (SD) of the descriptor among included cations, using added cation molarity. The unadjusted $P$ value compares Equation S17 with an intercept-only model by a likelihood-ratio test. Within each cation set, Holm $P_x$ adjusts for the four descriptors at one endpoint, and Holm $P_{all}$ adjusts for all 12 tests across the three endpoints. An in-range estimate with an open upper interval remains in $n$ and is handled as described in Text S5. The paired change in covalent-index slope (all cations minus the set with silver omitted, per full-set descriptor SD) was -0.659 [-0.713, -0.622], -0.716 [-0.750, -0.685], -0.791 [-0.826, -0.758] at the 20, 50, and 80% endpoints, respectively (median [95% resampling interval], 1,000 paired draws).

| Cations | $x$ (%) | Descriptor | $n$ | Bounds | Slope (per SD) | $P$ | Holm $P_x$ | Holm $P_{all}$ |
|---|---:|---|---:|---:|---:|---:|---:|---:|
| All | 20 | Covalent index | 31 | 10 | -0.993 | $7.10 \times 10^{-6}$ | $2.84 \times 10^{-5}$ | $8.52 \times 10^{-5}$ |
| All | 20 | Pearson hardness | 31 | 10 | 0.359 | 0.229 | 0.457 | 1.00 |
| All | 20 | Ionic potential | 31 | 10 | 0.144 | 0.619 | 0.619 | 1.00 |
| All | 20 | Empirical softness | 14 | 2 | 1.13 | 0.0139 | 0.0417 | 0.125 |
| All | 50 | Covalent index | 31 | 12 | -1.03 | $8.02 \times 10^{-6}$ | $3.21 \times 10^{-5}$ | $8.82 \times 10^{-5}$ |
| All | 50 | Pearson hardness | 31 | 12 | 0.396 | 0.198 | 0.396 | 1.00 |
| All | 50 | Ionic potential | 31 | 12 | 0.233 | 0.435 | 0.435 | 1.00 |
| All | 50 | Empirical softness | 14 | 2 | 1.08 | 0.0200 | 0.0599 | 0.160 |
| All | 80 | Covalent index | 31 | 14 | -0.986 | $3.88 \times 10^{-5}$ | $1.55 \times 10^{-4}$ | $3.88 \times 10^{-4}$ |
| All | 80 | Pearson hardness | 31 | 14 | 0.330 | 0.295 | 0.590 | 1.00 |
| All | 80 | Ionic potential | 31 | 14 | 0.248 | 0.412 | 0.590 | 1.00 |
| All | 80 | Empirical softness | 14 | 2 | 1.02 | 0.0283 | 0.0850 | 0.198 |
| $Ag^+$ omitted | 20 | Covalent index | 30 | 10 | -0.266 | 0.0481 | 0.0963 | 0.289 |
| $Ag^+$ omitted | 20 | Pearson hardness | 30 | 10 | 0.163 | 0.246 | 0.246 | 0.645 |
| $Ag^+$ omitted | 20 | Ionic potential | 30 | 10 | -0.337 | 0.00685 | 0.0206 | 0.0719 |
| $Ag^+$ omitted | 20 | Empirical softness | 13 | 2 | 0.419 | 0.00404 | 0.0162 | 0.0485 |
| $Ag^+$ omitted | 50 | Covalent index | 30 | 12 | -0.247 | 0.0622 | 0.124 | 0.311 |
| $Ag^+$ omitted | 50 | Pearson hardness | 30 | 12 | 0.188 | 0.154 | 0.154 | 0.618 |
| $Ag^+$ omitted | 50 | Ionic potential | 30 | 12 | -0.264 | 0.0335 | 0.101 | 0.249 |
| $Ag^+$ omitted | 50 | Empirical softness | 13 | 2 | 0.344 | 0.00653 | 0.0261 | 0.0719 |
| $Ag^+$ omitted | 80 | Covalent index | 30 | 14 | -0.157 | 0.215 | 0.430 | 0.645 |
| $Ag^+$ omitted | 80 | Pearson hardness | 30 | 14 | 0.134 | 0.281 | 0.430 | 0.645 |
| $Ag^+$ omitted | 80 | Ionic potential | 30 | 14 | -0.248 | 0.0312 | 0.0935 | 0.249 |
| $Ag^+$ omitted | 80 | Empirical softness | 13 | 2 | 0.271 | 0.0136 | 0.0546 | 0.123 |

**Table S13. Associations between ion properties and inhibitory concentrations for anions alone and for cations and anions combined.** Rows are grouped by ion set: the six anions added as potassium salts (fluoride, chloride, bromide, iodide, nitrate, and thiocyanate) or the combined set of cations and anions with available descriptor values. The endpoint $x$ is the percent reduction in the maximum rate of apparent $Fe^{2+}$ biooxidation by *A. ferrooxidans* relative to untreated cultures. Hardness uses Pearson absolute hardness for cations, neutral-atom hardness for fluoride, chloride, bromide, and iodide, and the hardness of the neutral nitrate and thiocyanate radicals as proxies for nitrate and thiocyanate, respectively. The other descriptors are ionic radius $r$, signed or absolute ionic potential ($z/r$ or $|z|/r$), and the covalent index ($\chi^2 r$) extended to the halides, where $z$ is formal charge and $\chi$ is elemental electronegativity. Of the $n$ eligible ions, Bounds counts those represented by a tested lower bound. The slope is the change in $\log_{10}(\mathrm{IC}_x)$ ($\mathrm{IC}_x$ in M) per standard deviation (SD) of the descriptor among included ions, using added cation or anion molarity as applicable. Anion-only $P$ values are likelihood-ratio tests of zero slope using Equation S17. Dashes indicate that these tests were unadjusted. The combined geometry fits included 31 cations and four halide ions. The combined hardness fits also included nitrate and thiocyanate. For the combined set, $P$ is the unadjusted likelihood-ratio test of zero slope in a right-censored Gaussian regression. Holm $P_x$ adjusts across five descriptors at one endpoint, and Holm $P_{\mathrm{all}}$ adjusts across all 15 tests. An in-range estimate with an open upper interval remains in $n$ and is handled as described in Text S5.

| Ion set | $x$ | Descriptor | $n$ | Bounds | Slope | $P$ | Holm $P_x$ | Holm $P_{\mathrm{all}}$ |
|---|---:|---|---:|---:|---:|---:|---:|---:|
| | (%) | | | | (per SD) | | | |
| Anions | 20 | Hardness proxy | 6 | 0 | 0.427 | 0.558 | – | – |
| Anions | 50 | Hardness proxy | 6 | 0 | 0.317 | 0.628 | – | – |
| Anions | 80 | Hardness proxy | 6 | 0 | 0.214 | 0.719 | – | – |
| Combined | 20 | Absolute $z/r$ | 35 | 10 | 0.530 | 0.0787 | 0.0936 | 0.215 |
| Combined | 20 | Extended covalent index | 35 | 10 | -0.765 | 0.00749 | 0.0375 | 0.101 |
| Combined | 20 | Hardness proxy | 37 | 10 | 0.672 | 0.0312 | 0.0936 | 0.215 |
| Combined | 20 | Radius | 35 | 10 | -0.663 | 0.0171 | 0.0686 | 0.206 |
| Combined | 20 | Signed $z/r$ | 35 | 10 | 0.590 | 0.0460 | 0.0936 | 0.215 |
| Combined | 50 | Absolute $z/r$ | 35 | 12 | 0.595 | 0.0474 | 0.0696 | 0.215 |
| Combined | 50 | Extended covalent index | 35 | 12 | -0.782 | 0.00634 | 0.0317 | 0.0951 |
| Combined | 50 | Hardness proxy | 37 | 12 | 0.703 | 0.0231 | 0.0696 | 0.208 |
| Combined | 50 | Radius | 35 | 12 | -0.659 | 0.0174 | 0.0696 | 0.206 |
| Combined | 50 | Signed $z/r$ | 35 | 12 | 0.648 | 0.0278 | 0.0696 | 0.215 |
| Combined | 80 | Absolute $z/r$ | 35 | 14 | 0.586 | 0.0458 | 0.0808 | 0.215 |
| Combined | 80 | Extended covalent index | 35 | 14 | -0.753 | 0.00725 | 0.0362 | 0.101 |
| Combined | 80 | Hardness proxy | 37 | 14 | 0.638 | 0.0368 | 0.0808 | 0.215 |
| Combined | 80 | Radius | 35 | 14 | -0.644 | 0.0173 | 0.0692 | 0.206 |
| Combined | 80 | Signed $z/r$ | 35 | 14 | 0.636 | 0.0269 | 0.0808 | 0.215 |

**Table S14. Associations between twelve cation descriptors and inhibitory concentrations.** Rows are grouped by cation set: all cations, silver omitted, or one formal charge class (the two $M^{4+}$ are too few to fit). Each row fits one descriptor (Table S11) to $\log_{10}(IC_x)$ ($IC_x$ in M) for apparent $Fe^{2+}$ biooxidation at $x = 20$, 50 and 80% using Equation S17. Concentrations refer to the added cation. $n$ is the number of cations with the descriptor and the $IC_{50}$ endpoint, and Bounds counts tested lower bounds at each endpoint. The slope is the change in $\log_{10}(IC_x)$ per standard deviation (SD) of the descriptor among the included cations; a negative slope means that cations with a larger descriptor value were inhibitory at lower concentrations. Holm $P_x$ adjusts the likelihood-ratio test of zero slope across the 12 descriptors within each endpoint and cation set. The $M^+$ set has four cations. Sets of fewer than eight cations (the $M^+$ and the $M^{3+}$ published-softness subset) were fitted but not tested and show dashes for Holm $P_x$ (Text S5). Sources for the same descriptors are compared in Table S18.

| Cations | Descriptor | $n$ | Bounds (20/50/80) | $Slope_{20}$ (per SD) | Holm $P_{20}$ | $Slope_{50}$ (per SD) | Holm $P_{50}$ | $Slope_{80}$ (per SD) | Holm $P_{80}$ |
|---|---|---|---|---|---|---|---|---|---|
| All | Covalent index ($\chi^2 r$) | 31 | 10/12/14 | -0.993 | $8.52 \times 10^{-5}$ | -1.03 | $9.62 \times 10^{-5}$ | -0.986 | $4.65 \times 10^{-4}$ |
| All | $z^2/r$ | 31 | 10/12/14 | 0.0819 | 1.00 | 0.171 | 1.00 | 0.166 | 1.00 |
| All | Ionic potential ($z/r$) | 31 | 10/12/14 | 0.144 | 1.00 | 0.233 | 1.00 | 0.248 | 1.00 |
| All | Pearson hardness ($\eta_P$) | 31 | 10/12/14 | 0.359 | 1.00 | 0.396 | 1.00 | 0.330 | 1.00 |
| All | Softness ($\sigma_p$, published) | 20 | 2/4/5 | 0.673 | 0.485 | 0.668 | 0.588 | 0.656 | 0.703 |
| All | First hydrolysis p$K_1$ | 31 | 10/12/14 | 0.138 | 1.00 | 0.0795 | 1.00 | 0.0470 | 1.00 |
| All | Sulfide p$K_{sp}$ | 29 | 8/10/12 | -0.792 | 0.0292 | -0.773 | 0.0565 | -0.718 | 0.127 |
| All | $E^\circ$ (ion/metal) | 31 | 10/12/14 | -0.861 | 0.00754 | -0.956 | 0.00447 | -0.890 | 0.0169 |
| All | $\Delta$IP | 31 | 10/12/14 | -0.0447 | 1.00 | -0.0340 | 1.00 | -0.0366 | 1.00 |
| All | AN/$\Delta$IP | 31 | 10/12/14 | -0.204 | 1.00 | -0.127 | 1.00 | -0.155 | 1.00 |
| All | $\log_{10}$(AN/$\Delta$IP) | 31 | 10/12/14 | -0.226 | 1.00 | -0.146 | 1.00 | -0.140 | 1.00 |
| All | $\log_{10}$(AR/AW) | 31 | 10/12/14 | 0.309 | 1.00 | 0.233 | 1.00 | 0.209 | 1.00 |
| $Ag^+$ omitted | Covalent index ($\chi^2 r$) | 30 | 10/12/14 | -0.266 | 0.241 | -0.247 | 0.311 | -0.157 | 1.00 |
| $Ag^+$ omitted | $z^2/r$ | 30 | 10/12/14 | -0.367 | 0.0279 | -0.309 | 0.116 | -0.307 | 0.0617 |
| $Ag^+$ omitted | Ionic potential ($z/r$) | 30 | 10/12/14 | -0.337 | 0.0617 | -0.264 | 0.210 | -0.248 | 0.249 |
| $Ag^+$ omitted | Pearson hardness ($\eta_P$) | 30 | 10/12/14 | 0.163 | 0.894 | 0.188 | 0.618 | 0.134 | 1.00 |
| $Ag^+$ omitted | Softness ($\sigma_p$, published) | 19 | 2/4/5 | 0.206 | 0.894 | 0.183 | 0.791 | 0.170 | 1.00 |
| $Ag^+$ omitted | First hydrolysis p$K_1$ | 30 | 10/12/14 | 0.430 | 0.00183 | 0.390 | 0.00684 | 0.361 | 0.00829 |
| $Ag^+$ omitted | Sulfide p$K_{sp}$ | 28 | 8/10/12 | -0.463 | $8.80 \times 10^{-4}$ | -0.418 | 0.00242 | -0.342 | 0.0171 |
| $Ag^+$ omitted | $E^\circ$ (ion/metal) | 30 | 10/12/14 | -0.292 | 0.148 | -0.300 | 0.178 | -0.212 | 0.545 |
| $Ag^+$ omitted | $\Delta$IP | 30 | 10/12/14 | -0.317 | 0.112 | -0.320 | 0.123 | -0.314 | 0.0902 |
| $Ag^+$ omitted | AN/$\Delta$IP | 30 | 10/12/14 | -0.0998 | 0.894 | -0.0749 | 0.810 | -0.0949 | 1.00 |
| $Ag^+$ omitted | $\log_{10}$(AN/$\Delta$IP) | 30 | 10/12/14 | -0.147 | 0.894 | -0.117 | 0.810 | -0.109 | 1.00 |
| $Ag^+$ omitted | $\log_{10}$(AR/AW) | 30 | 10/12/14 | 0.314 | 0.108 | 0.279 | 0.210 | 0.244 | 0.299 |
| $M^+$ | Covalent index ($\chi^2 r$) | 4 | 1/1/1 | -2.78 | – | -2.75 | – | -2.72 | – |
| $M^+$ | $z^2/r$ | 4 | 1/1/1 | 0.429 | – | 0.433 | – | 0.439 | – |
| $M^+$ | Ionic potential ($z/r$) | 4 | 1/1/1 | 0.429 | – | 0.433 | – | 0.439 | – |
| $M^+$ | Pearson hardness ($\eta_P$) | 4 | 1/1/1 | 1.75 | – | 1.74 | – | 1.73 | – |
| $M^+$ | Softness ($\sigma_p$, published) | 4 | 1/1/1 | 2.96 | – | 2.93 | – | 2.90 | – |
| $M^+$ | First hydrolysis p$K_1$ | 4 | 1/1/1 | 3.08 | – | 3.06 | – | 3.04 | – |
| $M^+$ | Sulfide p$K_{sp}$ | 4 | 1/1/1 | -3.03 | – | -3.01 | – | -2.99 | – |
| $M^+$ | $E^\circ$ (ion/metal) | 4 | 1/1/1 | -2.95 | – | -2.92 | – | -2.90 | – |
| $M^+$ | $\Delta$IP | 4 | 1/1/1 | -3.45 | – | -3.44 | – | -3.42 | – |
| $M^+$ | AN/$\Delta$IP | 4 | 1/1/1 | -2.09 | – | -2.09 | – | -2.08 | – |
| $M^+$ | $\log_{10}$(AN/$\Delta$IP) | 4 | 1/1/1 | -1.45 | – | -1.44 | – | -1.43 | – |
| $M^+$ | $\log_{10}$(AR/AW) | 4 | 1/1/1 | 2.48 | – | 2.46 | – | 2.44 | – |
| $M^{2+}$ | Covalent index ($\chi^2 r$) | 8 | 0/0/1 | -0.288 | 0.107 | -0.237 | 0.138 | -0.176 | 0.494 |
| $M^{2+}$ | $z^2/r$ | 8 | 0/0/1 | 0.186 | 0.889 | 0.144 | 1.00 | 0.100 | 1.00 |
| $M^{2+}$ | Ionic potential ($z/r$) | 8 | 0/0/1 | 0.186 | 0.889 | 0.144 | 1.00 | 0.100 | 1.00 |
| $M^{2+}$ | Pearson hardness ($\eta_P$) | 8 | 0/0/1 | 0.182 | 0.889 | 0.140 | 1.00 | 0.0813 | 1.00 |
| $M^{2+}$ | Softness ($\sigma_p$, published) | 8 | 0/0/1 | 0.206 | 0.889 | 0.170 | 1.00 | 0.144 | 1.00 |
| $M^{2+}$ | First hydrolysis p$K_1$ | 8 | 0/0/1 | 0.114 | 0.889 | 0.108 | 1.00 | 0.0841 | 1.00 |
| $M^{2+}$ | Sulfide p$K_{sp}$ | 8 | 0/0/1 | -0.187 | 0.889 | -0.165 | 1.00 | -0.148 | 1.00 |

*Continued on next page*

*Table S14 continued*

| **Cations** | **Descriptor** | $\boldsymbol{n}$ | **Bounds** | **Slope**$_{\mathbf{20}}$ | **Holm** $\boldsymbol{P}_{\mathbf{20}}$ | **Slope**$_{\mathbf{50}}$ | **Holm** $\boldsymbol{P}_{\mathbf{50}}$ | **Slope**$_{\mathbf{80}}$ | **Holm** $\boldsymbol{P}_{\mathbf{80}}$ |
|---|---|---:|---:|---:|---:|---:|---:|---:|---:|
| | | | (20/50/80) | (per SD) | | (per SD) | | (per SD) | |
| $M^{2+}$ | $E^{\circ}$ (ion/metal) | 8 | 0/0/1 | -0.225 | 0.845 | -0.191 | 0.888 | -0.148 | 1.00 |
| $M^{2+}$ | $\Delta$IP | 8 | 0/0/1 | -0.0344 | 0.889 | -0.0490 | 1.00 | -0.0769 | 1.00 |
| $M^{2+}$ | AN/$\Delta$IP | 8 | 0/0/1 | -0.230 | 0.845 | -0.170 | 1.00 | -0.117 | 1.00 |
| $M^{2+}$ | $\log_{10}$(AN/$\Delta$IP) | 8 | 0/0/1 | -0.225 | 0.845 | -0.166 | 1.00 | -0.104 | 1.00 |
| $M^{2+}$ | $\log_{10}$(AR/AW) | 8 | 0/0/1 | 0.232 | 0.841 | 0.183 | 0.989 | 0.134 | 1.00 |
| $M^{3+}$ | Covalent index ($\chi^2 r$) | 17 | 8/10/11 | -0.330 | 0.166 | -0.372 | 0.230 | -0.290 | 0.357 |
| $M^{3+}$ | $z^2/r$ | 17 | 8/10/11 | -0.0231 | 1.00 | 0.0296 | 1.00 | 0.116 | 1.00 |
| $M^{3+}$ | Ionic potential ($z/r$) | 17 | 8/10/11 | -0.0231 | 1.00 | 0.0296 | 1.00 | 0.116 | 1.00 |
| $M^{3+}$ | Pearson hardness ($\eta_{\mathrm{P}}$) | 17 | 8/10/11 | 0.212 | 1.00 | 0.372 | 0.249 | 0.353 | 0.165 |
| $M^{3+}$ | Softness ($\sigma_p$, published) | 7 | 1/3/3 | -0.0600 | – | -0.0539 | – | 0.0519 | – |
| $M^{3+}$ | First hydrolysis p$K_1$ | 17 | 8/10/11 | 0.249 | 0.740 | 0.304 | 0.810 | 0.176 | 1.00 |
| $M^{3+}$ | Sulfide p$K_{\mathrm{sp}}$ | 16 | 7/9/10 | -0.356 | 0.0339 | -0.393 | 0.0532 | -0.293 | 0.214 |
| $M^{3+}$ | $E^{\circ}$ (ion/metal) | 17 | 8/10/11 | -0.272 | 0.371 | -0.358 | 0.300 | -0.249 | 0.810 |
| $M^{3+}$ | $\Delta$IP | 17 | 8/10/11 | -0.172 | 1.00 | -0.296 | 0.810 | -0.241 | 0.981 |
| $M^{3+}$ | AN/$\Delta$IP | 17 | 8/10/11 | 0.0660 | 1.00 | 0.0578 | 1.00 | -0.0215 | 1.00 |
| $M^{3+}$ | $\log_{10}$(AN/$\Delta$IP) | 17 | 8/10/11 | 0.0137 | 1.00 | -0.00113 | 1.00 | -0.0520 | 1.00 |
| $M^{3+}$ | $\log_{10}$(AR/AW) | 17 | 8/10/11 | 0.0810 | 1.00 | 0.147 | 1.00 | 0.145 | 1.00 |

**Table S15. Descriptor associations within published cation orbital classes.** Class identifies the cation orbital class assigned in an earlier study[13] (Class I or Class II); the last row tests a Class II indicator against Class I. Each row fits one descriptor within the class. Descriptors marked “earlier study” use the values printed in that study; the others use Table S11 and Table S9. $n$, Bounds, slopes and Holm $P_x$ (across the descriptors within each class and endpoint) are defined as in Table S14. Rows with fewer than four ions are not estimable and show dashes; the row with four ions (Class I, $\sigma_p$ from the earlier study) was fitted but not tested and has no Holm $P_x$.

| Class | Descriptor | $n$ | Bounds (20/50/80) | $\text{Slope}_{20}$ (per SD) | Holm $P_{20}$ | $\text{Slope}_{50}$ (per SD) | Holm $P_{50}$ | $\text{Slope}_{80}$ (per SD) | Holm $P_{80}$ |
|---|---|---|---|---|---|---|---|---|---|
| Class I | $\chi$ | 8 | 2/4/4 | -0.461 | 0.766 | -0.269 | 1.00 | -0.261 | 1.00 |
| Class I | $\chi$ (earlier study) | 8 | 2/4/4 | -0.342 | 0.957 | -0.153 | 1.00 | -0.151 | 1.00 |
| Class I | Covalent index ($\chi^2 r$) | 8 | 2/4/4 | -0.545 | 0.366 | -0.353 | 1.00 | -0.357 | 1.00 |
| Class I | $\chi^2 r$ (earlier study) | 8 | 2/4/4 | -0.502 | 0.497 | -0.250 | 1.00 | -0.267 | 1.00 |
| Class I | $\log_{10}$(AR/AW) | 8 | 2/4/4 | 0.558 | 0.426 | 0.385 | 1.00 | 0.399 | 1.00 |
| Class I | $\log_{10}$(AR/AW) (earlier study) | 8 | 2/4/4 | 0.563 | 0.497 | 0.395 | 1.00 | 0.410 | 1.00 |
| Class I | $E^\circ$ (ion/metal) | 8 | 2/4/4 | -0.623 | 0.345 | -0.520 | 1.00 | -0.485 | 0.987 |
| Class I | $E^\circ$ (earlier study) | 8 | 2/4/4 | -0.602 | 0.356 | -0.490 | 1.00 | -0.458 | 1.00 |
| Class I | Softness ($\sigma_p$, published) | 8 | 2/4/4 | 0.601 | 0.366 | 0.410 | 1.00 | 0.392 | 1.00 |
| Class I | $\sigma_p$ (earlier study) | 4 | 1/3/3 | 1.11 | – | – | – | – | – |
| Class I | Sulfide $\text{p}K_{\text{sp}}$ | 8 | 2/4/4 | -0.873 | 0.00390 | -0.827 | 0.0324 | -0.798 | 0.0151 |
| Class I | $\text{p}K_{\text{sp}}$ (earlier study, as printed) | 3 | 1/2/2 | – | – | – | – | – | – |
| Class I | $\text{p}K_{\text{sp}}$ (earlier study, corrected) | 3 | 1/2/2 | – | – | – | – | – | – |
| Class II | $\chi$ | 11 | 1/1/2 | -1.47 | 0.366 | -1.48 | 0.459 | -1.43 | 0.760 |
| Class II | $\chi$ (earlier study) | 11 | 1/1/2 | -1.15 | 0.497 | -1.09 | 0.852 | -1.00 | 1.00 |
| Class II | Covalent index ($\chi^2 r$) | 11 | 1/1/2 | -1.66 | $9.76 \times 10^{-5}$ | -1.69 | $7.13 \times 10^{-5}$ | -1.72 | $2.10 \times 10^{-4}$ |
| Class II | $\chi^2 r$ (earlier study) | 11 | 1/1/2 | -1.82 | $7.66 \times 10^{-5}$ | -1.83 | $1.31 \times 10^{-4}$ | -1.91 | $2.69 \times 10^{-4}$ |
| Class II | $\log_{10}$(AR/AW) | 11 | 1/1/2 | 0.542 | 0.766 | 0.556 | 1.00 | 0.723 | 1.00 |
| Class II | $\log_{10}$(AR/AW) (earlier study) | 11 | 1/1/2 | 0.581 | 0.957 | 0.613 | 1.00 | 0.767 | 1.00 |
| Class II | $E^\circ$ (ion/metal) | 11 | 1/1/2 | -2.00 | 0.0203 | -2.05 | 0.0221 | -2.13 | 0.0301 |
| Class II | $E^\circ$ (earlier study) | 11 | 1/1/2 | -2.32 | 0.00886 | -2.36 | 0.00880 | -2.44 | 0.0133 |
| Class II | Softness ($\sigma_p$, published) | 10 | 0/0/1 | 0.456 | 0.766 | 0.524 | 1.00 | 0.588 | 1.00 |
| Class II | $\sigma_p$ (earlier study) | 10 | 0/0/1 | 0.456 | 0.957 | 0.524 | 1.00 | 0.588 | 1.00 |
| Class II | Sulfide $\text{p}K_{\text{sp}}$ | 11 | 1/1/2 | -0.715 | 0.766 | -0.668 | 1.00 | -0.737 | 1.00 |
| Class II | $\text{p}K_{\text{sp}}$ (earlier study, as printed) | 9 | 0/0/1 | -1.58 | 0.0162 | -1.61 | 0.0135 | -1.78 | 0.00832 |
| Class II | $\text{p}K_{\text{sp}}$ (earlier study, corrected) | 9 | 0/0/1 | -0.845 | 0.172 | -0.832 | 0.184 | -0.936 | 0.169 |
| Class II vs I | Class II indicator | 19 | 3/5/6 | -1.18 | 0.148 | -1.41 | 0.103 | -1.18 | 0.197 |

**Table S16. Associations between cation properties and inhibitory concentrations within each formal charge class.** Each formal charge class (Charge) was analyzed separately. The endpoint $x$ is the percent reduction in the maximum rate of apparent $Fe^{2+}$ biooxidation by *A. ferrooxidans* relative to untreated cultures. The four descriptors are defined in Table S12. Of the $n$ cations with a descriptor and an endpoint, Bounds counts those represented by a tested lower bound. The slope is the change in $\log_{10}(\mathrm{IC}_x)$ ($\mathrm{IC}_x$ in M) per standard deviation (SD) of the descriptor within that row, using added cation molarity. Unadjusted $P$ values test a zero slope by the likelihood-ratio test using Equation S17. Holm $P_x$ adjusts across the six tested descriptor and charge-class combinations at one endpoint (at least eight cations). Holm $P_{\text{all}}$ adjusts across all 18 tests. Too few $M^{4+}$ were available to fit a slope. The $M^{3+}$ softness subset had three ions. Single-descriptor fits required at least four ions and two finite-width estimates. Sets of fewer than eight cations (the $M^{+}$ and the $M^{2+}$ softness subset) were fitted but not tested and have no Holm $P$ (Text S5); their unadjusted $P$ values are descriptive. Dashes mark non-estimable results. An in-range estimate with an open upper interval remains in $n$ and is handled as described in Text S5.

| Charge | $x$ (%) | Descriptor | $n$ | Bounds | Slope (per SD) | $P$ | Holm $P_x$ | Holm $P_{\text{all}}$ |
|---|---|---|---|---|---|---|---|---|
| +1 | 20 | Covalent index | 4 | 1 | -2.78 | $6.00 \times 10^{-5}$ | – | – |
| +1 | 20 | Pearson hardness | 4 | 1 | 1.75 | 0.286 | – | – |
| +1 | 20 | Ionic potential | 4 | 1 | 0.429 | 0.793 | – | – |
| +1 | 20 | Empirical softness | 4 | 1 | 2.96 | $8.98 \times 10^{-4}$ | – | – |
| +1 | 50 | Covalent index | 4 | 1 | -2.75 | $4.35 \times 10^{-5}$ | – | – |
| +1 | 50 | Pearson hardness | 4 | 1 | 1.74 | 0.284 | – | – |
| +1 | 50 | Ionic potential | 4 | 1 | 0.433 | 0.789 | – | – |
| +1 | 50 | Empirical softness | 4 | 1 | 2.93 | $9.99 \times 10^{-4}$ | – | – |
| +1 | 80 | Covalent index | 4 | 1 | -2.72 | $3.60 \times 10^{-5}$ | – | – |
| +1 | 80 | Pearson hardness | 4 | 1 | 1.73 | 0.280 | – | – |
| +1 | 80 | Ionic potential | 4 | 1 | 0.439 | 0.783 | – | – |
| +1 | 80 | Empirical softness | 4 | 1 | 2.90 | 0.00111 | – | – |
| +2 | 20 | Covalent index | 8 | 0 | -0.288 | 0.00895 | 0.0537 | 0.161 |
| +2 | 20 | Pearson hardness | 8 | 0 | 0.182 | 0.180 | 0.539 | 1.00 |
| +2 | 20 | Ionic potential | 8 | 0 | 0.186 | 0.131 | 0.522 | 1.00 |
| +2 | 20 | Empirical softness | 7 | 0 | 0.227 | 0.136 | – | – |
| +2 | 50 | Covalent index | 8 | 0 | -0.237 | 0.0115 | 0.0688 | 0.195 |
| +2 | 50 | Pearson hardness | 8 | 0 | 0.140 | 0.222 | 0.489 | 1.00 |
| +2 | 50 | Ionic potential | 8 | 0 | 0.144 | 0.163 | 0.489 | 1.00 |
| +2 | 50 | Empirical softness | 7 | 0 | 0.186 | 0.144 | – | – |
| +2 | 80 | Covalent index | 8 | 1 | -0.176 | 0.0411 | 0.198 | 0.476 |
| +2 | 80 | Pearson hardness | 8 | 1 | 0.0813 | 0.431 | 0.861 | 1.00 |
| +2 | 80 | Ionic potential | 8 | 1 | 0.100 | 0.268 | 0.803 | 1.00 |
| +2 | 80 | Empirical softness | 7 | 0 | 0.149 | 0.157 | – | – |
| +3 | 20 | Covalent index | 17 | 8 | -0.330 | 0.0166 | 0.0831 | 0.249 |
| +3 | 20 | Pearson hardness | 17 | 8 | 0.212 | 0.181 | 0.539 | 1.00 |
| +3 | 20 | Ionic potential | 17 | 8 | -0.0231 | 0.877 | 0.877 | 1.00 |
| +3 | 20 | Empirical softness | 3 | 1 | – | – | – | – |
| +3 | 50 | Covalent index | 17 | 10 | -0.372 | 0.0230 | 0.115 | 0.321 |
| +3 | 50 | Pearson hardness | 17 | 10 | 0.372 | 0.0276 | 0.115 | 0.359 |
| +3 | 50 | Ionic potential | 17 | 10 | 0.0296 | 0.874 | 0.874 | 1.00 |
| +3 | 50 | Empirical softness | 3 | 1 | – | – | – | – |
| +3 | 80 | Covalent index | 17 | 11 | -0.290 | 0.0397 | 0.198 | 0.476 |
| +3 | 80 | Pearson hardness | 17 | 11 | 0.353 | 0.0150 | 0.0902 | 0.241 |
| +3 | 80 | Ionic potential | 17 | 11 | 0.116 | 0.438 | 0.861 | 1.00 |
| +3 | 80 | Empirical softness | 3 | 1 | – | – | – | – |
| +4 | 20 | Covalent index | 2 | 1 | – | – | – | – |
| +4 | 20 | Pearson hardness | 2 | 1 | – | – | – | – |
| +4 | 20 | Ionic potential | 2 | 1 | – | – | – | – |
| +4 | 20 | Empirical softness | 0 | 0 | – | – | – | – |
| +4 | 50 | Covalent index | 2 | 1 | – | – | – | – |
| +4 | 50 | Pearson hardness | 2 | 1 | – | – | – | – |
| +4 | 50 | Ionic potential | 2 | 1 | – | – | – | – |
| +4 | 50 | Empirical softness | 0 | 0 | – | – | – | – |
| +4 | 80 | Covalent index | 2 | 1 | – | – | – | – |
| +4 | 80 | Pearson hardness | 2 | 1 | – | – | – | – |

*Continued on next page*

*Table S16 continued*

| **Charge** | $x$ | **Descriptor** | $n$ | **Bounds** | **Slope** | $P$ | **Holm** $P_x$ | **Holm** $P_{\text{all}}$ |
|---|---|---|---|---|---|---|---|---|
| | (%) | | | | (per SD) | | | |
| +4 | 80 | Ionic potential | 2 | 1 | – | – | – | – |
| +4 | 80 | Empirical softness | 0 | 0 | – | – | – | – |

**Table S17. Matched comparisons of cation hardness scales at $IC_{50}$.** Gaussian regressions related $\log_{10}(IC_{50})$ ($IC_{50}$ in M) for apparent $Fe^{2+}$ biooxidation to one cation descriptor at a time. Concentrations refer to the added cation. The first comparison included the 31 monatomic cations with an adapted covalent index, a Pearson absolute hardness and a polarizability-based hardness,[18] then omitted silver. The second compared the hardness scales for 17 $M^{3+}$ and then omitted aluminum. Of the $n$ cations in each model, Bounds counts those represented by a lower bound. The slope is the change in the log endpoint per standard deviation (SD) of the descriptor within that set. $P$ values are unadjusted exploratory likelihood-ratio tests against an intercept-only model. Lower Akaike information criterion (AIC) indicates better fit for models of the same ions. An in-range estimate with an open upper interval remains in $n$ and is handled as described in Text S5. For the $M^{3+}$ set, the paired slope change (all $M^{3+}$ minus the set with aluminum omitted, per full-set descriptor SD) was 0.303 [0.245, 0.359] for Pearson hardness and 0.764 [0.653, 1.03] for polarizability-based hardness (median [95% resampling interval], 1,000 draws).

| **Cation set** | **Descriptor** | $n$ | **Bounds** | **Slope** (per SD) | $P$ | **AIC** |
|---|---|---:|---:|---:|---:|---:|
| All cations | Covalent index | 31 | 12 | -1.03 | $8.02 \times 10^{-6}$ | 67.4 |
| All cations | Pearson hardness | 31 | 12 | 0.396 | 0.198 | 85.7 |
| All cations | Polarizability hardness | 31 | 12 | 0.351 | 0.225 | 85.9 |
| $Ag^+$ omitted | Covalent index | 30 | 12 | -0.247 | 0.0622 | 48.7 |
| $Ag^+$ omitted | Pearson hardness | 30 | 12 | 0.188 | 0.154 | 50.2 |
| $Ag^+$ omitted | Polarizability hardness | 30 | 12 | 0.215 | 0.0815 | 49.2 |
| Trivalent | Pearson hardness | 17 | 10 | 0.372 | 0.0276 | 22.8 |
| Trivalent | Polarizability hardness | 17 | 10 | 0.403 | 0.0243 | 22.6 |
| $Al^{3+}$ omitted | Pearson hardness | 16 | 9 | 0.0191 | 0.887 | 21.8 |
| $Al^{3+}$ omitted | Polarizability hardness | 16 | 9 | -0.0680 | 0.570 | 21.5 |

**Table S18. Associations under alternative source conventions fitted to the same cations.** Each pair of rows fits the same descriptor, taken from two sources, to the same cations (all cations with both values). Softness compares the primary tabulation[12] with other published values, two sets of published values with each other, and published values with a set that also includes values reconstructed from halide bond energies. The first hydrolysis constant compares the experimentally determined constants with the full set used in this study. Sulfide solubility compares the values of an earlier study,[13] with the indium entry corrected, with those used in this study, and the first[129] and second[128] compilations used in this study with each other. Reduction potential compares the signed values[13] or the magnitudes[12] of earlier studies with the aqueous-ion-to-metal potentials used in this study. $\Delta$IP and AR/AW compare the values of an earlier study[13] with those calculated in this study. In the Source column, “primary tabulation” and “earlier study” mark values taken from the sources cited here. Slopes and unadjusted $P$ values are defined as in Table S14.

| Comparison | Source | $n$ | $\text{Slope}_{20}$ (per SD) | $P_{20}$ | $\text{Slope}_{50}$ (per SD) | $P_{50}$ | $\text{Slope}_{80}$ (per SD) | $P_{80}$ |
| --- | --- | --- | --- | --- | --- | --- | --- | --- |
| Atomic radius/weight | $\log_{10}$(AR/AW) | 19 | 0.675 | 0.0807 | 0.612 | 0.133 | 0.553 | 0.193 |
| Atomic radius/weight | $\log_{10}$(AR/AW) (earlier study) | 19 | 0.681 | 0.0786 | 0.623 | 0.126 | 0.557 | 0.191 |
| First hydrolysis constant | $\text{p}K_1$ (experimental subset) | 23 | 0.284 | 0.00510 | 0.209 | 0.0401 | 0.164 | 0.0763 |
| First hydrolysis constant | First hydrolysis $\text{p}K_1$ | 23 | 0.284 | 0.00510 | 0.209 | 0.0401 | 0.164 | 0.0763 |
| Ionization-energy difference | $\Delta$IP | 19 | -0.228 | 0.580 | -0.191 | 0.658 | -0.163 | 0.715 |
| Ionization-energy difference | $\Delta$IP (earlier study) | 19 | -0.218 | 0.597 | -0.182 | 0.673 | -0.155 | 0.728 |
| Reduction potential, magnitude | $\lvert E^\circ \rvert$ (ion/metal) | 14 | 0.829 | 0.0920 | 0.751 | 0.128 | 0.672 | 0.174 |
| Reduction potential, magnitude | $\lvert E^\circ \rvert$ (earlier study) | 14 | 0.776 | 0.118 | 0.709 | 0.152 | 0.643 | 0.195 |
| Reduction potential, signed | $E^\circ$ (ion/metal) | 19 | -1.07 | 0.00330 | -1.16 | 0.00276 | -1.08 | 0.00870 |
| Reduction potential, signed | $E^\circ$ (earlier study) | 19 | -1.09 | 0.00290 | -1.17 | 0.00251 | -1.09 | 0.00820 |
| Softness, published vs with reconstructed values | $\sigma_p$ (with reconstructions) | 20 | 0.962 | 0.00501 | 0.933 | 0.00976 | 0.871 | 0.0207 |
| Softness, published vs with reconstructed values | $\sigma_p$ (published, alternative) | 20 | 0.962 | 0.00501 | 0.933 | 0.00976 | 0.871 | 0.0207 |
| Softness, primary tabulation vs other published | $\sigma_p$ (primary tabulation) | 14 | 1.13 | 0.0139 | 1.08 | 0.0200 | 1.02 | 0.0283 |
| Softness, primary tabulation vs other published | Softness ($\sigma_p$, published) | 14 | 1.13 | 0.0139 | 1.08 | 0.0200 | 1.02 | 0.0283 |
| Softness, two published sets | Softness ($\sigma_p$, published) | 20 | 0.673 | 0.0538 | 0.668 | 0.0653 | 0.656 | 0.0781 |
| Softness, two published sets | $\sigma_p$ (published, alternative) | 20 | 0.962 | 0.00501 | 0.933 | 0.00976 | 0.871 | 0.0207 |
| Sulfide solubility, earlier study vs this study | Sulfide $\text{p}K_{\text{sp}}$ | 12 | -1.16 | 0.0351 | -1.17 | 0.0343 | -1.20 | 0.0446 |
| Sulfide solubility, earlier study vs this study | $\text{p}K_{\text{sp}}$ (earlier study, corrected) | 12 | -1.16 | 0.0351 | -1.17 | 0.0343 | -1.20 | 0.0446 |

*Continued on next page*

*Table S18 continued*

| **Comparison** | **Source** | $\boldsymbol{n}$ | **Slope**$_{\mathbf{20}}$ (per SD) | $\boldsymbol{P}_{\mathbf{20}}$ | **Slope**$_{\mathbf{50}}$ (per SD) | $\boldsymbol{P}_{\mathbf{50}}$ | **Slope**$_{\mathbf{80}}$ (per SD) | $\boldsymbol{P}_{\mathbf{80}}$ |
| --- | --- | ---: | ---: | ---: | ---: | ---: | ---: | ---: |
| Sulfide solubility, two compilations | $\mathrm{p}K_{\mathrm{sp}}$ (second compilation) | 13 | -1.08 | 0.0287 | -1.03 | 0.0362 | -1.05 | 0.0469 |
| Sulfide solubility, two compilations | $\mathrm{p}K_{\mathrm{sp}}$ (first compilation) | 13 | -0.954 | 0.0560 | -0.916 | 0.0664 | -0.944 | 0.0761 |

**Table S19. Correlations between cation properties and in-range $IC_{50}$ estimates.** The descriptors are empirical Pearson–Mawby softness, the adapted covalent index, ionic potential, and Pearson absolute chemical hardness (Table S9). Each was compared with $\log_{10}(IC_{50})$ ($IC_{50}$ in M) for the $n$ cations with an available descriptor and a 50% reduction in apparent $Fe^{2+}$ biooxidation within the tested range of added cation concentrations. Pearson $r$ measures linear association and Spearman $\rho$ measures rank association. Each coefficient is the average across joint draws of physical plates and descriptor values. Brackets show the 2.5th and 97.5th percentiles, conditional on complete finite endpoints for the fixed set. Empirical softness had 1,000 usable draws and the other descriptors each had 717. Two-sided $P$ values compare the mean coefficient with 9,999 permutations of the ion labels applied jointly across the retained draws, with the observed configuration included in the denominator. These exploratory tests assume exchangeability of ion labels and are unadjusted.

| Descriptor | $n$ | Pearson $r$ | Permutation $P$ | Spearman $\rho$ | Permutation $P$ |
| --- | ---: | ---: | ---: | ---: | ---: |
| Empirical softness | 12 | 0.488 [0.484, 0.493] | 0.117 | 0.764 [0.713, 0.818] | 0.00420 |
| Covalent index | 19 | -0.664 [-0.704, -0.626] | 0.0147 | -0.352 [-0.396, -0.305] | 0.133 |
| Ionic potential | 19 | 0.128 [0.110, 0.145] | 0.564 | -0.406 [-0.433, -0.372] | 0.0850 |
| Pearson hardness | 19 | 0.252 [0.243, 0.260] | 0.217 | 0.251 [0.225, 0.267] | 0.296 |

**Table S20. Correlations between twelve cation descriptors and in-range $IC_{50}$ estimates.** Rows are grouped by cation set: all cations or silver omitted. Each row compares one descriptor (Table S11) with in-range $\log_{10}(IC_{50})$ ($IC_{50}$ in M) on the added-cation basis. $n$ is the number of cations with a measured $IC_{50}$ and the descriptor. Pearson $r$ and Spearman $\rho$ are the linear and rank coefficients; each is the mean across joint whole-microplate and descriptor draws (1,000 draws, retaining draws with complete endpoints), and brackets give the 2.5th and 97.5th percentiles. Each Holm $P$ is a two-sided permutation test (9,999 permutations of the ion labels, applied jointly across draws), Holm-adjusted across the 12 descriptors within each cation set, separately for Pearson and Spearman coefficients. Table S14 also uses the information in tested lower bounds.

| Cations | Descriptor | $n$ | Pearson $r$ [95% interval] | Holm $P$ | Spearman $\rho$ [95% interval] | Holm $P$ |
| --- | --- | --- | --- | --- | --- | --- |
| All | Covalent index ($\chi^2 r$) | 19 | -0.664 [-0.704, -0.626] | 0.162 | -0.352 [-0.396, -0.305] | 0.377 |
| All | $z^2/r$ | 19 | -0.0175 [-0.0329, -0.00512] | 1.00 | -0.419 [-0.437, -0.402] | 0.377 |
| All | Ionic potential ($z/r$) | 19 | 0.128 [0.110, 0.145] | 1.00 | -0.406 [-0.433, -0.372] | 0.377 |
| All | Pearson hardness ($\eta_P$) | 19 | 0.252 [0.243, 0.260] | 1.00 | 0.251 [0.225, 0.267] | 0.377 |
| All | Softness ($\sigma_p$, published) | 16 | 0.375 [0.368, 0.382] | 0.935 | 0.428 [0.394, 0.459] | 0.377 |
| All | First hydrolysis $pK_1$ | 19 | 0.101 [0.0911, 0.112] | 1.00 | 0.559 [0.537, 0.579] | 0.138 |
| All | Sulfide $pK_{sp}$ | 19 | -0.393 [-0.401, -0.385] | 0.820 | -0.620 [-0.644, -0.595] | 0.0517 |
| All | $E^\circ$ (ion/metal) | 19 | -0.448 [-0.457, -0.440] | 0.340 | -0.443 [-0.463, -0.412] | 0.327 |
| All | $\Delta$IP | 19 | -0.0489 [-0.0556, -0.0423] | 1.00 | -0.494 [-0.510, -0.475] | 0.235 |
| All | AN/$\Delta$IP | 19 | -0.504 [-0.514, -0.495] | 0.120 | -0.553 [-0.593, -0.518] | 0.140 |
| All | $\log_{10}$(AN/$\Delta$IP) | 19 | -0.433 [-0.441, -0.425] | 0.552 | -0.553 [-0.593, -0.518] | 0.140 |
| All | $\log_{10}$(AR/AW) | 19 | 0.372 [0.365, 0.380] | 0.774 | 0.667 [0.634, 0.699] | 0.0264 |
| $Ag^+$ omitted | Covalent index ($\chi^2 r$) | 18 | -0.147 [-0.199, -0.0979] | 1.00 | -0.239 [-0.292, -0.181] | 0.779 |
| $Ag^+$ omitted | $z^2/r$ | 18 | -0.779 [-0.797, -0.761] | 0.00550 | -0.669 [-0.690, -0.649] | 0.0360 |
| $Ag^+$ omitted | Ionic potential ($z/r$) | 18 | -0.676 [-0.698, -0.653] | 0.0290 | -0.655 [-0.688, -0.616] | 0.0369 |
| $Ag^+$ omitted | Pearson hardness ($\eta_P$) | 18 | 0.182 [0.160, 0.202] | 1.00 | 0.119 [0.0877, 0.137] | 0.779 |
| $Ag^+$ omitted | Softness ($\sigma_p$, published) | 15 | 0.212 [0.194, 0.231] | 1.00 | 0.305 [0.264, 0.343] | 0.779 |
| $Ag^+$ omitted | First hydrolysis $pK_1$ | 18 | 0.794 [0.778, 0.810] | 0.00360 | 0.762 [0.738, 0.785] | 0.00720 |
| $Ag^+$ omitted | Sulfide $pK_{sp}$ | 18 | -0.578 [-0.598, -0.558] | 0.0963 | -0.584 [-0.612, -0.554] | 0.0672 |
| $Ag^+$ omitted | $E^\circ$ (ion/metal) | 18 | -0.216 [-0.239, -0.193] | 1.00 | -0.344 [-0.368, -0.309] | 0.624 |
| $Ag^+$ omitted | $\Delta$IP | 18 | -0.560 [-0.577, -0.543] | 0.114 | -0.655 [-0.671, -0.633] | 0.0369 |
| $Ag^+$ omitted | AN/$\Delta$IP | 18 | -0.431 [-0.456, -0.407] | 0.409 | -0.492 [-0.538, -0.451] | 0.236 |
| $Ag^+$ omitted | $\log_{10}$(AN/$\Delta$IP) | 18 | -0.435 [-0.456, -0.416] | 0.409 | -0.492 [-0.538, -0.451] | 0.236 |
| $Ag^+$ omitted | $\log_{10}$(AR/AW) | 18 | 0.570 [0.553, 0.589] | 0.114 | 0.663 [0.626, 0.700] | 0.0330 |

**Table S21. Alternative descriptor models for 31 monatomic cations.** The endpoint $x$ denotes a percent reduction in apparent $Fe^{2+}$ biooxidation, and the response is $\log_{10}(IC_x)$ ($IC_x$ in M) for the added cation. Predictor identifies the descriptor. Form identifies the fitted curve or transformation: Constant is an intercept-only model, Log uses a natural logarithm, Spline is a restricted cubic spline, and Reciprocal uses inverse hardness. The first pair of AICc and Score columns uses all 31 eligible cations, and the second pair uses the 30 remaining after omitting silver. Within each endpoint and ion set, lower small-sample corrected Akaike information criterion (AICc) indicates better fit. Score is the sum of the held-out log density or log survival probability for each ion, as applicable, with parameters refitted to the remaining cations. Higher scores indicate better held-out prediction. At $IC_{50}$ the held-out silver predictions from the linear and quadratic covalent-index models were 0.0151 M and 0.944 M, respectively; the measured estimate was $1.29 \times 10^{-7}$ M.

| | | | **All eligible ions** | | **$Ag^+$ omitted** | |
|---|---|---|---|---|---|---|
| **$x$** (%) | **Predictor** | **Form** | **AICc** | **Score** | **AICc** | **Score** |
| 20 | Intercept | Constant | 90.7 | -72.5 | 56.7 | -28.4 |
| 20 | Covalent index | Linear | 73.0 | -57.6 | 55.3 | -27.6 |
| 20 | Covalent index | Log | 80.3 | -64.8 | 54.7 | -27.2 |
| 20 | Covalent index | Quadratic | 64.1 | -89.8 | 57.0 | -27.8 |
| 20 | Covalent index | Spline | 70.5 | -74.8 | 56.9 | -27.8 |
| 20 | Pearson hardness | Linear | 91.7 | -73.4 | 57.9 | -29.6 |
| 20 | Pearson hardness | Log | 91.5 | -72.4 | 58.6 | -30.2 |
| 20 | Pearson hardness | Quadratic | 94.3 | -83.8 | 57.2 | -29.1 |
| 20 | Pearson hardness | Spline | 94.0 | -83.8 | 58.3 | -29.7 |
| 20 | Pearson hardness | Reciprocal | 90.9 | -72.3 | 59.0 | -30.1 |
| 20 | Polarizability hardness | Linear | 91.3 | -79.7 | 55.9 | -28.9 |
| 20 | Polarizability hardness | Log | 87.7 | -72.4 | 56.2 | -27.5 |
| 20 | Polarizability hardness | Quadratic | 91.3 | -76.5 | 58.2 | -89.1 |
| 20 | Polarizability hardness | Spline | 88.1 | -79.5 | 58.5 | -33.0 |
| 20 | Polarizability hardness | Reciprocal | 78.8 | -63.9 | 57.4 | -28.2 |
| 20 | $z^2/r$ | Linear | 93.1 | -112 | 50.3 | -26.5 |
| 50 | Intercept | Constant | 85.8 | -75.0 | 50.6 | -25.7 |
| 50 | Covalent index | Linear | 68.3 | -59.4 | 49.6 | -25.3 |
| 50 | Covalent index | Log | 76.0 | -67.2 | 49.3 | -25.0 |
| 50 | Covalent index | Quadratic | 57.9 | -82.5 | 51.9 | -25.7 |
| 50 | Covalent index | Spline | 64.2 | -70.6 | 51.9 | -25.9 |
| 50 | Pearson hardness | Linear | 86.6 | -77.3 | 51.1 | -27.8 |
| 50 | Pearson hardness | Log | 86.2 | -75.2 | 52.0 | -28.4 |
| 50 | Pearson hardness | Quadratic | 89.2 | -91.0 | 50.5 | -26.8 |
| 50 | Pearson hardness | Spline | 88.4 | -89.0 | 51.9 | -27.8 |
| 50 | Pearson hardness | Reciprocal | 85.4 | -74.2 | 52.6 | -28.3 |
| 50 | Polarizability hardness | Linear | 86.8 | -83.3 | 50.1 | -27.1 |
| 50 | Polarizability hardness | Log | 83.6 | -76.1 | 50.4 | -25.2 |
| 50 | Polarizability hardness | Quadratic | 87.0 | -79.6 | 52.3 | -104 |
| 50 | Polarizability hardness | Spline | 83.8 | -85.3 | 52.5 | -32.0 |
| 50 | Polarizability hardness | Reciprocal | 74.9 | -67.1 | 51.6 | -25.7 |
| 50 | $z^2/r$ | Linear | 87.9 | -108 | 46.7 | -28.3 |
| 80 | Intercept | Constant | 82.3 | -82.0 | 44.5 | -23.1 |
| 80 | Covalent index | Linear | 67.8 | -70.0 | 45.4 | -23.7 |
| 80 | Covalent index | Log | 74.9 | -76.0 | 45.1 | -23.4 |
| 80 | Covalent index | Quadratic | 54.9 | -99.3 | 47.5 | -24.1 |
| 80 | Covalent index | Spline | 62.7 | -87.2 | 47.4 | -24.1 |
| 80 | Pearson hardness | Linear | 83.6 | -83.8 | 45.8 | -25.7 |
| 80 | Pearson hardness | Log | 83.4 | -82.3 | 46.5 | -26.3 |
| 80 | Pearson hardness | Quadratic | 86.3 | -98.8 | 45.0 | -24.6 |
| 80 | Pearson hardness | Spline | 85.6 | -97.1 | 46.4 | -25.5 |
| 80 | Pearson hardness | Reciprocal | 82.7 | -82.1 | 46.9 | -26.1 |

*Continued on next page*

*Table S21 continued*

| | | | **All eligible ions** | | **$Ag^+$ omitted** | |
|---:|:---|:---|---:|---:|---:|---:|
| **$x$** (%) | **Predictor** | **Form** | **AICc** | **Score** | **AICc** | **Score** |
| 80 | Polarizability hardness | Linear | 83.7 | -89.2 | 44.9 | -24.4 |
| 80 | Polarizability hardness | Log | 81.0 | -83.0 | 45.3 | -23.0 |
| 80 | Polarizability hardness | Quadratic | 84.2 | -86.2 | 47.3 | -118 |
| 80 | Polarizability hardness | Spline | 81.2 | -93.9 | 47.1 | -29.7 |
| 80 | Polarizability hardness | Reciprocal | 72.8 | -75.8 | 46.2 | -23.4 |
| 80 | $z^2/r$ | Linear | 84.4 | -126 | 39.5 | -24.1 |

**Table S22. Alternative descriptor models for cations with reported empirical softness.** The endpoint $x$ denotes a percent reduction in apparent $Fe^{2+}$ biooxidation, and the response is $\log_{10}(IC_x)$ ($IC_x$ in M) for the added cation. Predictor identifies the descriptor. Form identifies the fitted curve or transformation: Constant is an intercept-only model, Log uses a natural logarithm, Spline is a restricted cubic spline, and Reciprocal uses inverse hardness. The first pair of AICc and Score columns uses all 14 eligible cations, and the second pair uses the 13 remaining after omitting silver. Within each endpoint and ion set, lower small-sample corrected Akaike information criterion (AICc) indicates better fit. Score is the sum of the held-out log density or log survival probability for each ion, as applicable, with parameters refitted to the remaining cations. Higher scores indicate better held-out prediction.

| | | | **All eligible ions** | | **$Ag^+$ omitted** | |
|---|---|---|---|---|---|---|
| **$x$** (%) | **Predictor** | **Form** | **AICc** | **Score** | **AICc** | **Score** |
| 20 | Intercept | Constant | 56.7 | -74.7 | 27.7 | -14.3 |
| 20 | Empirical softness | Linear | 54.0 | -103 | 22.9 | -12.4 |
| 20 | Covalent index | Linear | 43.3 | -69.7 | 23.8 | -14.7 |
| 50 | Intercept | Constant | 56.3 | -96.5 | 23.7 | -12.2 |
| 50 | Empirical softness | Linear | 54.2 | -135 | 19.7 | -10.6 |
| 50 | Covalent index | Linear | 44.2 | -94.8 | 21.2 | -11.7 |
| 80 | Intercept | Constant | 56.0 | -129 | 19.5 | -9.79 |
| 80 | Empirical softness | Linear | 54.5 | -174 | 16.9 | -8.53 |
| 80 | Covalent index | Linear | 45.2 | -128 | 18.8 | -9.09 |

**Table S23. Alternative descriptor models for cations with experimentally determined hydrolysis constants.** All models use the same 23 cations with measured first hydrolysis $pK_1$. The endpoint $x$ denotes a percent reduction in apparent $Fe^{2+}$ biooxidation, and the response is $\log_{10}(IC_x)$ ($IC_x$ in M) for the added cation. Predictor identifies the descriptor. Form identifies the fitted curve or transformation: Constant is an intercept-only model, Log uses a natural logarithm, Spline is a restricted cubic spline, and Reciprocal uses inverse hardness. Within each endpoint and ion set, lower small-sample corrected Akaike information criterion (AICc) indicates better fit. Score is the sum of the held-out log density or log survival probability for each ion, as applicable, with parameters refitted to the remaining cations. Higher scores indicate better held-out prediction.

| $x$ (%) | Predictor | Form | AICc | Score |
| ---: | :--- | :--- | ---: | ---: |
| 20 | Intercept | Constant | 33.9 | -16.7 |
| 20 | Hydrolysis | Linear | 28.7 | -14.4 |
| 20 | Covalent index | Linear | 36.2 | -17.8 |
| 20 | $z^2/r$ | Linear | 32.6 | -19.9 |
| 50 | Intercept | Constant | 29.1 | -14.5 |
| 50 | Hydrolysis | Linear | 27.5 | -15.8 |
| 50 | Covalent index | Linear | 31.2 | -15.3 |
| 50 | $z^2/r$ | Linear | 30.6 | -22.3 |
| 80 | Intercept | Constant | 24.1 | -11.7 |
| 80 | Hydrolysis | Linear | 23.7 | -12.6 |
| 80 | Covalent index | Linear | 26.8 | -12.8 |
| 80 | $z^2/r$ | Linear | 25.6 | -16.3 |

**Table S24. Association between anion volume and inhibitory concentrations.** Counterion identifies the added-salt series, and $x$ is the reduction in maximum rate relative to the untreated control. For each endpoint, $n$ is the number of anions and Bounds counts tested lower limits. Slope gives the change in $\log_{10}(\mathrm{IC}_x)$ ($\mathrm{IC}_x$ in M) on an added-anion basis per standard deviation (SD) of crystal-derived anion volume. The interval is the 95% profile-likelihood confidence interval (CI) for the slope. LR $P$ is the likelihood-ratio test against zero slope. Perm. $P$ compares the absolute zero-slope likelihood score with all assignments of volume and its uncertainty to the endpoint records within each series (9! for potassium, 6! for sodium). Each record retains its endpoint uncertainty and censoring status. This sensitivity analysis assumes exchangeability of volume assignments. Holm adjustment across the six tests was applied separately to each method. The final column gives their identical adjusted values. Chloride and sulfate occur in both series, yielding 13 distinct anions.

| Counterion | $x$ (%) | $n$ | Bounds | Slope (per SD) | 95% CI (per SD) | LR $P$ | Perm. $P$ | Holm $P$ |
|---|---:|---:|---:|---:|---|---:|---:|---:|
| $K^+$ | 20 | 9 | 2 | 0.698 | -1.49 to 4.48 | 0.537 | 0.661 | 1.00 |
| $Na^+$ | 20 | 6 | 1 | -0.461 | -2.13 to 1.39 | 0.536 | 0.706 | 1.00 |
| $K^+$ | 50 | 9 | 2 | 0.568 | -1.20 to 3.65 | 0.538 | 0.688 | 1.00 |
| $Na^+$ | 50 | 6 | 1 | -0.525 | -2.17 to 1.29 | 0.478 | 0.644 | 1.00 |
| $K^+$ | 80 | 9 | 2 | 0.489 | -0.992 to 3.10 | 0.534 | 0.708 | 1.00 |
| $Na^+$ | 80 | 6 | 1 | -0.650 | -2.70 to 1.46 | 0.440 | 0.642 | 1.00 |

### Supplementary figures

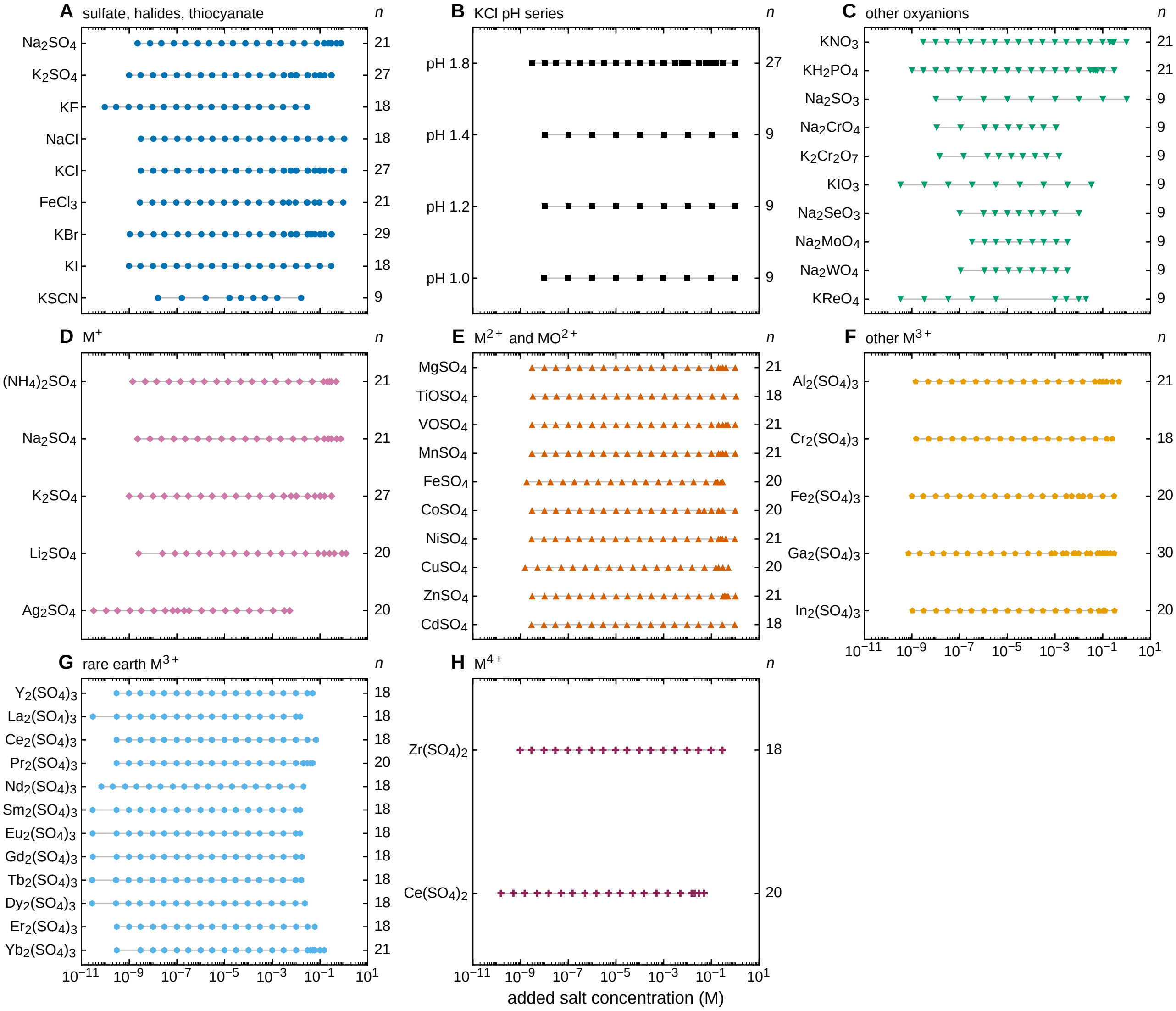



**Figure S1. Tested concentrations of inorganic salts in AFM1 and the potassium chloride pH series.** Each symbol marks a distinct, nonzero concentration of added salt, in the color and shape of its comparison group; the same color and shape identify each group in every figure. The line spans the lowest and highest tested concentrations, and $n$ gives the number of distinct concentrations in each row. The groups are (A) sulfate, halides and thiocyanate, including ferric chloride as an additional chloride comparison (blue circles), (B) potassium chloride at four initial pH values (black squares), (C) other oxyanions (green downward triangles), (D) $M^+$ (pink diamonds), (E) $M^{2+}$ including the nominal $MO^{2+}$ in titanyl sulfate and vanadyl sulfate (vermilion upward triangles), (F) other $M^{3+}$ (orange pentagons), (G) rare earth $M^{3+}$ (light blue hexagons) and (H) $M^{4+}$ (dark red plus signs). The initial pH was 1.8 except where indicated in (B). Concentrations are in M of added salt before conversion to added ion molarity. Sodium sulfate and potassium sulfate appear in both (A) and (D), and the pH 1.8 potassium chloride series appears in (A) and (B). The screen comprised 51 distinct salts at pH 1.8 and three additional potassium chloride pH conditions.

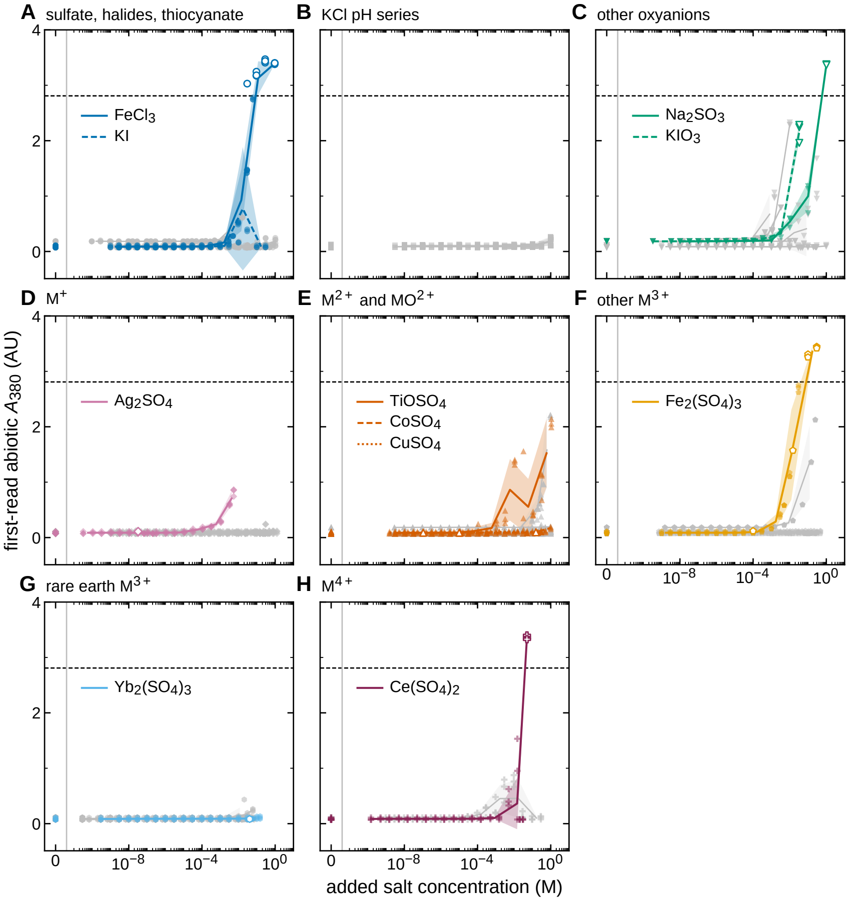


**Figure S2. First-reading abiotic absorbance at 380 nm versus added compound concentration.** Panels (A–H), symbol shapes and colors follow Figure S1. Each small symbol is the mean of the three abiotic wells in one physical microplate column at the first acquisition. Each line is one additive: the mean across all microplate columns of all dosing series, pooled in one-decade concentration bins centred on $10^k$ M, with shading spanning $\pm 1$ standard deviation. Colored and labeled series have at least one microplate column excluded by the photometric-range screen; gray series have none. Colored series take the color of their group, and line style (solid, dashed, dotted) distinguishes them within a panel. Open symbols mark excluded columns, and the dashed horizontal line marks the absorbance (2.81 AU) above which the reader's response departs from linear by more than 5% (Text S2; Table S4). Untreated controls are plotted at 0 to the left of the vertical line. The concentration axis is logarithmic and the absorbance axis is linear.

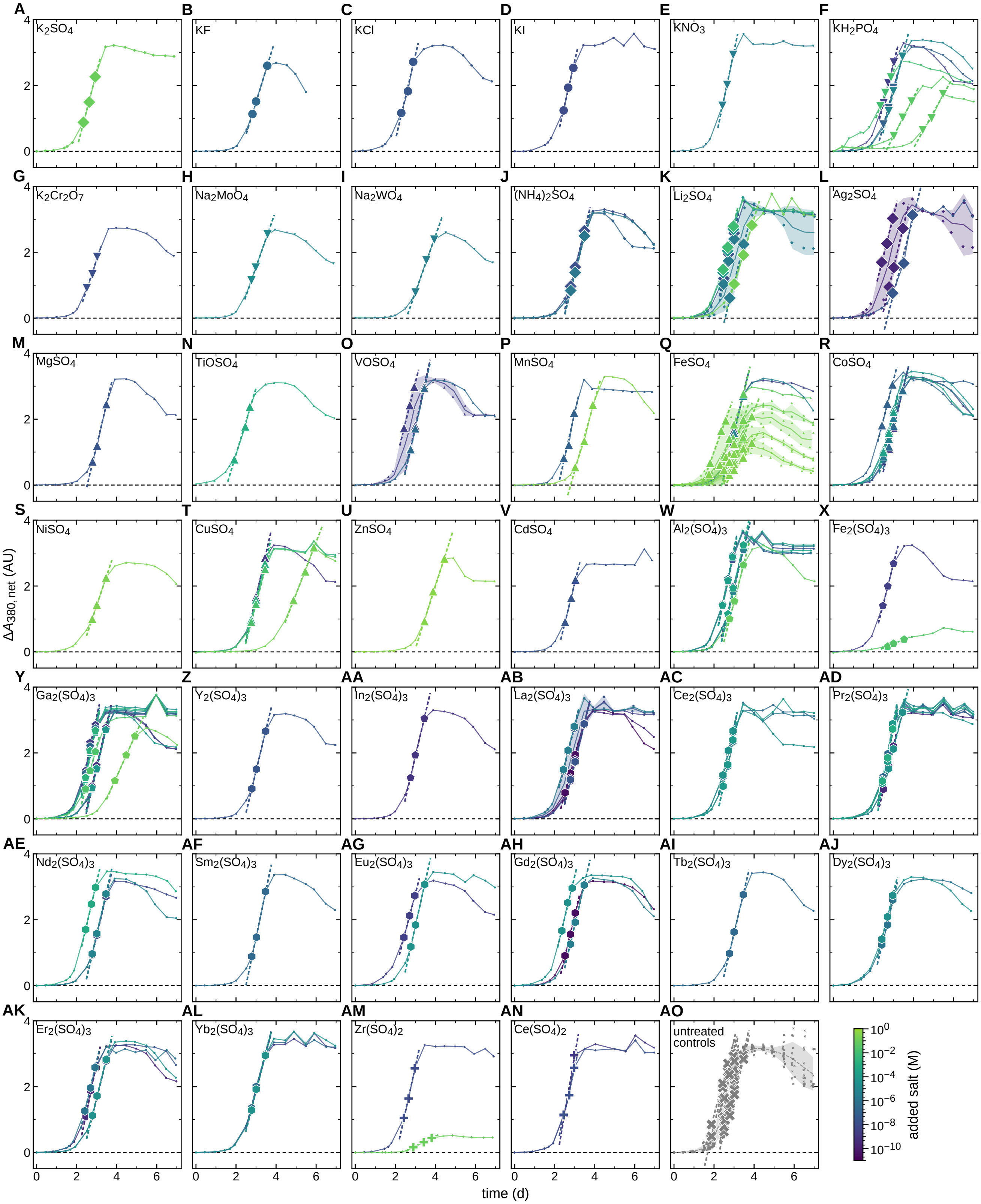

A $K_2SO_4$
B KF
C KCl
D KI
E $KNO_3$
F $KH_2PO_4$
G $K_2Cr_2O_7$
H $Na_2MoO_4$
I $Na_2WO_4$
J $(NH_4)_2SO_4$
K $Li_2SO_4$
L $Ag_2SO_4$
M $MgSO_4$
N $TiOSO_4$
O $VOSO_4$
P $MnSO_4$
Q $FeSO_4$
R $CoSO_4$
S $NiSO_4$
T $CuSO_4$
U $ZnSO_4$
V $CdSO_4$
W $Al_2(SO_4)_3$
X $Fe_2(SO_4)_3$
Y $Ga_2(SO_4)_3$
Z $Y_2(SO_4)_3$
AA $In_2(SO_4)_3$
AB $La_2(SO_4)_3$
AC $Ce_2(SO_4)_3$
AD $Pr_2(SO_4)_3$
AE $Nd_2(SO_4)_3$
AF $Sm_2(SO_4)_3$
AG $Eu_2(SO_4)_3$
AH $Gd_2(SO_4)_3$
AI $Tb_2(SO_4)_3$
AJ $Dy_2(SO_4)_3$
AK $Er_2(SO_4)_3$
AL $Yb_2(SO_4)_3$
AM $Zr(SO_4)_2$
AN $Ce(SO_4)_2$
AO untreated controls
$\Delta A_{380, net}$ (AU)
0 2 4
time (d)
0 2 4 6
added salt (M)
$10^0$
$10^{-2}$
$10^{-4}$
$10^{-6}$
$10^{-8}$
$10^{-10}$

**Figure S3. Post-peak decline in abiotic-corrected absorbance at 380 nm during apparent $Fe^{2+}$ biooxidation.** Of 2,774 microplate columns that reached $\Delta A_{380,\text{net}} \geq 0.5$ AU, 139 ended more than 10% below their own peak, all at initial pH 1.8. Panels (A–AN) show the 125 qualifying treated profiles from 40 additives and 114 additive–concentration combinations. Panel (AO) pools the 14 qualifying untreated controls, each counted once among the 313 controls that reached 0.5 AU. Each small point is one microplate replicate at its measured elapsed time. The mean of three matched abiotic wells was subtracted from each inoculated well, and the three corrected inoculated wells were averaged. Marker shape denotes the Figure S1 comparison group; potassium sulfate uses the $M^+$ diamond. Color denotes added salt concentration. Gray crosses denote untreated controls. Thin lines join the means across qualifying microplates at each acquisition round, plotted at their mean elapsed time, and shading spans $\pm 1$ between-microplate sample SD. Eight treated combinations and the untreated controls had multiple qualifying microplates; each remaining line connects measurements on one microplate. Large filled symbols mark the three consecutive measurements used for each microplate's $r_{\text{max}}$. Dashed segments extend the corresponding least-squares fits. The dashed gray curve in (AO) is the untreated mean, and the dashed black line marks zero.

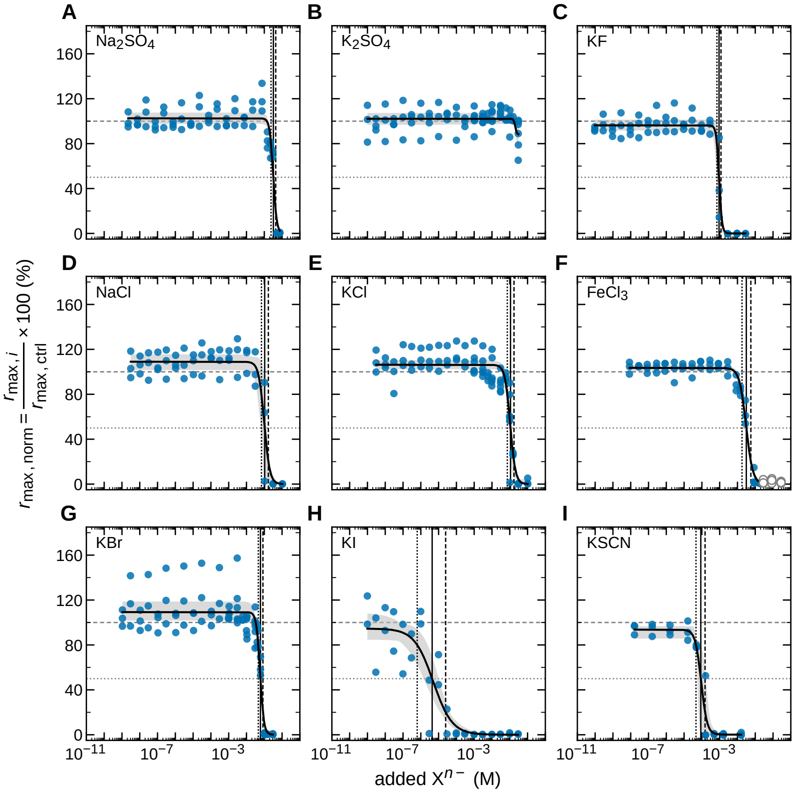


**Figure S4. Normalized maximum rates and fitted concentration–response curves: sulfate, halides and thiocyanate.** Panels follow group (A) of Figure S1, one panel per salt, with the same marker shape and color. Each filled symbol is the normalized maximum rate, $r_{\text{max,norm}} = (r_{\text{max},i}/r_{\text{max,ctrl}}) \times 100$ (Equation S5), of one microplate column (mean of three inoculated wells) relative to the untreated control on the same microplate. Open gray symbols are columns excluded by the photometric-range screen (Text S2) and were not used in the fits. Black lines are the four-parameter log-logistic fits (Equation S6) and gray shading spans pointwise 95% percentile intervals from 1,000 whole-microplate bootstrap refits, drawn over the tested concentration range. Concentrations are those of the added anion after salt-to-ion stoichiometric conversion, so that ferric chloride is plotted as three chloride ions per formula unit. The dashed and dotted gray horizontal lines mark 100% and 50% of the control rate. Black vertical lines mark the in-range absolute $IC_{20}$ (dotted), $IC_{50}$ (solid) and $IC_{80}$ (dashed) on the same concentration basis; none is drawn for endpoints that were not reached within the tested range. Untreated controls (0 M) are not shown. Points outside $-5$ to 185% are drawn at the panel edge.

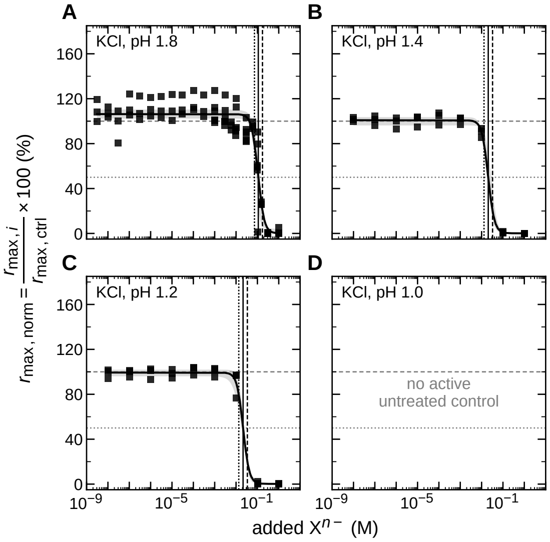


**Figure S5. Normalized maximum rates and fitted concentration–response curves: the potassium chloride pH series.** Panels follow group (B) of Figure S1, one panel per salt, with the same marker shape and color. Symbols, lines, shading, reference lines and $IC_x$ markers are as in Figure S4. Concentrations are those of added chloride at initial pH 1.8, 1.4, 1.2 and 1.0. Potassium chloride at pH 1.0 had no active untreated control (Text S1), so its panel is empty.

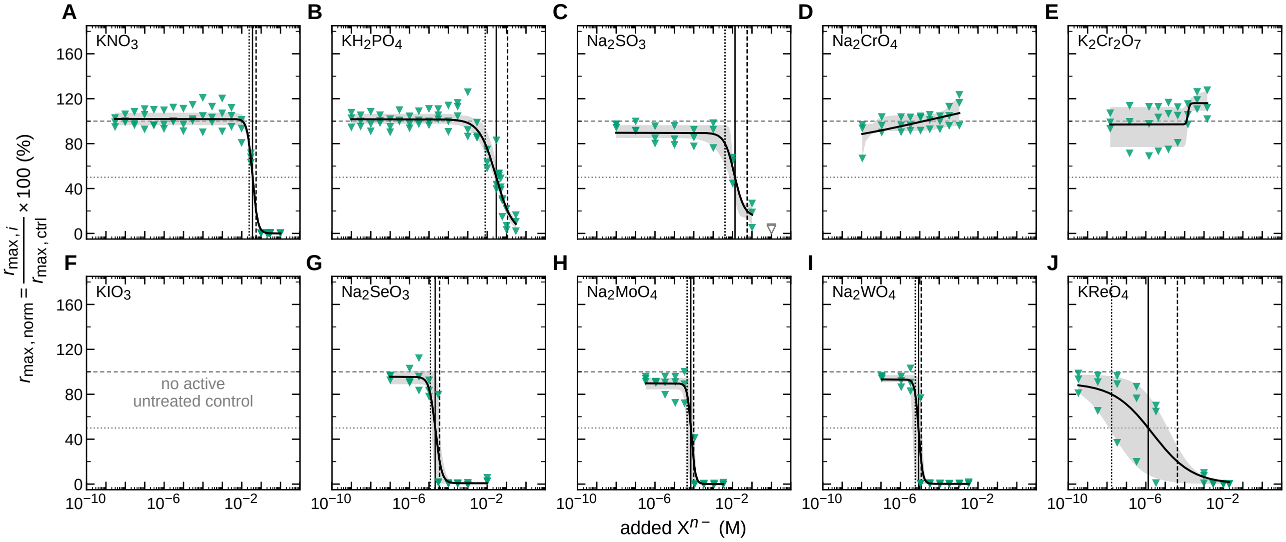


**Figure S6. Normalized maximum rates and fitted concentration–response curves: other oxyanions.** Panels follow group (C) of Figure S1, one panel per salt, with the same marker shape and color. Symbols, lines, shading, reference lines and $IC_x$ markers are as in Figure S4. Concentrations are those of the added oxyanion. Potassium iodate had no active untreated control (Text S1), so its panel is empty.

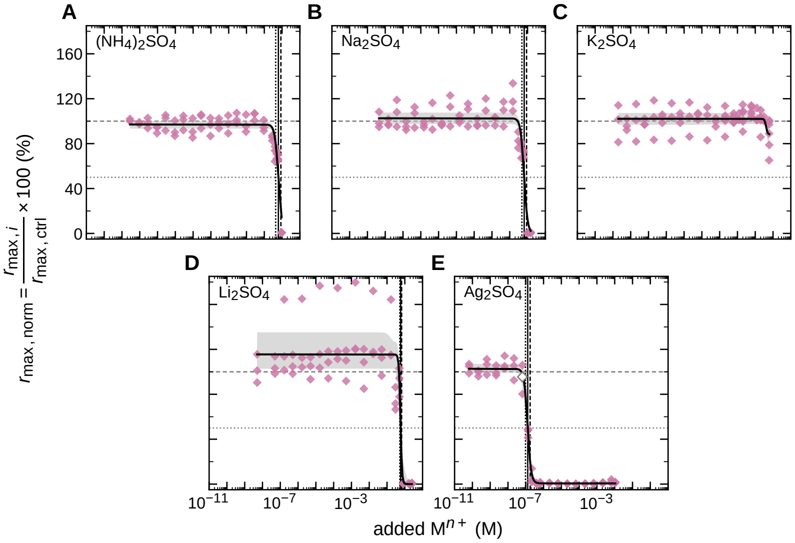


**Figure S7. Normalized maximum rates and fitted concentration–response curves: $M^+$.** Panels follow group (D) of Figure S1, one panel per salt, with the same marker shape and color. Symbols, lines, shading, reference lines and $IC_x$ markers are as in Figure S4. Concentrations are those of the added $M^+$, two per formula unit for ammonium sulfate, lithium sulfate, sodium sulfate, potassium sulfate and silver sulfate.

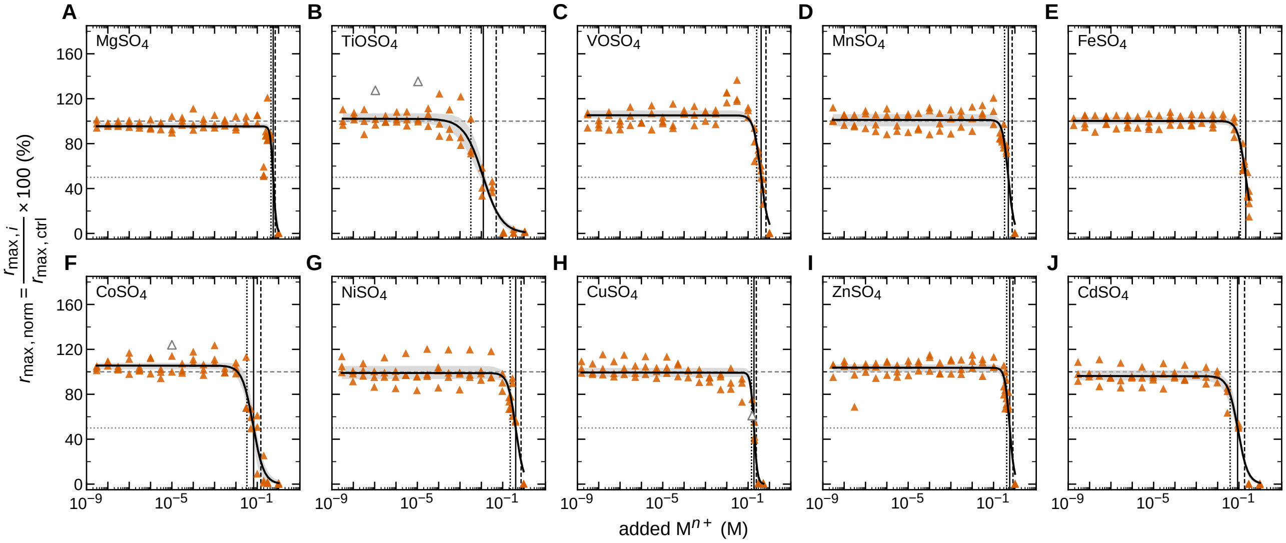


**Figure S8. Normalized maximum rates and fitted concentration–response curves: $M^{2+}$ and $MO^{2+}$.** Panels follow group (E) of Figure S1, one panel per salt, with the same marker shape and color. Symbols, lines, shading, reference lines and $IC_x$ markers are as in Figure S4. Concentrations are those of the added $M^{2+}$ or $MO^{2+}$ (titanyl, vanadyl).

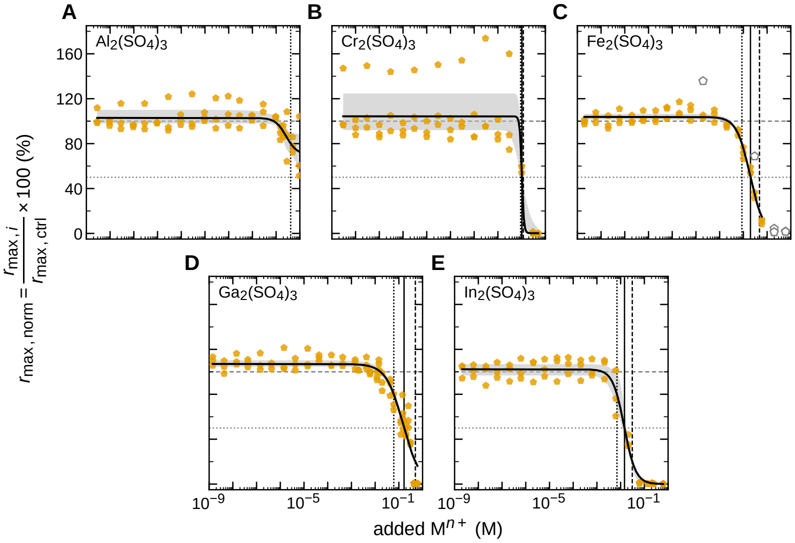


**Figure S9. Normalized maximum rates and fitted concentration–response curves: other $M^{3+}$.** Panels follow group (F) of Figure S1, one panel per salt, with the same marker shape and color. Symbols, lines, shading, reference lines and $IC_x$ markers are as in Figure S4. Concentrations are those of the added $M^{3+}$, two per formula unit.

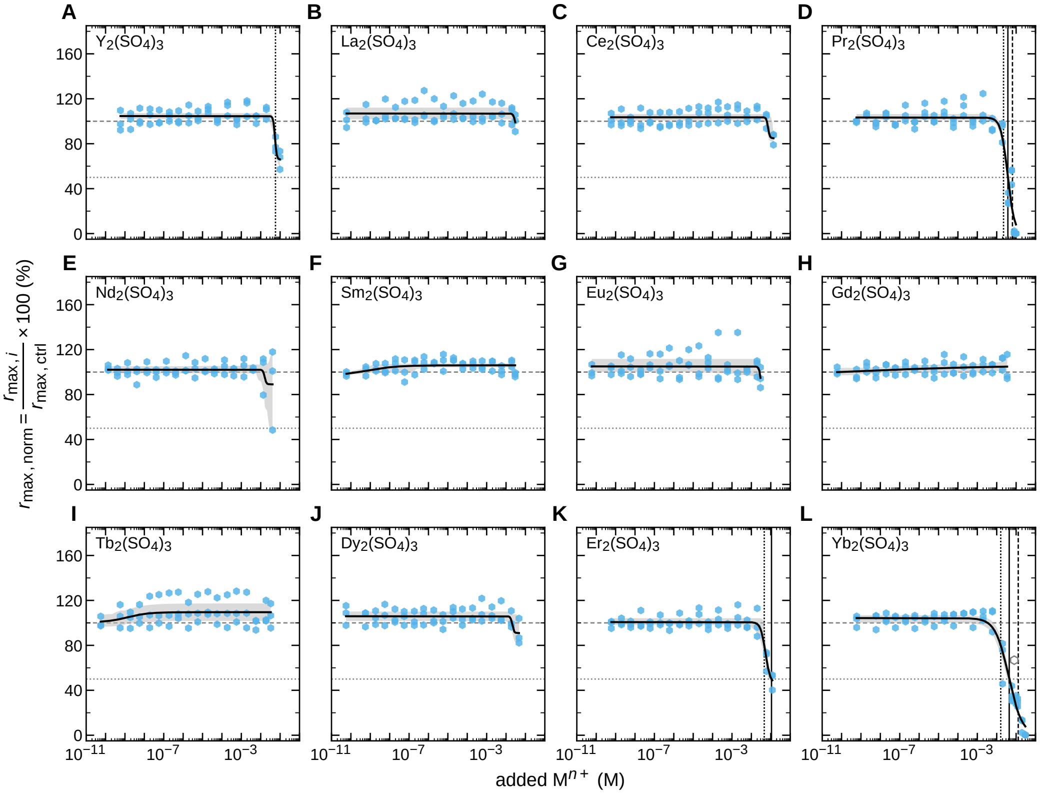


**Figure S10. Normalized maximum rates and fitted concentration–response curves: rare earth $M^{3+}$.** Panels follow group (G) of Figure S1, one panel per salt, with the same marker shape and color. Symbols, lines, shading, reference lines and $IC_x$ markers are as in Figure S4. Concentrations are those of the added rare earth cation, two per formula unit.

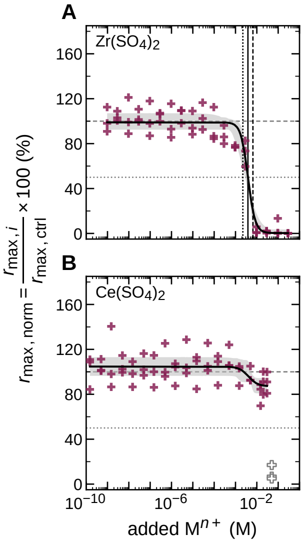


**Figure S11. Normalized maximum rates and fitted concentration–response curves: $M^{4+}$.** Panels follow group (H) of Figure S1, one panel per salt, with the same marker shape and color. Symbols, lines, shading, reference lines and $IC_x$ markers are as in Figure S4. Concentrations are those of the added $M^{4+}$.

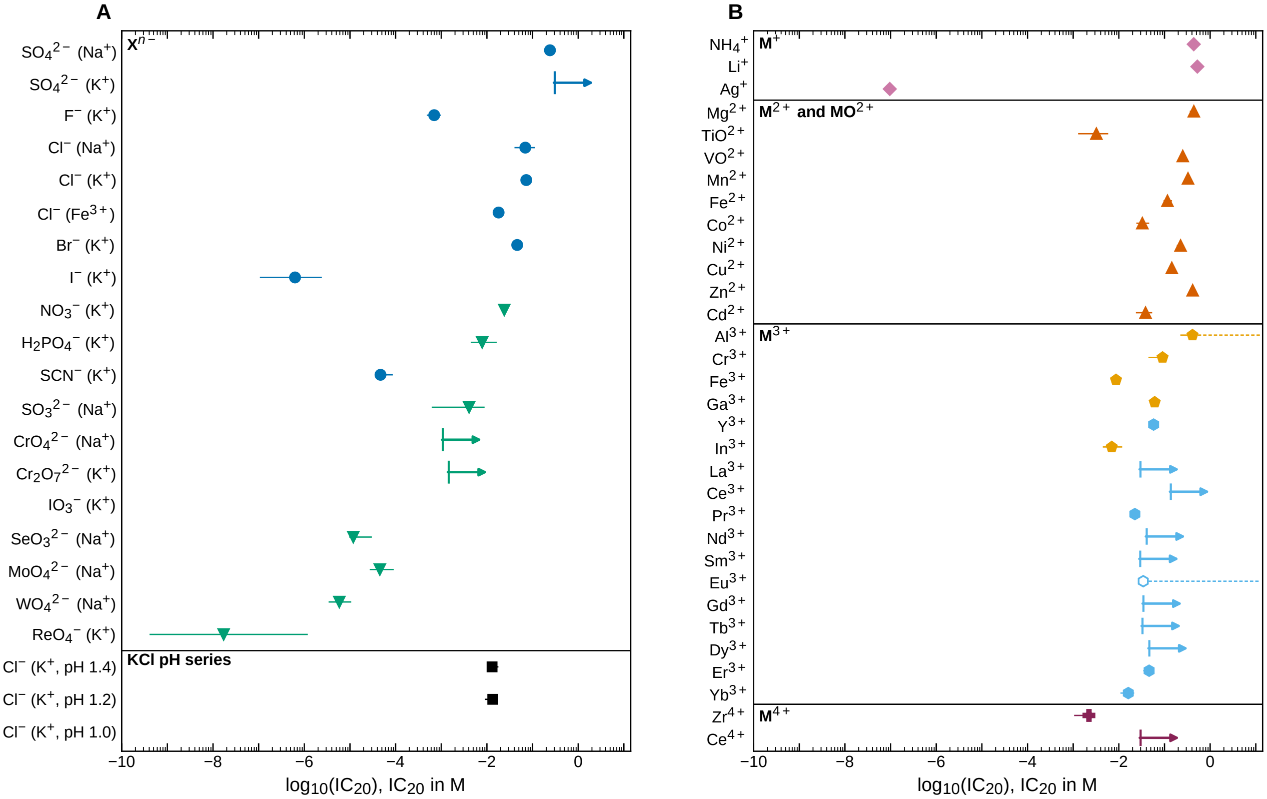


**Figure S12. Absolute $IC_{20}$ of the anions and cations.** (A) Anions, labeled with the counterion of the added salt (and the initial pH for the potassium chloride series). (B) Cations, added as sulfate salts. Each row is one salt and pH condition, and concentrations refer to the added anion or cation. Symbols show the concentration that reduced the maximum rate of apparent $Fe^{2+}$ biooxidation by 20% relative to the untreated control on the same microplate, and horizontal bars show 95% percentile intervals from 1,000 whole-microplate bootstrap resamples; dashed bars (aluminum and europium) mark upper limits not reached in more than 2.5% of resamples. Symbol color and shape give the comparison group, as in Figure S1, and section labels give the ion class ($X^{n-}$, $M^+$, $M^{2+}$ and $MO^{2+}$, $M^{3+}$, $M^{4+}$). The open symbol (europium) marks an estimate outside the tested concentration range. Arrows mark the 11 other conditions in which a 20% reduction was not reached and start at the highest tested concentration. Rows without a symbol had no active untreated control (Text S1).

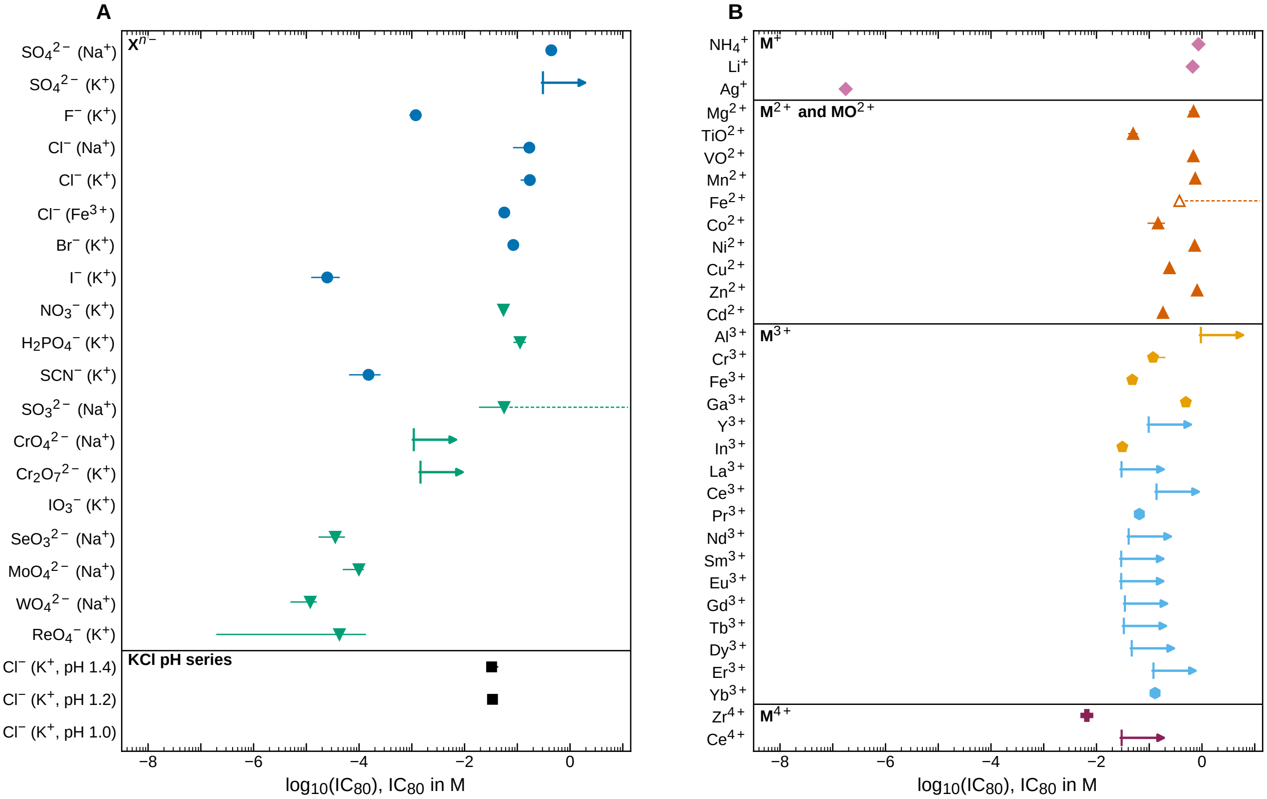


**Figure S13. Absolute $IC_{80}$ of the anions and cations.** Panels, labels, symbols and intervals are as in Figure S12, for an 80% reduction in the maximum rate of apparent $Fe^{2+}$ biooxidation. Dashed bars (sulfite and $Fe^{2+}$) mark upper limits not reached in more than 2.5% of resamples, and the open symbol ($Fe^{2+}$) marks an estimate outside the tested concentration range. Arrows mark the 15 other conditions in which an 80% reduction was not reached.

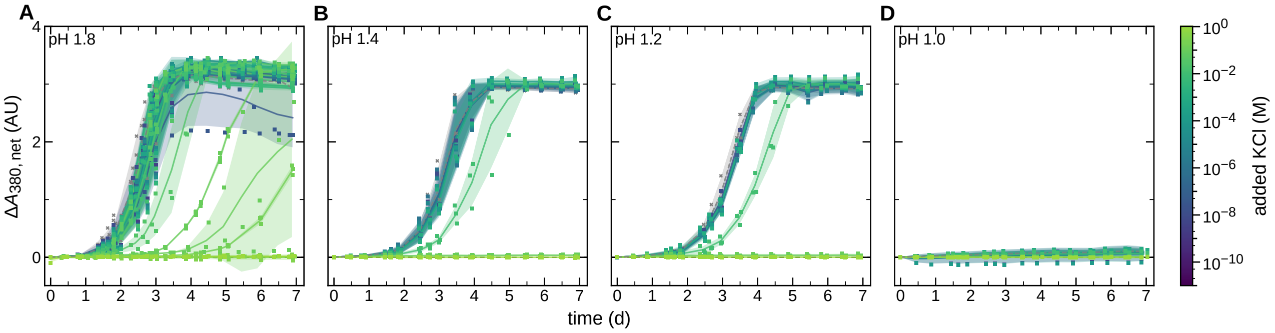


**Figure S14. Abiotic-corrected absorbance at 380 nm for potassium chloride at different initial pH values.** Panels (A–D) show nominal initial pH 1.8, 1.4, 1.2 and 1.0, respectively. Squares mark the potassium chloride pH series from Figure S1B. Color denotes added potassium chloride concentration on the scale of Figure S3. Each point is one microplate replicate, calculated by subtracting the mean of the matched abiotic wells from each inoculated well and averaging the three corrected values. Points are plotted at their measured elapsed times. For each concentration, lines join the means across microplates at successive acquisition rounds, plotted at their mean elapsed time. Shading spans $\pm 1$ between-microplate sample SD. Each nonzero concentration had three microplates. Gray crosses and dashed gray lines show the untreated controls, with nine microplates in (A) and three in (B–D). In (A), untreated microplates differed by up to 1.48 d within an acquisition round, and three contributed to the final round. The dashed black line marks zero.

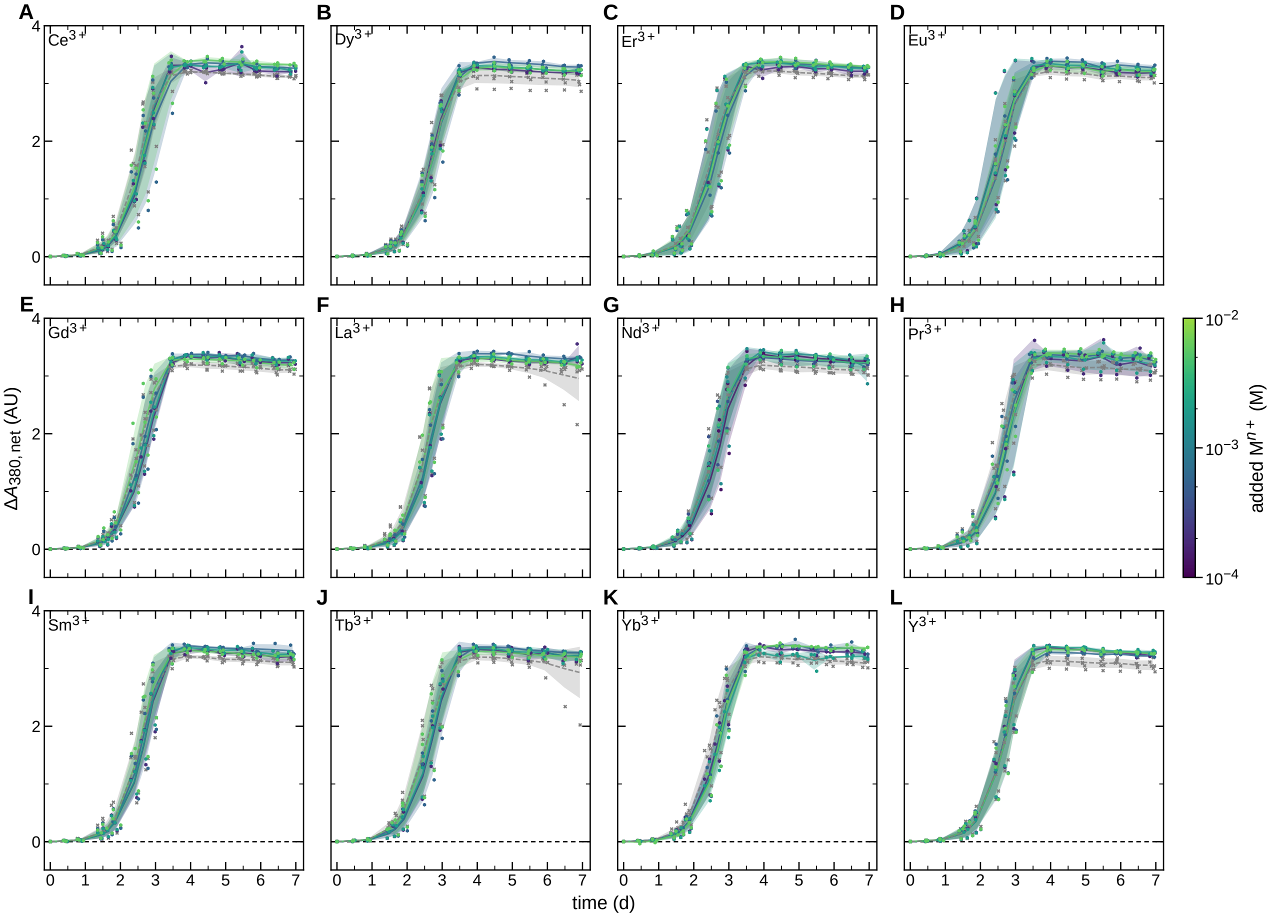


**Figure S15. Time courses of apparent $Fe^{2+}$ oxidation for the 12 rare earth $M^{3+}$.** Panels (A–L) show cerium(III), dysprosium, erbium, europium, gadolinium, lanthanum, neodymium, praseodymium, samarium, terbium, ytterbium and yttrium, respectively. Hexagons mark the rare earth $M^{3+}$ group in Figure S1G. Colored curves show the nearest tested doses below and above $1.00 \times 10^{-3}$ M on each microplate, grouped by added cation concentration (three microplates per dose). A gray cross denotes an untreated microplate, and the dashed gray curve joins the untreated means (six microplates per cation). Each point is one microplate replicate at its measured elapsed time. The mean of the matched abiotic wells was subtracted from each inoculated well before averaging the three corrected values. At each successive acquisition round, the lines connect the means across microplates at their mean elapsed time. Shading spans ±1 between-microplate sample SD. Where a read was missing, five control or two treated microplates contributed. The dashed black line marks zero.

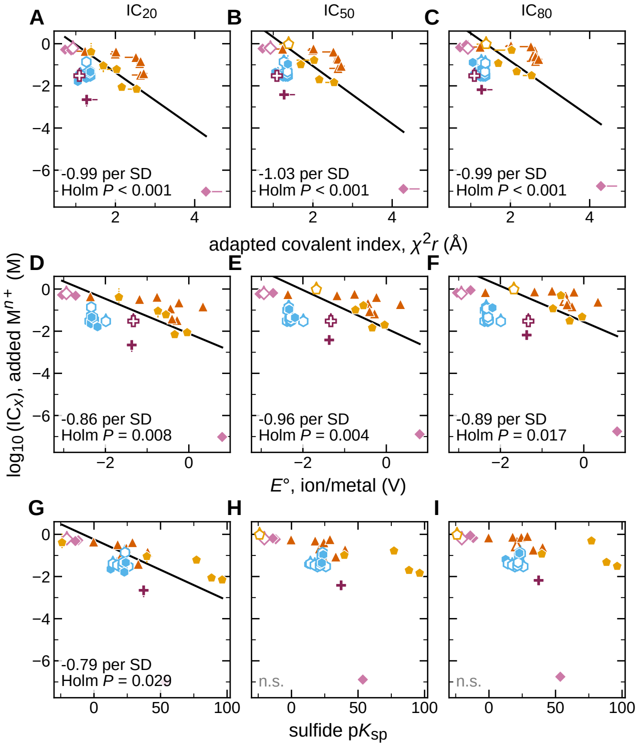


**Figure S16. Descriptor associations that are significant for all 31 monatomic cations.** Rows show the adapted covalent index, $E^\circ$ of the ion/metal couple and sulfide $pK_{sp}$. Each row is one descriptor and the three columns are $IC_{20}$, $IC_{50}$ and $IC_{80}$ on an added-cation basis. Marker colors and shapes follow Figure S1. Filled symbols are in-range estimates with 95% whole-microplate bootstrap intervals (dotted where the upper limit was not reached), and open symbols with upward arrows are tested lower bounds at the highest tested concentration. Horizontal bars span the retained range of each descriptor value (Text S5); symbols without a bar have a single value. Black lines are censored-regression fits (Text S5), drawn only where the association is significant after Holm adjustment across the twelve descriptors at that endpoint (Table S14); the label gives the slope per standard deviation of the descriptor and the Holm-adjusted $P$. n.s., not significant. Silver is the isolated pink diamond at the lowest $IC_x$.

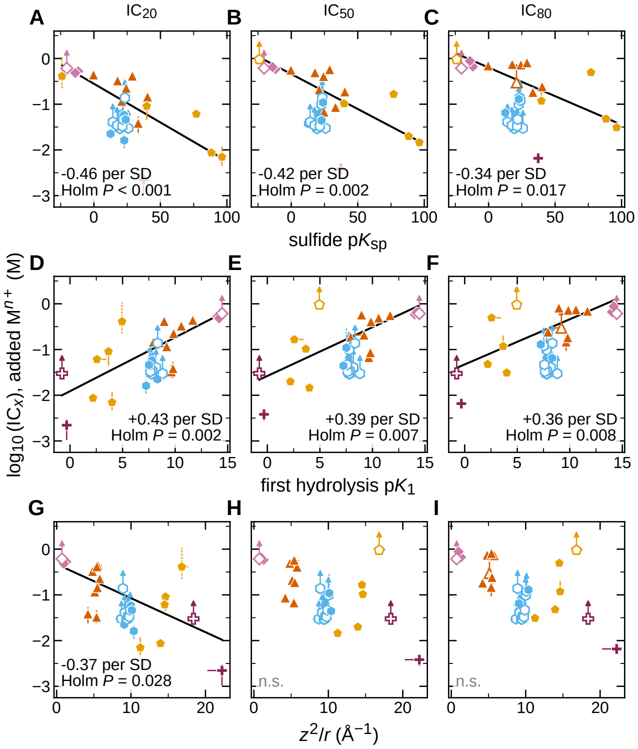


**Figure S17. Descriptor associations that are significant for cations without silver.** Rows show sulfide p$K_{\mathrm{sp}}$, the first hydrolysis constant p$K_1$ and $z^2/r$ for the 30 cations other than silver. Each row is one descriptor and the three columns are $\mathrm{IC}_{20}$, $\mathrm{IC}_{50}$ and $\mathrm{IC}_{80}$ on an added-cation basis. Marker colors and shapes follow Figure S1. Filled symbols are in-range estimates with 95% whole-microplate bootstrap intervals (dotted where the upper limit was not reached), and open symbols with upward arrows are tested lower bounds at the highest tested concentration. Horizontal bars span the retained range of each descriptor value (Text S5); symbols without a bar have a single value. Black lines are censored-regression fits (Text S5), drawn only where the association is significant after Holm adjustment across the twelve descriptors at that endpoint (Table S14); the label gives the slope per standard deviation of the descriptor and the Holm-adjusted $P$. n.s., not significant.

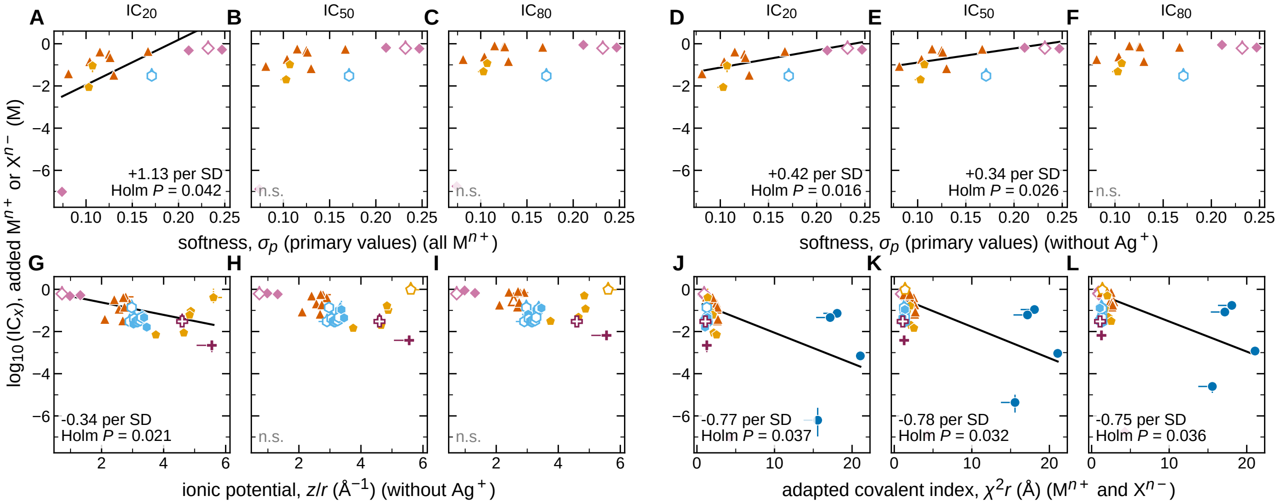


**Figure S18. Associations with Pearson–Mawby softness, ionic potential and the combined-ion covalent index.** Rows show (A–C, D–F) Pearson–Mawby softness for all cations and without silver, (G–I) ionic potential without silver and (J–L) the adapted covalent index for cations and anions combined, where blue circles are anions on an added-anion basis. Each row is one descriptor and the three columns are $IC_{20}$, $IC_{50}$ and $IC_{80}$. Marker colors and shapes follow Figure S1. Filled symbols are in-range estimates with 95% whole-microplate bootstrap intervals (dotted where the upper limit was not reached), and open symbols with upward arrows are tested lower bounds at the highest tested concentration. Horizontal bars span the retained range of each descriptor value (Text S5); symbols without a bar have a single value. Black lines are censored-regression fits (Text S5), drawn only where the association is significant after Holm adjustment across the descriptors of each family at that endpoint (Tables S12 and S13); the label gives the slope per standard deviation of the descriptor and the Holm-adjusted $P$. n.s., not significant.

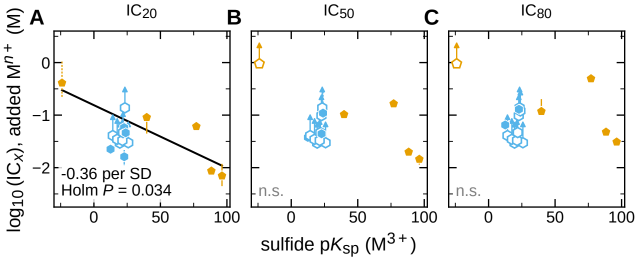


**Figure S19. Descriptor associations that are significant within formal-charge classes.** Panels (A–C) show sulfide $pK_{sp}$ for the $M^{3+}$, the only association significant within a formal-charge class of at least eight cations. The four $M^+$ are not shown: each $M^+$ fit is determined by the separation of silver from the other three, and sets of fewer than eight cations were not tested (Text S5). Each row is one descriptor and the three columns are $IC_{20}$, $IC_{50}$ and $IC_{80}$ on an added-cation basis. Marker colors and shapes follow Figure S1. Filled symbols are in-range estimates with 95% whole-microplate bootstrap intervals (dotted where the upper limit was not reached), and open symbols with upward arrows are tested lower bounds at the highest tested concentration. Horizontal bars span the retained range of each descriptor value (Text S5); symbols without a bar have a single value. Black lines are censored-regression fits (Text S5), drawn only where the association is significant after Holm adjustment across the twelve descriptors at that endpoint (Table S14); the label gives the slope per standard deviation of the descriptor and the Holm-adjusted $P$. n.s., not significant.
